# GPCR–GRK molecular glues for G protein-independent control of β-arrestin and receptor fate

**DOI:** 10.64898/2026.12.12.773549

**Authors:** Madelyn N. Moore, Valeria L. Robleto, Campbell L. Krusemark, Rachel K. Allen, Kelsey L. Person, Shubankar Dutta, Nishaben M. Patel, Sivaraj Sivaramakrishnan, Asuka Inoue, Namratha Atluri, Michael R. Jackson, Joshua D. Gross, Katelyn Tepper, Qiuyan Chen, Lawrence S. Barak, Michael J. Sheedlo, Ezequiel Marron Fernandez de Velasco, Steven H. Olson, Lauren M. Slosky

## Abstract

G protein–coupled receptors (GPCRs) activate both G proteins and β-arrestins to mediate distinct effects. Selective pathway activation expected to produce more effective therapeutics. Ligand-induced β-arrestin activation, however, is classically a consequence of G protein activation-dependent GPCR kinase 2/3 (GRK2/3) recruitment. Here, we overturn this model, showing that β-arrestin activation can occur independent of G proteins via direct control of GPCR–GRK coupling. For the prototypical class A GPCR neurotensin receptor 1 (NTSR1), we find that the intracellular ligand SBI-553 stimulates receptor β-arrestin recruitment, internalization, and degradation independent of G proteins. These actions result from SBI-553’s function as a molecular glue, stabilizing the NTSR1–GRK2 interaction. NTSR1-GRK2 structure-guided ligand design permitted the tuning of β-arrestin activity independent of G protein activity, producing new compounds with increased and abolished β-arrestin agonism. NTSR1-ligand-GRK2 complex stability quantitatively predicted ligand β-arrestin recruitment, internalization efficacy, and degradation extent. These results establish GPCR-GRK molecular glues as a strategy for designing drugs with tailored β-arrestin activation and trafficking profiles, including receptor-specific stabilizers and degraders.

## INTRODUCTION

G protein-coupled receptors (GPCRs) are the largest family of cell-surface signaling proteins and the targets of roughly a third of approved drugs^1^. Agonist-bound GPCRs activate two major families of transducers: heterotrimeric G proteins and β-arrestins. Beyond shaping receptor signaling, β-arrestins govern receptor internalization, recycling, and degradation. Because G protein and β-arrestin activation can drive distinct, sometimes opposing, physiological and behavioral effects, ligands that selectively bias activity toward a favorable transducer have become central to GPCR drug design^,2-4^. Despite this promise, the discovery of biased ligands remains difficult, and rational design of fully β-arrestin-biased small molecules, ligands devoid of G protein activity, has not been achieved.

This gap may reflect two obstacles: 1) A theoretical framework in which G protein-independent β-arrestin recruitment is not mechanistically possible for most GPCRs, and 2) a design strategy that targets a suboptimal structural template. The theoretical obstacle stems from the canon that β-arrestin recruitment is preceded by G protein activation-dependent association of GPCRs with GRKs. GRK2 and GRK3, the two ubiquitous, cytosolic GRKs responsible for much agonist-induced receptor phosphorylation, are thought to require binding of Gβγ released upon G protein activation^5^, making β-arrestin recruitment at GRK2/3-dependent receptors an obligate downstream consequence of G protein activation^6,7^. The practical obstacle follows from treating the receptor–β-arrestin complex as the most relevant structure from which to engineer β-arrestin-biased ligands. GRKs are, however, obligate gatekeepers of β-arrestin engagement^7^. β-arrestins bind with high affinity only after GRK-mediated receptor phosphorylation^8^, and loss of this phosphorylation reduces β-arrestin recruitment regardless of the conformation of the receptor core^8,9,10^.

Here, we resolve both obstacles, finding that small molecules targeting the intracellular GPCR-transducer interface can control GRK coupling to drive β-arrestin-mediated outcomes without G protein signaling. Studying SBI-553, an allosteric modulator of neurotensin receptor 1 (NTSR1) with β-arrestin bias and preclinical efficacy in substance use, pain, and hedonic feeding models^11-15^, we find that ligand-stimulated GRK2 recruitment, C-terminal phosphorylation, β-arrestin association, endocytosis, and receptor degradation all proceed intact without functional G proteins or Gβγ-mediated kinase tethering. Integrating cryo-EM coordinates^16^, molecular dynamics, and mutagenesis, we show that SBI-553 occupies the receptor’s cytoplasmic cleft^16^ and functions as a small-molecule glue stabilizing a distinct, shallow-docked GRK2 binding mode while excluding G proteins.

Across hundreds of SBI-553 derivatives, computational stability of the NTSR1–ligand–GRK2 ternary assembly^16^ but not the NTSR1 ligand–β-arrestin ternary assembly^17^ predicted β-arrestin potency. Using this receptor–kinase interface for prospective chemistry, we generated analogs that dial GRK2 and β-arrestin activity upward or downward without restoring G protein activation, predictably tuning endocytosis and receptor degradation. Because this intracellular transducer pocket is widespread yet structurally diverse across human GPCRs^18,19^, targeting GPCR–GRK interfaces provides a generalizable route to engineer signaling bias, receptor localization, and receptor abundance.

## RESULTS

### β-arrestin-biased ligand SBI-553 stimulates NTSR1 phosphorylation

Ligand-induced β-arrestin recruitment to a GPCR is typically initiated by phosphorylation of the receptor’s intracellular serine and threonine residues, most commonly within the C-terminal tail and intracellular loops (ICL)^20,21,22^. To determine the mechanism by which SBI-553 stimulates NTSR1 β-arrestin association, we first asked whether it stimulates NTSR1 phosphorylation as detected by mass spectrometry, and, if so, of which residues. HEK293T cells transiently expressing NTSR1 were treated with neurotensin (NT), SBI-553, or vehicle for 40 minutes. Following treatment, cells were lysed, NTSR1 was purified, and the relative abundance of NTSR1-derived phosphopeptides was determined by liquid chromatography tandem mass spectrometry (LC-MS/MS, **Fig 1A**). Relative to vehicle, the abundance of 11 distinct phosphopeptides was significantly elevated following either NT or SBI-553 stimulation (**Fig 1B**). All peptides were derived from a 13 amino acid region on NTSR1’s C-terminal tail, containing 7 differentially phosphorylated serine and threonine residues (**Fig 1C**). This finding indicates that NT and SBI-553 stimulate the phosphorylation of the same 7 residues on NTSR1’s C-terminal tail.

**Figure 1.**
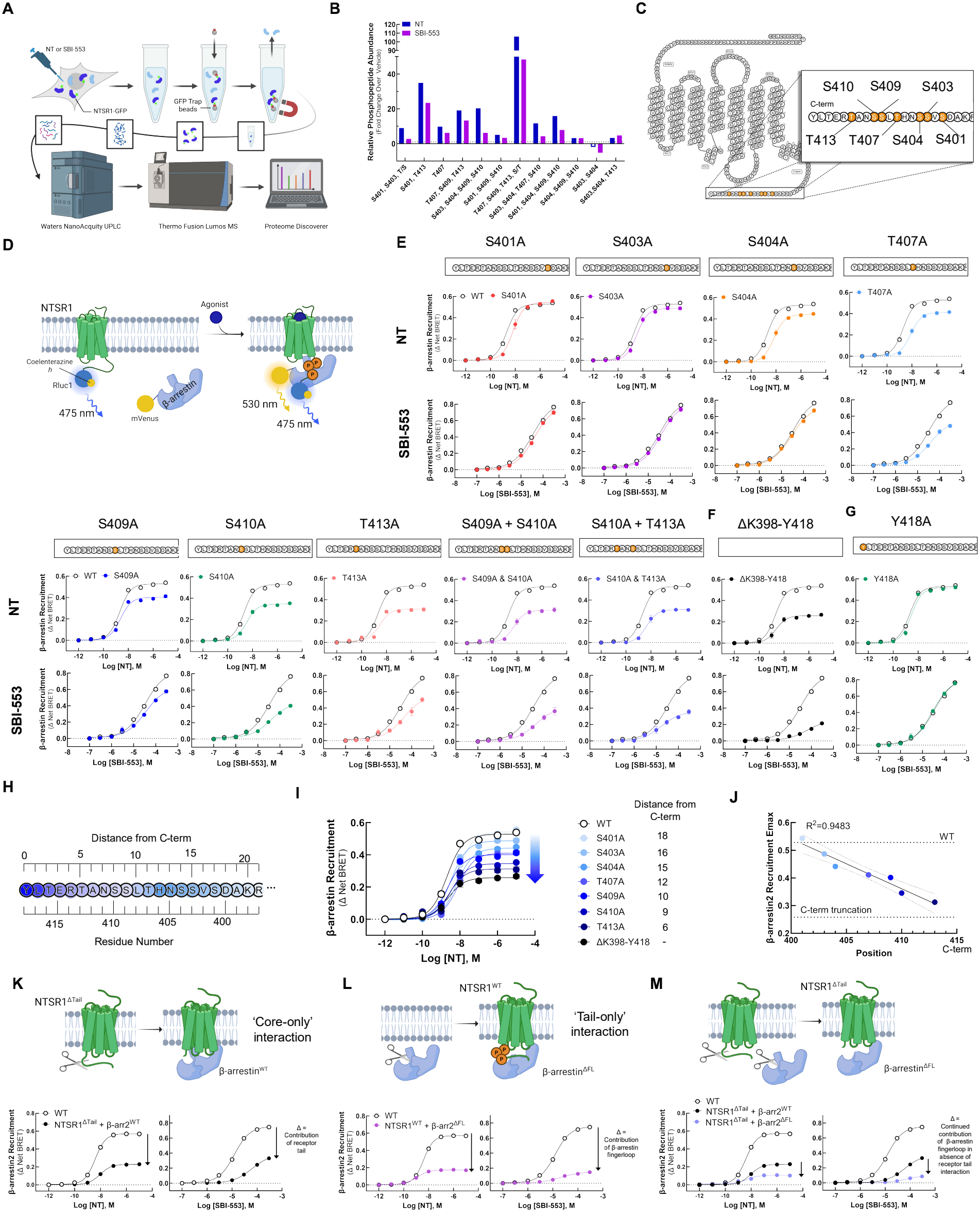
Ligand-induced β-arrestin recruitment is mediated by NTSR1 phosphorylation. **(A)** Schematic of ligand-induced NTSR1 phosphorylation assessed by LC-MS. **(B)** The abundance of 12 distinct NTSR1-derived phosphopeptides changed (11 elevated) following NT (100 nM) or SBI-553 (10 µM) stimulation relative to vehicle. All colored bars Welch’s t p<0.05, uncorrected. **(C)** Snake plot diagram of NTSR1 sequence. Individual residues are represented by circles and residues identified as phosphorylated following ligand treatment are colored in orange. **(D)** Illustration of BRET1-based assay monitoring β-arrestin2 recruitment to the NTSR1 in HEK293T cells. **(E)** β-arrestin2 recruitment by NTSR1 C-terminal tail mutants. **(F)** β-arrestin2 recruitment by an NTSR1 with a truncated C-terminal tail. **(G)** Point mutagenesis of the most distal residue on NTSR1’s C terminus, Y418, did not impair β-arrestin2 recruitment. **(H)** Illustration of NTSR1 C terminus residue numbering and distance from the most distal part of the C terminus in terms of residue number. **(I)** Summary of NT-stimulated β-arrestin2 recruitment to NTSR1 where phosphosites were mutated to non-phosphorylatable alanines. **(J)** Correlation plot of C-terminal tail mutagenesis position versus E_max_ of β-arrestin2 recruitment curves. Relationships between “β-arrestin2 recruitment E_max_” and “C-terminal residue position” were assessed using GraphPad Prism’s correlation and simple linear regression, with C-terminal position as the independent and E_max_ as the dependent variable. **(K)** β-arrestin recruitment to tail-truncated NTSR1 was assessed by BRET1 in HEK293T cells. **(L)** Fingerloop-truncated β-arrestin recruitment to wildtype NTSR1 was assessed by BRET1 in HEK293T cells. **(M)** Fingerloop-truncated β-arrestin recruitment to the tail-truncated NTSR1 was assessed by BRET1 in HEK293T cells. Data are mean ± SEM from N=3 independent experiments for each NTSR1 point mutation in (E-G) and N=3 independent experiments for NTSR1 tail and β-arrestin fingerloop mutations in (K-M). Comparisons of best-fit curve parameters were performed using the extra sum-of-squares F test. For curve parameters see **Supplementary Table 1**. For supporting data, see **Supplementary Figure 1**.

### NTSR1 phosphorylation mediates SBI-553-induced β-arrestin recruitment

To determine whether this phosphorylation is required for SBI-553-stimulated β-arrestin recruitment, we evaluated real-time NTSR1-β-arrestin complex formation in cells using bioluminescence resonance energy transfer (BRET, **Fig 1D**). NTSR1 point mutants were generated in which residues identified as phosphorylated were iteratively substituted with non-phosphorylatable alanine. Alanine substitution similarly impaired NT- and SBI-553-induced β-arrestin recruitment (**Fig 1E**). No single or selected double point mutants fully prevented β-arrestin recruitment. T413 substitution and distal double mutants did, however, produce an effect approaching that of C-terminal tail deletion (~60% reduction, **Fig 1F**). Recruitment impairment with alanine substitution was specific to residues phosphorylated following ligand treatment, as alanine substitution of NTSR1’s C-terminal tyrosine was without effect (**Fig 1G**).

For both NT and SBI-553, the effect of alanine substitution on β-arrestin recruitment dependeds on residue position relative to the transmembrane bundle (**Fig 1H**): substitutions at more distal C-terminal residues produced larger reductions in recruitment than substitutions at proximal residues (**Fig 1I**). There was a linear relationship between amino acid position and extent of β-arrestin reduction, consistent with hierarchical phosphorylation (highlighted for NT, **Fig 1J**). This pattern was not driven by differences in NTSR1 mutant expression (**Fig S1**).

While most β-arrestin recruitment was dependent on the NTSR1 C-terminal tail, a substantial minority persisted in its absence. Consistent with structural evidence^23,17^, we found that NTSR1 and β-arrestin associate via multiple binding modes. Both NT and SBI-553 promoted both 1) a phosphorylation-dependent, tail-dominant interaction (**Fig 1K**) and 2) a core- or ICL-dominant interaction mediated by the β-arrestin fingerloop (**Fig 1L**). Removing both the NTSR1 C-terminus and β-arrestin fingerloop was required to prevent SBI-553-stimulated NTSR1:β-arrestin association (**Fig 1M**). Together, these findings suggest that SBI-553 stimulates NTSR1 phosphorylation and that this phosphorylation mediates a majority of SBI-553’s β-arrestin recruitment.

### GRK2/3 are required for intact SBI-553-induced β-arrestin recruitment

We next asked what kinases are responsible for these β-arrestin-driving phosphorylation events. Ligand stimulated GPCR phosphorylation is often mediated by GRKs^20^. NT- and SBI-553-stimulated NTSR1 phosphorylation was absent in HEK293 cells genetically engineered to lack the complement of GRKs they express (i.e., 2, 3, 5, and 6)^24^ (**Fig 2A-C**), suggesting that one or more of these kinases are responsible. To evaluate the relative contribution of individual kinases, we overexpressed each and monitored ligand-induced β-arrestin recruitment (**Fig 2D**). The NTSR1 antagonist/inverse agonist SR142948A served as a negative control and was without effect. NT potency was unaffected by GRK supplementation, with GRK5/6 producing a modest reduction in curve height. All GRKs increased the potency with which SBI-553 stimulated β-arrestin recruitment, but GRK2 had the largest effect, resulting in a 10-fold leftward shift in EC_50_ (**Fig 2E**). GRK2 increased the speed and extent of SBI-553-stimulated β-arrestin recruitment (**Fig 2F**) but had no effect on NT-stimulated recruitment (**Fig S2**). Consistent with a role for GRK2 in mediating ligand-induced β-arrestin recruitment, NT- and SBI-553-induced recruitment was reduced by the GRK2/3 small molecule inhibitor Compound 101 (**Fig 2G**) and by the kinase-dead dominant negative GRK2 isoform GRK2 K220R (**Fig 2H**). Additionally, NT- and SBI-553-induced β-arrestin recruitment was reduced in cells with selective genetic ablation of GRK2/3 but not GRK5/6 (**Fig 2I**). In line with the overlapping functional role of GRKs 2 and 3, deletion of either alone was not sufficient to reduce ligand-stimulated β-arrestin recruitment (**Fig S2C**). β-arrestin recruitment was most dramatically reduced in the cells lacking all four GRKs (ΔGRK2/3/5/6), suggesting a role for GRK5/6. The reduced β-arrestin recruitment in the GRK2/3- and GRK2/3/5/6-null lines were not explained by reduced receptor or β-arrestin expression, as basal association was comparable (**Fig S2D**,**E**). These data suggest GRK2/3 is required for intact SBI-553-induced β-arrestin recruitment.

**Figure 2.**
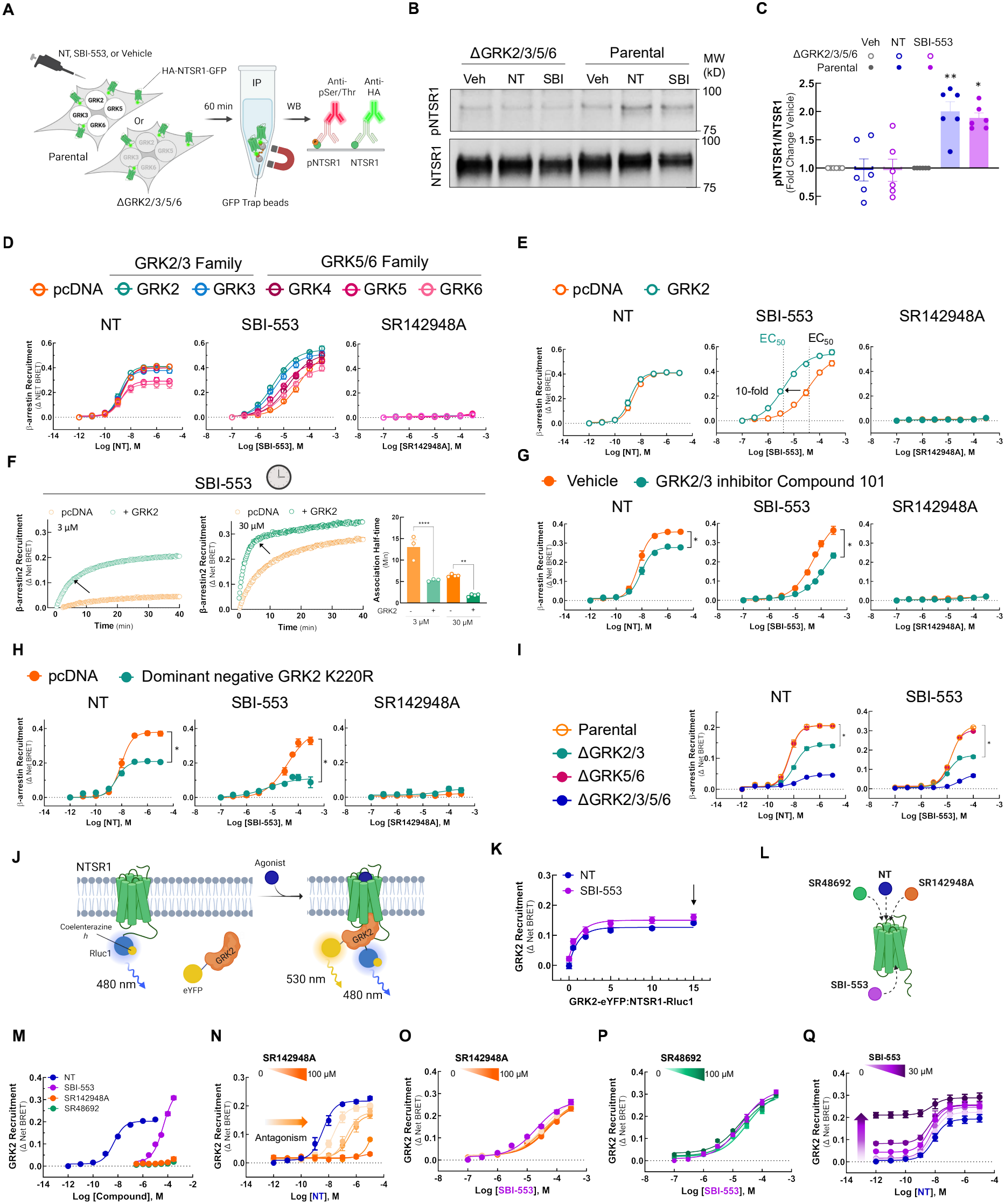
Intact ligand-induced β-arrestin recruitment requires the kinases GRK2/3. **(A)** Schematic of ligand-induced NTSR1 phosphorylation assessed by Western blot in ΔGRK2/3/5/6 and parental cells. **(B)** NTSR1 phosphorylation at threonine residues (pNTSR1) was assessed by western blot using an anti-phosphothreonine antibody. ΔGRK2/3/5/6 HEK293 cells were treated with NT (100 nM), SBI-553 (10 µM), or vehicle for 40 min. **(C)** pNTSR1/NTSR1 presented as fold change relative to vehicle (N=6). **(D)** NT-, SBI-553-, and SR142948A-induced β-arrestin2 recruitment assessed in HEK293T cells overexpressing individual GRK isoforms (N=4). **(E)** Representative graphs highlighting increased SBI-553 potency with GRK2 overexpression. **(F)** HEK293T cells expressing NTSR1-Rluc1 and β-arrestin2-Venus were co-transfected with either pcDNA (orange) or GRK2-FLG (green). Cells were stimulated with 3 µM (left) or 30 µM (middle) SBI-553, and Δ net BRET was calculated over 40 min as an index of β-arrestin2:NTSR1 complex formation. Association half-times (t_1/2_; right) were determined from kinetic curve fits (N=4). **(G and H)** *Pharmacologic and genetic inhibition of GRK2 impair ligand-induced β-arrestin2 recruitment to the NTSR1*. NT-, SBI-553-, and SR142948A-induced β-arrestin2 recruitment was assessed with **(G)** the GRK2/3 inhibitor Compound 101 or **(H)** the phosphorylation-deficient dominant-negative GRK2-K220R mutant. (N=4). **(I)** NT- and SBI-553-induced β-arrestin2 recruitment assessed in GRK2/3/5/6-null HEK293 cells and parental controls (N=3). **(J)** Schematic of the BRET1-based GRK2 recruitment assay. **(K)** Optimization of GRK2-eYFP:NTSR1-Rluc1 complex formation assessed in HEK293T cells transfected with 100 ng/well NTSR1-Rluc1 and GRK2-eYFP:NTSR1-Rluc1 ratios of 0, 0.5, 2, 5, 10, and 15 (N=3). **(L)** Schematic of NTSR1 binding sites for NT, SBI-553, SR142948A, and SR48692. **(M)** Ligand-directed GRK2 recruitment to the NTSR1 assessed by BRET1 following treatment with NT, SBI-553, SR48692, or SR142948A (N=3). **(N–Q)** *GRK2 recruitment was assessed by BRET1 in HEK293T cells transiently expressing NTSR1*. Cells were pretreated with either the indicated antagonist/allosteric modulator or vehicle prior to application of the indicated agonist or vehicle: **(N)** NT ± SR142948A, **(O)** SBI-553 ± SR142948A, **(P)** SBI-553 ± SR48692, **(Q)** NT ± SBI-553 (N=3). Data are mean ± SEM. For (C), statistical analysis was performed by Kruskal-Wallis test followed by Dunn’s multiple comparisons test. For (F), association half-times were compared by ordinary one-way ANOVA followed by Šidák’s multiple comparisons test. For (D, E, G– I, K, M–Q), statistical comparisons of best-fit curve parameters were performed using the extra sum-of-squares F test. *p < 0.05, **p < 0.01, ***p < 0.001, ****p < 0.0001. For curve parameters see **Supplementary Table 2**. For supporting data, see **Supplementary Figure 2**.

### SBI-553 stimulates GRK2 recruitment to the NTSR1

To determine whether SBI-553 promotes GRK2 recruitment to NTSR1, we measured real-time NTSR1–GRK2 complex formation by BRET (**Fig 2J**). Both NT and SBI-553 produced specific, saturable increase in NTSR1–GRK2 association (**Fig 2K**). In concentration-response experiments, each ligand stimulated GRK2 recruitment, while SR142948A and related competitive antagonist SR48692 had no effect alone (**Fig 2L,M**). SR142948A pretreatment produced concentration-dependent rightward shifts in the NT concentration response curve (CRC), consistent with competitive antagonism (**Fig 2N**). In contrast, neither SR142948A nor SR48692 exerted concentration-dependent effects on SBI-553-stimulated GRK2 recruitment (**Fig 2O,P**), consistent with SBI-553 acting from an allosteric site. Applied in combination, SBI-553 agonized and permitted NT-stimulated GRK2 recruitment. SBI-553 pretreatment produced a concentration-dependent rise in the NT CRC baseline, consistent with its agonist activity, and a rise in the NT CRC top, indicating more NTSR1:GRK2 complexes and/or a conformational change bringing the BRET donor and acceptor into closer proximity (**Fig 2Q**). These data indicate that, from its allosteric location, SBI-553 stimulates the recruitment of GRK2 to the NTSR1.

### SBI-553-induced GRK2 and β-arrestin recruitment is G protein independent

GRK2/3 activation and GPCR recruitment are canonically preceded by heterotrimeric G protein activation, the dissociation of G_α_ and G_βγ_, and GRK2/3 binding of dissociated Gβγ^5^. As such, we evaluated the necessity of G protein activation for SBI-553-stimulated GRK2 and β-arrestin recruitment. While NTSR1 preferentially activates the Gq family of G proteins, it is promiscuous, capable of activating at least 12 G protein subtypes across 3 families, including Gq/11, Gi/o, and G12/13^25^. To evaluate the role of each, we assessed ligand-induced GRK2 and β-arrestin recruitment in CRISPR/Cas9 edited HEK293 cells lacking genes for distinct complements of G proteins.

NT-induced GRK2 (**Fig 3A, left**) and β-arrestin (**Fig 3B, left**) recruitment were reduced (E_max_), relative to genetically intact parental lines, in cells lacking all Gq-family G proteins (ΔGq: ΔGNAQ, GNA11)^69^, Gi/o-family G proteins (ΔGi/o: ΔGNAi1, GNAi2, GNAi3, GNAO1, GNAZ, GNAI1, GNAT1, GNAT2)^70^, and the six G proteins of the Gq-, Gs-, and G12-families (i.e., ΔG6: ΔGNAS, GNAL, GNAQ, GNA11, GNA12, and GNA13)^26^. In contrast, SBI-553 stimulated GRK2 recruitment was unaffected by G protein deletion, producing comparable CRCs in parental and all G protein-null lines (**Fig 3A, right**). SBI-553 stimulated β-arrestin recruitment was unaffected in the Gq-family and ΔG6 line, and indistinguishable from parental cells in the Gi/o line at all but the highest concentration evaluated **(Fig 3B, right**). In addition to changes in the total number of NTSR1:β-arrestin complexes, there were also differences in the speed of β-arrestin recruitment in the ΔG6. In genetically intact cells, SBI-553 recruitment is slower than NT-induced recruitment (at EC_80_). Relative to the parental line, NT-induced recruitment was slower with G protein deletion, while SBI-553-induced recruitment was faster (**Fig S3A**,**B**). SBI-553- and NT-stimulated β-arrestin recruitment at comparable rates in ΔG6 cells (**Fig S3C**). Like β-arrestin2, β-arrestin1 recruitment by NT but not SBI-553 was reduced in the ΔG6 line (**Fig S3D**).

**Figure 3.**
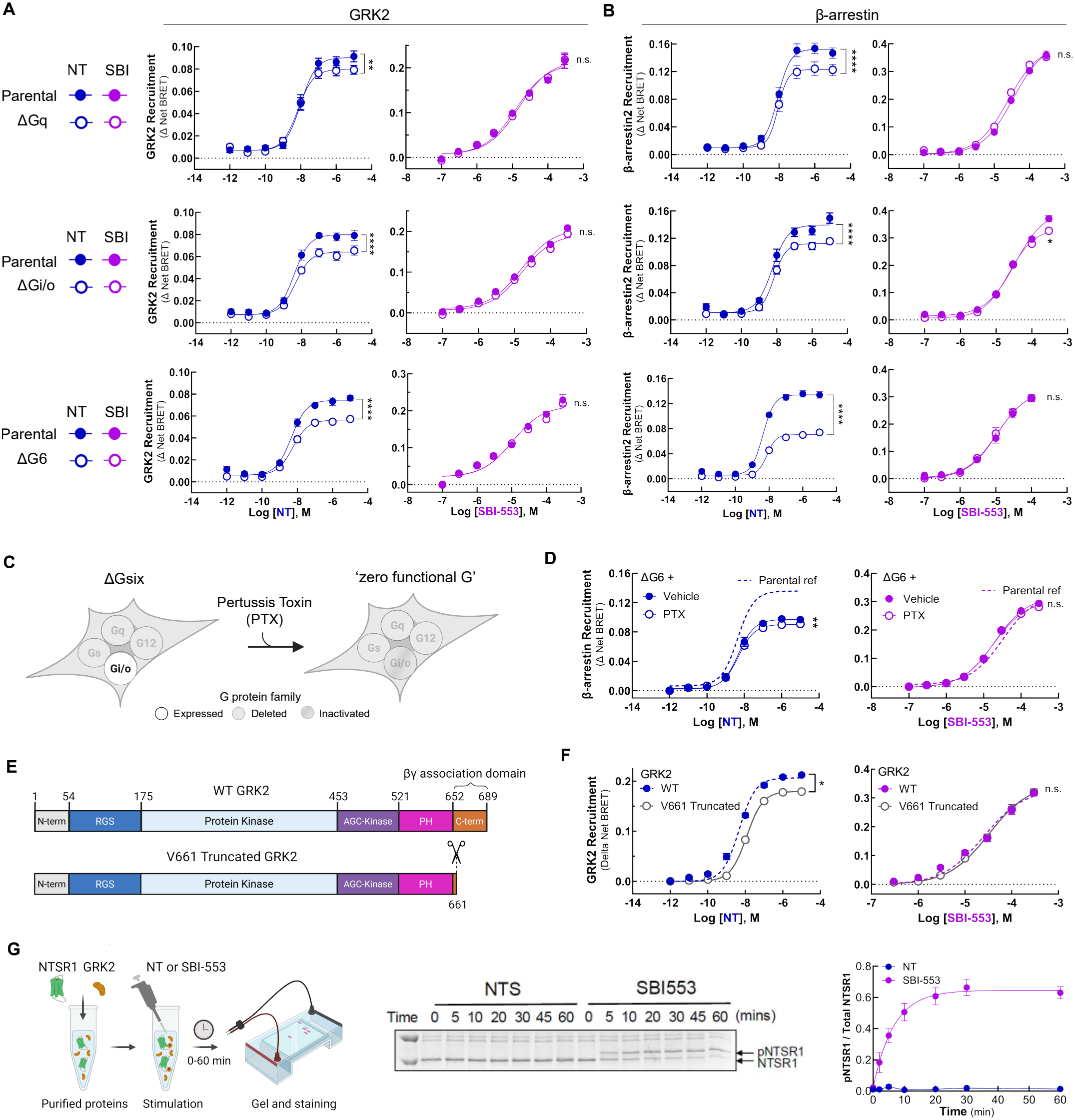
SBI-553 stimulates GRK2 recruitment to the NTSR1 by a G protein-independent mechanism. **(A)** GRK2 recruitment stimulated by NT (blue) and SBI-553 (purple) was assessed in G protein-deficient cells, including ΔGq KO (GNAQ/GNA11 null) cells (top), ΔGi/o KO (GNAI null) cells (middle), and ΔG6 KO (GNAS, GNAL, GNAQ, GNA11, GNA12, GNA13 null) cells (bottom) (N=3). **(B)** β-arrestin2 recruitment stimulated by NT (blue) and SBI-553 (purple) was assessed in G protein-deficient cells, including ΔGq KO (GNAQ/GNA11 null) cells (top), ΔGi/o KO (GNAI null) cells (middle), and ΔG6 KO (GNAS, GNAL, GNAQ, GNA11, GNA12, GNA13 null) cells (bottom) (N=3). **(C)** Schematic of ΔG6 KO cells treated with pertussis toxin (PTX) to generate “zero functional G” cells lacking all Gα proteins. **(D)** NT- and SBI-553-stimulated β-arrestin2 recruitment to the NTSR1 was assessed in “zero functional G” cells and their parental control line (dashed line). Cells were pretreated with either 300 ng/mL PTX (open circles) or vehicle (filled circles) before application of NT or SBI-553 (N=5). **(E)** Domains of WT GRK2 and the V661 truncated mutant, which lacks Gβγ association. Figure adapted from Koch et al. (1993). **(F)** NT- and SBI-553-stimulated GRK2 recruitment to the NTSR1 was assessed in HEK293T cells transiently expressing either WT GRK2 or V661 truncated GRK2 (N=3) **(G)** Schematic of experimental design for measuring phosphorylation of purified NTSR1 by GRK2 in the absence of Gβγ. NT- and SBI-553-stimulated phosphorylation of NTSR1 was measured for 1 hour in the absence of Gβγ. Ratio of pNTSR1 to NTSR1 following NT or SBI-553 exposure (N=4). Data are mean ± SEM. Statistical comparisons of best-fit curve parameters were performed using the extra sum-of-squares F test. *p < 0.05, **p < 0.01, ***p < 0.001, ****p < 0.0001. For curve parameters see **Supplementary Table 3**. For supporting data, see **Supplementary Figure 3**.

Cells lacking all G proteins are not viable long term, but a transient ‘zero functional G state’ can be achieved by inactivating remaining Gi/o proteins in the ΔG6 line with pertussis toxin^26^ (PTX, **Fig 3C**). NT-induced β-arrestin recruitment was reduced in a ‘zero functional G state’ while SBI-553-induced β-arrestin recruitment was not (**Fig 3D**). PTX application had only a minor additional effect on NT-induced β-arrestin recruitment, though its concentration and exposure were sufficient to inactivate Gi/o G proteins^26^ (**Fig S3E**).

To examine the role of released G_βγ_ in ligand-induced NTSR1 recruitment, we evaluated recruitment of a truncated GRK construct in which the G_βγ_ association domain was removed^27^ (**Fig 3E**). Relative to WT GRK2, NT-induced recruitment of this truncated GRK2 was reduced, while SBI-553-induced recruitment was intact (**Fig 3F**).

Notably, substantial NT-induced GRK2 and β-arrestin recruitment persisted despite G protein deletion and inactivation. These data suggest that NT can stimulate GRK2 and β-arrestin recruitment by both G protein-dependent and -independent mechanisms. In line with this, we see that β-arrestin recruitment to other Class A GPCRs, including the GHSR (**Fig S3F**) and D2 receptor (**Fig S3G**), as reported^9^, have a portion of their β-arrestin recruitment that is G protein-independent. In contrast, SBI-553 stimulated NTSR1 association appears wholly G protein-independent. In line with this conclusion, in an *in vitro* system containing only purified NTSR1 and GRK2 but not G_βγ_, SBI-553 stimulated NTSR1 phosphorylation within an hour while NT-stimulated GRK2 phosphorylation is undetectable in the first hour (**Fig 3G**).

### Independent of G protein activation, β-arrestin mediates NTSR1 internalization and degradation

We next explored the signaling and trafficking consequences of NTSR1:β-arrestin association in the absence of G protein activation. Both G proteins and β-arrestins can mediate the phosphorylation and activation of the extracellular signal-regulated kinase (ERK) (i.e., phospho-ERK or pERK). β-arrestins are necessary for prolonged (i.e., >30 min) pERK following NTSR1 activation by NT^15^, but it is not known whether they are sufficient. In line with previous observations, in genetically intact HEK293 cells expressing human NTSR1, NT produced both a rapid (i.e., within 5 min) and a long-lasting (i.e., >60 min) increase in pERK (**Fig 4A**). In contrast, no increase in pERK was identified in ΔG6 cells. In line with a G protein activation requirement for NTSR1 pERK generation, and our previous observation^15^, NT but not SBI-553 stimulated increases in pERK (**Fig 4B**). These data suggest that NTSR1 activation-associated increases in pERK require G proteins.

**Figure 4.**
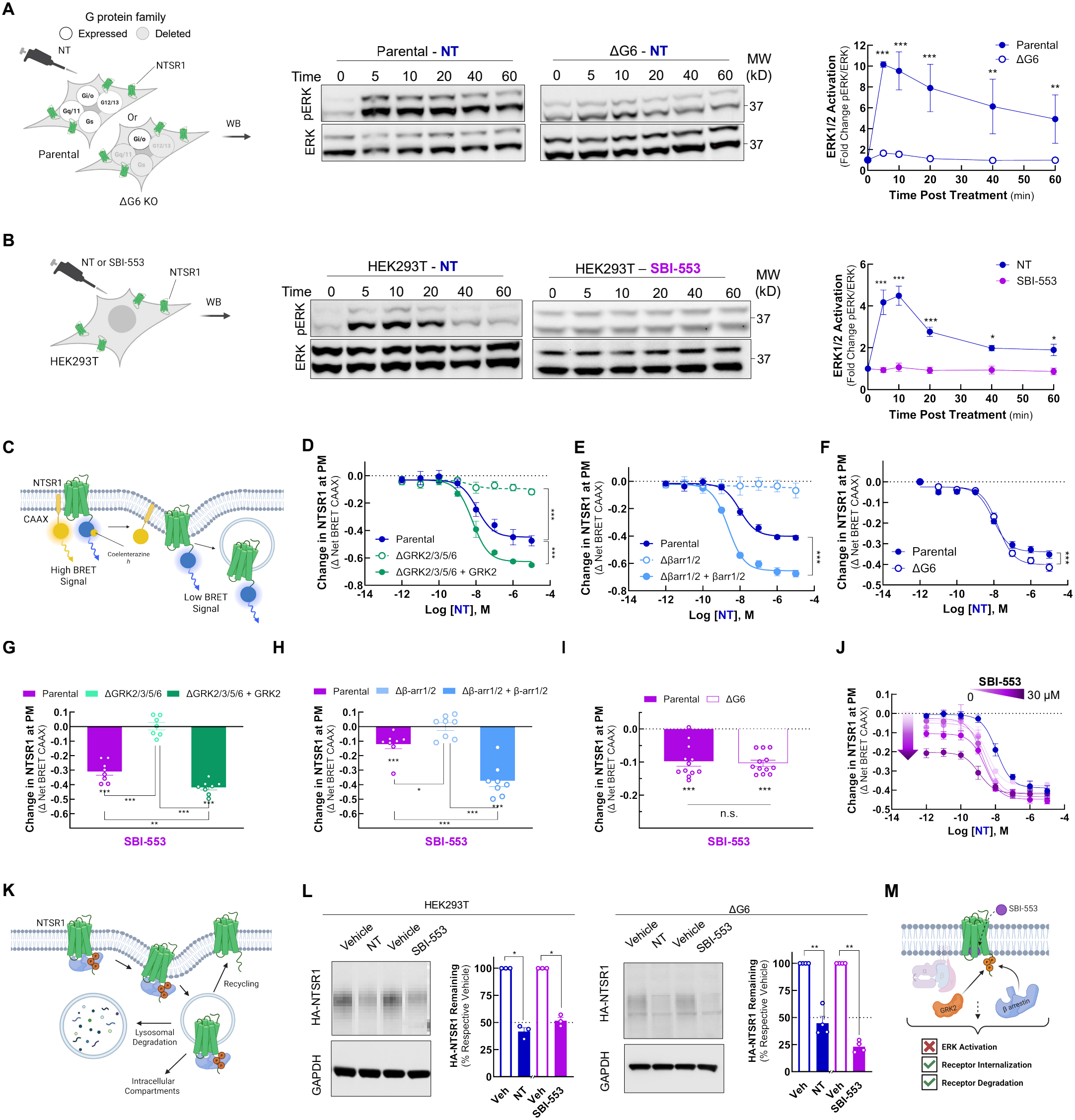
In the absence of activated G proteins, β-arrestin mediates receptor trafficking and degradation but not signaling via ERK. **(A-B)** NTSR1-expressing cells were treated with NT (100 nM) or SBI-553 (10 µM) for 0, 5, 10, 20, 40 or 60 min. Phosphorylated ERK (pERK) and total ERK in whole-cell lysates were assessed by Western blot. Representative time course blot (middle) and densitometric quantification (right). **(A)** NT in ΔG6 vs parental. **(B)** NT vs SBI-553 in HEK293T. N=3-5. Timepoints within treatment groups were compared with time 0 by two-way mixed model ANOVA followed by Šidák’s multiple comparisons test. **p<0.01, ***p<0.001 indicate differences within treatment vs time 0. **(C)** Schematic of bystander BRET NTSR1 internalization assay. NT-induced NTSR1 internalization was assessed in **(D)** parental and ΔGRK2/3/5/6 cells in the absence and presence of GRK2 rescue, **(E)** parental and Δβ-arrestin1/2 cells in the absence and presence of β-arrestin1/2 rescue, and **(F)** parental and ΔG6 cells (N=3). SBI-553 (30 µM)-induced NTSR1 internalization was assessed in **(G)** parental and ΔGRK2/3/5/6 cells in the absence and presence of GRK2 rescue, **(H)** parental and Δβ-arrestin1/2 cells in the absence and presence of β-arrestin1/2 rescue, and **(I)** parental and ΔG6 cells (N=3). Best-fit curve parameters were compared using the extra sum-of-squares F test. **(J)** Effect of increasing concentrations of SBI-553 on NT-induced NTSR1 internalization. **(K)** Schematic of the NTSR1 degradation assay. **(L)** The effect of NT (100 nM in HBSS vehicle) and SBI-553 (10 µM in 5% HP-β-CD vehicle) on 3xHA-NTSR1 abundance 24 hours post treatment in HEK93T (left) and ΔG6 cells (right) was assessed by Western blotting using an anti-HA directed antibody. Vehicle standardized treatment effects were compared by independent one sample t tests against a hypothetical value of 100. **(M)** Summary, SBI-553’s G protein independent GRK and β-arrestin recruitment result in NTSR1 trafficking and degradation. Data are mean ± SEM. *p<0.05, **p<0.01, ***p<0.001. For curve parameters and statistical comparisons see **Supplementary Table 4**. For supporting data, see **Supplementary Figure 4**.

β-arrestins can scaffold AP2 and clathrin to stimulate GPCR internalization and trafficking^28,29^. We monitored NTSR1 internalization by bystander BRET (**Fig 4C**), finding that both NT- and SBI-553-induced NTSR1 internalization was GRK-dependent, β-arrestin-dependent, and G protein independent. NT-induced NTSR1 internalization was abolished in ΔGRK2/3/5/6 cells and restored with re-expression of GRK2 (**Fig 4D**). NT-induced NTSR1 internalization was abolished in Δβ-arrestin1/2 cells and restored with re-expression of β-arrestin1/2 (**Fig 4E**). NT-induced NTSR1 internalization was not only retained but modestly increased in ΔG6 cells (**Fig 4F**). SBI-553 was not sufficiently potent in the bystander BRET internalization assay to permit full CRC delineation (**Fig S4**), so we focused on effects at a single 30 µM concentration. As for NT, SBI-553 induced internalization was abolished by GRK deletion and rescued by GRK2 supplementation (**Fig 4G**), abolished by β-arrestin1/2 deletion and rescued by β-arrestin1/2 supplementation (**Fig 4H**), and unaffected by G protein ablation (**Fig 4I**). In combination, SBI-553 pre-treatment stimulated internalization on its own and permitted NT-induced internalization to continue, increasing NT internalization potency 10-fold (**Fig 4J**).

Following internalization, GPCRs can be recycled back to the plasma membrane, trafficked to intracellular compartments, or degraded^30^ (**Fig 4K**). To determine the fate of the NTSR1 following stimulation with NT, SBI-553, or respective vehicles, we monitored total NTSR1 levels 24 hours after treatment by Western blotting, finding that both NT and SBI-553 stimulated NTSR1 degradation, leaving 40-50% of the receptor present at the time of treatment intact (**Fig 4L**). In line with the G protein independence of NTSR1 internalization, ligand-induced NTSR1 degradation persisted in ΔG6 cells. Together, these data suggest that in the absence of G protein activation, GRK-driven β-arrestin association is sufficient to stimulate NTSR1 trafficking and degradation (**Fig 4M**).

### GRK2 recruitment by direct intermolecular interactions

To determine how SBI-553 stimulates NTSR1:GRK2 association independent of G protein activation to drive NTSR1 trafficking and degradation, we turned to structural data. SBI-553 binds an intracellular site in NTSR1’s core, where it is positioned to interact with associating transducers^25,31^. A cryo-EM structure shows SBI-553 bound within NTSR1’s core at the interface between NTSR1 and GRK2^16^ (**Fig 5A**). In molecular dynamics (MD) simulations of the NTSR1:GRK2 complex structure in the absence of SBI-553, GRK2’s N-terminus moves further into the receptor’s core (**Fig 5B**) and occupies a similar space as the G protein C termini (**Fig 5C**). This suggests that, as for the G protein C-termini^25,31^, the GRK2 N-terminus adopts an alternative conformation in the presence of SBI-553, stabilized by direct contacts with the compound. Examining the model, several GRK2 residues may contribute to an attractive interaction between GRK2 and the SBI-553-occupied receptor core (**Fig 5D**). An electrostatic interaction between the carboxylate of GRK2’s glutamic acid at position 5 (E5) and the OH of SBI-553’s amino alcohol moiety was the only potential polar interaction. E5 replacement with non-polar residues (i.e., E5V, E5A), however, produced only a modest reduction in GRK2 potency and exerted similar effects on NT- and SBI-553-stimulated GRK2 recruitment (**Fig 5E**), suggesting the carboxylate side chain does not participate in a stable interaction with the compound. Indeed, in the original map, while other side chains are fully resolved, there is a lack of density for E5’s carboxylate and for SBI-553’s OH (**Fig 5F**), suggesting flexibility and lack of a stable interaction. Both primary data and molecular dynamics simulations identify GRK2’s leucine at position 4 (L4) as the GRK2 residue closest to SBI-553, within sufficient proximity to contribute attractive van der Waals interactions (**Fig 5G**). Indeed, mutating L4 (i.e., L4V, L4A) reduced the potency with which SBI-553 stimulated GRK2 recruitment without impacting the potency of NT-stimulated recruitment (**Fig 5H**). These data suggest that SBI-553 promotes formation of an NTSR1:GRK2 complex in which GRK2 has adopted an alternative, shallow binding conformation stabilized by nonpolar interactions with the compound.

**Figure 5.**
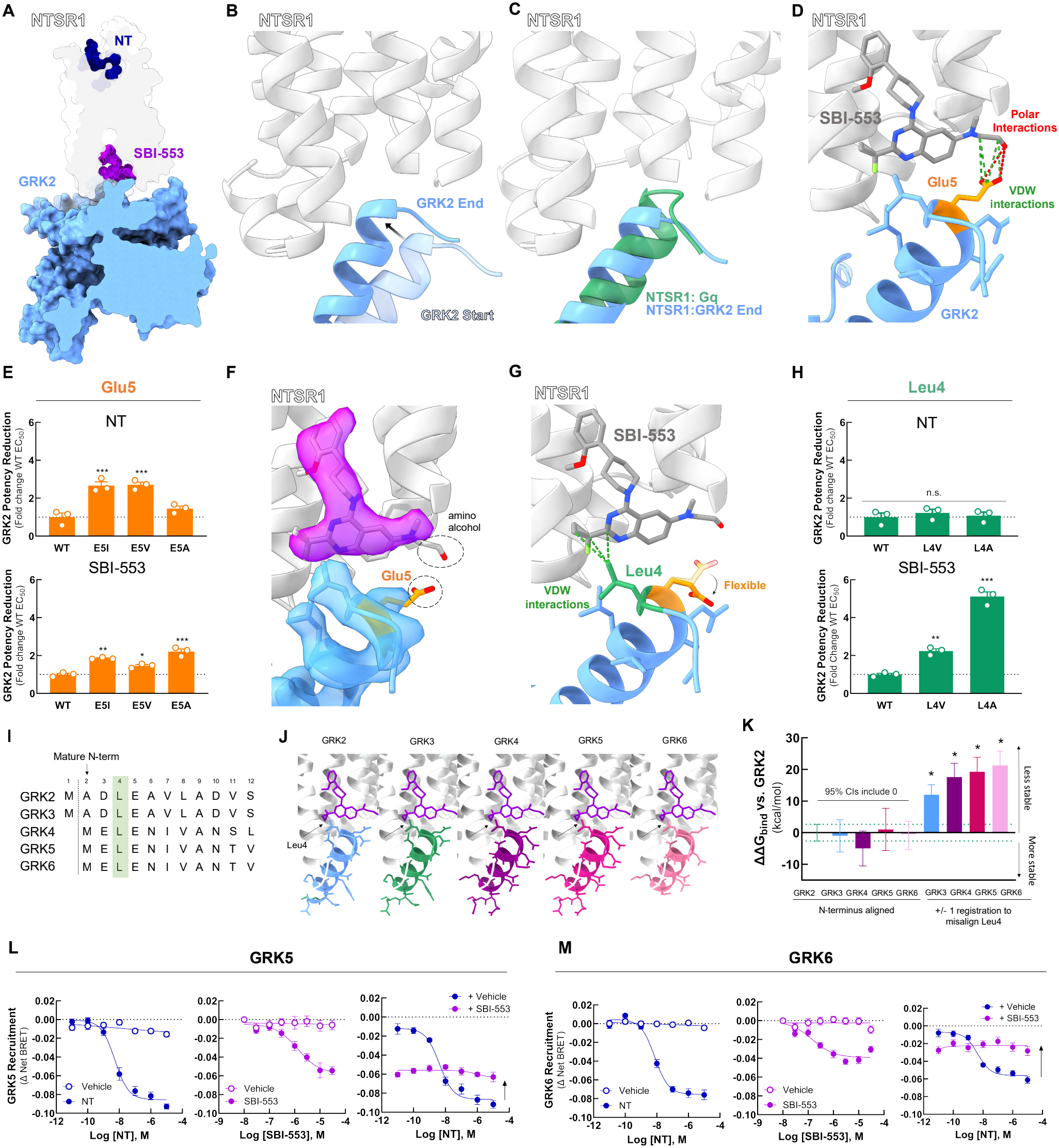
SBI-553 promotes the association of NTSR1 and GRKs by direct intermolecular interactions. **(A)** Structure of NTSR1 bound by SBI-553 and NT in complex with GRK2, PDB 8JPB^16^. **(B)** Molecular dynamics simulations suggest GRK2 moves deeper into the NTSR1 pocket in the absence of SBI-553, **(C)** adopting a similar geometry to the C-terminus of G proteins (i.e., Gq). Overlay of GRK2 ending position and NT-bound NTSR1:Gq PDB 8FMZ^31^. **(D)** GRK2 residues positioned to interact with SBI-553 within the NTSR1 intracellular binding pocket (8JPB). **(E)** Fold-change of EC_50_ values from NT- and SBI-553-stimulated concentration-response curves of GRK2 recruitment by GRK2 mutant with alanine or valine substitution at E5 (N=3). **(F)** 8JPB density maps do not support a stabilizing GRK2 E5 – SBI-553 amino alcohol interaction. **(G)** The closest GRK2 residue to SBI-553 with that most potential contacts is L4. **(H)** Fold-change of EC_50_ values from NT- and SBI-553-stimulated concentration-response curves of GRK2 recruitment by GRK2 mutant with alanine or valine substitution at L4 (N=3). **(I)** Alignment of GRK N-terminal sequences (numbered relative to GRK2) suggests conserved L4 aligns across GRK2–6 (green shading). **(J)** GRK2-templated models accommodate a conserved αN-helix interface with SBI-553. Representative views of the NTSR1–SBI-553–GRK2 structure (PDB ID: 8JPB) and GRK3–6 homology models. The aligned leucines occupy the corresponding position beneath SBI-553 (indicated by arrows). **(K)** Displacing the conserved αN register produces less favorable predicted association energies. MM/GBSA estimates for leucine-aligned models (left) and misregistered controls (right) are shown relative to NTSR1–SBI-553–GRK2. Positive values indicate less favorable association. Bars show means and 95% CIs from four independently seeded restrained simulations per model, incorporating GRK2-reference uncertainty. Asterisks indicate intervals excluding zero. Native register intervals for all GRKs include zero. N = 4 independently seeded simulation trajectories per model, with 20 frames averaged per trajectory. Ligand-directed (L) GRK5 or (M) GRK6 recruitment to the NTSR1 assessed by BRET1 following treatment with (left) NT or (middle) SBI-553 (middle). Cells were pretreated with SBI-553 or vehicle prior to application of NT (right, N=3). Data are mean ± SEM. For (E) and (H), statistical analysis was performed by ordinary one-way ANOVA with Dunnett’s multiple comparisons test..*p < 0.05, **p < 0.01, ***p < 0.001, ****p < 0.0001. For curve parameters see **Supplementary Table 5**. For supporting data, see **Supplementary Figure 5**.

This glue-like effect mediated by L4 is likely to stabilize complexes with other GRKs as well. Sequence alignment suggests that L4 is shared and similarly positioned in GRKs 2, 3, 4, 5 and 6 (**Fig 5I**) and GRK homology models based on the NTSR1:SBI-553:GRK2 structure (**Fig 5J**) suggest GRK 3, 4, 5, and 6 complexes are also energetically favorable (**Fig 5K**). Following receptor activation, in contrast to GRKs 2/3, GRKs 5/6 tend to be displaced from the GPCR, producing a reduction in GRK-GPCR BRET^32^. Indeed, we see that NT produces a concentration-dependent reduction in NTSR1 association with GRKs 5 (**Fig 5L**) and 6 (**Fig 5M**). SBI-553 produces a more modest reduction in association alone. When applied together, SBI-553 blunted NT-induced GRK5/6 dissociation, consistent with complex stabilization.

### Across ligands, NTSR1:GRK2 complex stability predicts β-arrestin potency

If SBI-553’s β-arrestin recruitment is a function of its ability to promote NTSR1:GRK association (i.e., act as an NTSR1:GRK molecular glue) then NTSR1:GRK complex stability should predict β-arrestin activity across a related ligand series. To test this, we assessed the relationship between estimated NTSR1:GRK2 complex stability, as determined by *in silico* docking scores, and β-arrestin recruitment potency across compounds structurally related to SBI-553. Using Glide SP, Autodoc Vina and a grid centered on the SBI-553 binding site, we docked 94 analogs with experimentally determined BRET β-arrestin2 EC_50_ values into three receptor models (**Fig 6A**): the NTSR1:GRK2 complex (optimized from 8JPB)^16^, NTSR1 only (the receptor chain of 8JPB), and the NTSR1:β-arrestin1 complex (optimized from 8ZYT)^17^. All models were based on published cryo-EM structures solved with SBI-553.

**Figure 6.**
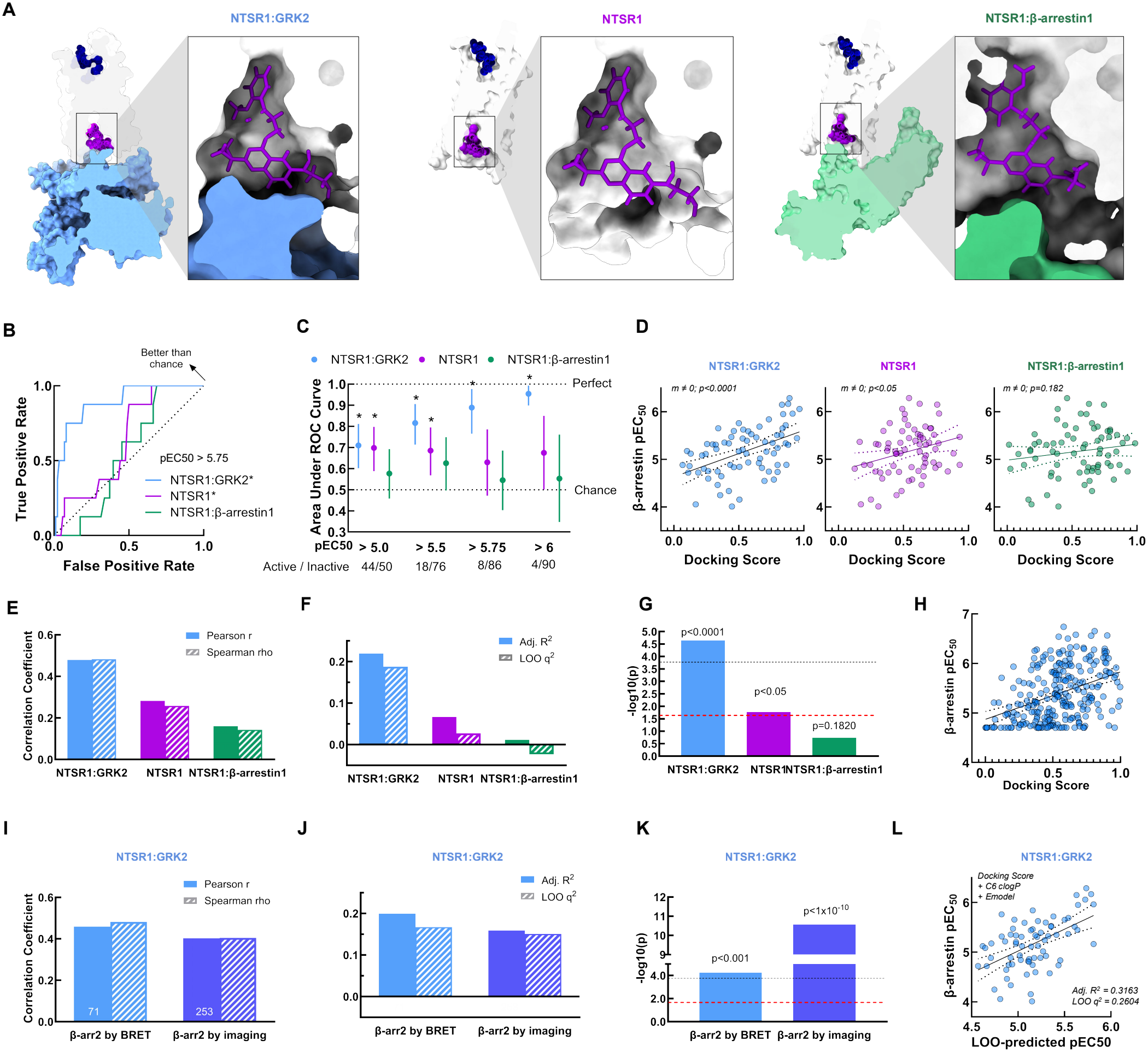
NTSR1-ligand-GRK2 complex stability predicts β-arrestin recruitment potency. Composite docking scores combined percentile ranks for Glide docking scores and five-seed mean Vina scores with equal weighting; higher scores indicate more favorable docking. Percentiles were calculated using a common 94-compound reference for B–G and L, and a 433-compound reference for H–K. N denotes the number of compounds. Docking was assessed in three models. The NTSR1–GRK2 model was based on the NTSR1:SBI-553:GRK2 structure PDB: 8JPB. Receptor-only NTSR1 was derived from this GRK2-bound structure with GRK2 omitted. The NTSR1–β-arrestin1 model was based on the NTSR1:SBI-553:β-arrestin1 structure PDB 8ZYT. **(A)** Comparison of the intracellular ligand-binding pocket across models. Cutaway molecular surface representations of NTSR1 in complex with GRK2 (left), NTSR1 alone (center), and NTSR1 in complex with β-arrestin1 (right). SBI-553 is shown in magenta, with spheres in the overview structures and sticks in the enlarged views. The orthosteric ligand is shown as dark-blue spheres. Boxed regions indicate the intracellular pocket enlarged in the adjacent insets, illustrating the ligand’s placement within the receptor cavity and its proximity to GRK2 or β-arrestin1. **(B)** Composite docking scores distinguish higher-potency BRET ligands. ROC curves classify compounds with BRET-derived β-arrestin2 recruitment pEC50 >5.0 (N=94; 44 active and 50 inactive). The dotted diagonal indicates chance discrimination. **(C)** NTSR1–GRK2 scores show the highest numerical discrimination at the more stringent potency thresholds (bootstrap mean AUCs with 95% Cis). **(D)** Among active compounds, BRET potency correlates with NTSR1–GRK2 and NTSR1-only composite scores. Composite scores are plotted against β-arrestin2 recruitment pEC50 for the same 71 compounds with pEC50 >4 in each model. **(E)** NTSR1–GRK2 scores have the strongest observed correlations with BRET potency. Pearson r and Spearman rho are shown as solid and hatched bars, respectively. **(F)** The NTSR1–GRK2 model has the highest numerical LOO predictive performance. Training adjusted R^2^ and leave-one-out predictive q^2^ are shown as solid and hatched bars, respectively. **(G)** Slope tests support associations for NTSR1–GRK2 and NTSR1-only scores. Bars show −log_10_(p) for the corresponding regression slopes. Reference lines at p=0.05 and p=0.001. **(H)** NTSR1–GRK2 scores also correlate with active compound imaging-derived β-arrestin2 translocation potency (N=433; 253 active and 180 inactive). **(I)** BRET and imaging β-arrestin assays have similarly sized observed show similar Pearson r and Spearman rho values with NTSR1–GRK2 scores. **(J)** Both assays retain positive LOO predictive performance. **(K)** Composite-score slopes differ from zero in both assay populations. Bars show −log_10_(p) for the BRET and imaging asays, with reference lines as in G. **(L)** Observed versus LOO-predicted pEC_50_ is shown for a multivariate model incorporating NTSR1–GRK2 composite score, C6 cLogP, and Glide Emodel (N=71). Each prediction excludes that compound from training. Solid lines and dotted bands in D, H, and L indicate linear fits and 95% confidence intervals for the mean response. Training adjusted R^2^ and leave-one-out cross-validated predictive q^2^ are shown. P-values are from two-sided t-tests of linear-regression slopes against zero, without multiple-testing correction.

As binary classifiers of β-arrestin compound activity, NTSR1:GRK2 scores discriminated active from inactive compounds significantly better than chance (**Fig 6B**) at every potency threshold tested (**Fig 6C**). NTSR1-only performed comparably at lower thresholds but lost predictive power at higher ones, where NTSR1:GRK2 became superior. In contrast, the NTSR1:β-arrestin1 model did not perform better than random classification at any threshold. Across the series, NTSR1:GRK2 scores, and, to a lesser extent, NTSR1-only scores, correlated significantly with β-arrestin potency, whereas scores from the NTSR1:β-arrestin1 model did not (**Fig 6D–G**). These findings suggest that computed NTSR1:GRK2, but not NTSR1:β-arrestin1, complex stability predicts compound β-arrestin agonism. While at first counterintuitive, this aligns with the observation that limited density from β-arrestin was resolved within the radius around SBI-553 typically required for a direct interaction^17^.

To test whether NTSR1:GRK2 predictive validity holds across assay platforms and generalizes beyond the quinazoline series^33^, we compared NTSR1:GRK2 docking scores with potencies from an orthogonal fluorescence imaging β-arrestin2 translocation assay in U2OS cells stably expressing NTSR1 and β-arrestin2-GFP^34,35^ across an expanded, chemically diverse set of 433 ligands (99 unique Bemis–Murcko scaffolds; **Fig 6H**). NTSR1:GRK2 docking scores correlated with imaging-derived EC50 values to a comparable degree as with BRET-derived potencies (**Fig 6I-J**), achieving even stronger statistical significance owing to the larger sample size (**Fig 6K**).

The variance explained by docking score alone is modest (i.e., 15-22%) but comparable to benchmark performance of physics-based scoring functions against binding data^36^, and notable for a functional, cell-based readout. In the 94-compound BRET dataset, explained variance could be doubled in stepwise ordinary least-squares models by adding additional ligand and pose information, including logP of the C6 substituent and Glide Emodel, a composite of docking score, protein–ligand interaction energy, and ligand strain (**Fig 6L**). Thus, NTSR1:GRK2 complex stability predicts β-arrestin agonism, with substituent-lipophilicity and docking pose quality terms adding explanatory power.

### NTSR1:GRK2 structure-guided design permits tailoring of ligand β-arrestin potency and internalization and degradation efficacy

The most stringent test of a structural model is whether it enables prospective design. If ligand stabilization of the GRK2-bound NTSR1 conformation determines β-arrestin recruitment, then the GRK2-bound structure should guide the design of analogs with tailored β-arrestin activity. To test this, we profiled a series of SBI-553 analogs selected to probe specific predictions about the NTSR1:ligand:GRK2 structure–β-arrestin activity relationship. We created a panel of 17 analogs of SBI-553 and assessed them for NTSR1 GRK2 agonism, β-arrestin2 agonism, and NT-induced Gq antagonism (**Fig 7A**). Consistent shared molecular determinants, compound GRK2 and β-arrestin agonistic potency were highly correlated (**Fig 7B**). Notably, small changes to the SBI-553 scaffold resulted in pronounced differences in GRK2 and β-arrestin potency. We identified compounds with both reduced and improved agonist activity that also retained Gq antagonism, suggesting that these activities can be tuned independently.

**Figure 7.**
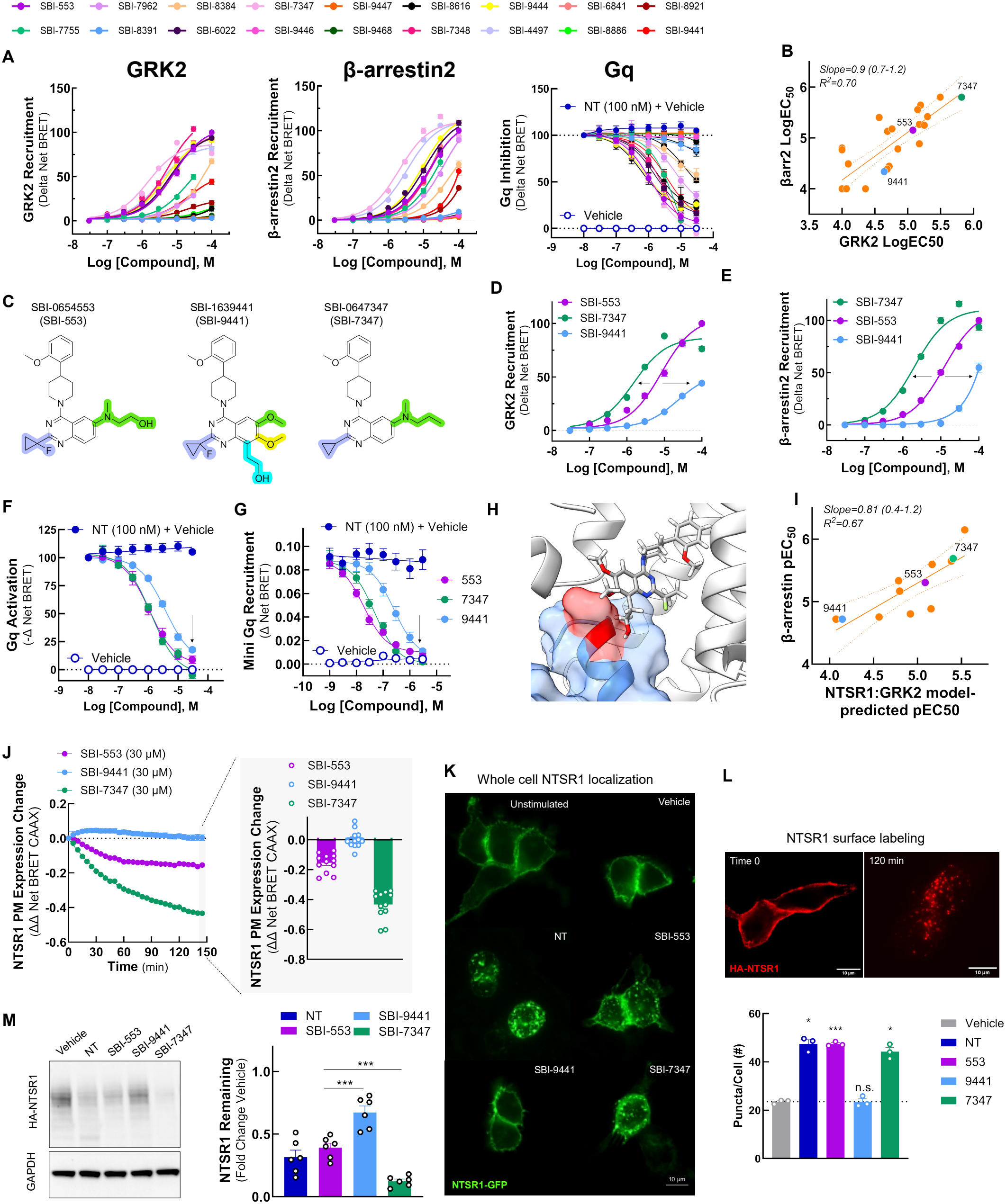
Ligand β-arrestin agonism, internalization, and degradation efficacy can be tailored using NTSR1-GRK2 structure-guided design. **(A)** SBI-553 analogs exhibit varied GRK2 and β-arrestin2 agonism and Gq antagonism. NTSR1 signaling by SBI-553 and 17 analogs was assessed in HEK293 cells for GRK2 recruitment (left), β-arrestin2 recruitment (middle), and inhibition of NT-stimulated Gq activity (right). **(B)** Correlation between EC_50_ values of individual analog-stimulated GRK2 and β-arrestin2 recruitment was analyzed. Highlighted compounds include SBI-553 (purple), SBI-7347 (green), and SBI-9441 (blue). **(C)** Structures of SBI-553, SBI-7347, and SBI-9441. **(D–G)** Comparison of SBI-553-, SBI-7347-, and SBI-9441-induced signaling. **(D)** GRK2 recruitment by BRET1 was assessed after treatment with SBI-553, SBI-7347, and SBI-9441 (N=3). **(E)** β-arrestin2 recruitment by BRET1 was assessed after treatment with SBI-553, SBI-7347, and SBI-9441 (N=4). **(F)** NT-induced Gq activation was assessed by TRUPATH in the absence and presence of SBI-7347 and SBI-9441 (N=3). **(G)** NT-induced mini-Gq recruitment to NTSR1 in HEK293T cells was assessed in the absence and presence of SBI-7347 and SBI-9441 (N=3). **(H)** Docking of SBI-9441 into the SBI-553 binding site of NTSR1-GRK2 PDB: 8JPB structure predicts steric clash (highlighted red) with GRK2. **(I)** The NTSR1:GRK2 structure-based multivariate model predicts analog β-arrestin2 recruitment potency. Observed β-arrestin2 pEC50 values are plotted against model-predicted pEC50 values (solid line, linear fit; dotted lines, 95% confidence band), with SBI-553 (purple), SBI-7347 (green), and SBI-9441 (blue) highlighted. **(J)** SBI-553-, SBI-7347-, and SBI-9441-induced (30 µM) NTSR1 internalization was assessed in HEK293T cells by BRET1 over 150 min (N=3). **(K)** NTSR1-GFP-transfected cells were treated with vehicle (HP-β-CD), NT (100 nM), SBI-553 (10 µM), SBI-7347 (10 µM), or SBI-9441 (10 µM). NTSR1 localization (green) and nuclei (blue, DAPI) were visualized by widefield fluorescence microscopy (N=4). **(L)** Cells were transfected with HA-tagged NTSR1, treated with vehicle (HP-β-CD), NT (1 µM), SBI-553 (10 µM), SBI-7347 (10 µM), or SBI-9441 (10 µM), fixed, and stained with anti-HA antibody. Quantification of intracellular NTSR1 puncta per cell using ImageJ/FIJI (N=3). **(M)** Western blot detection of 3×HA-NTSR1 degradation in HEK293T cells and HA/GAPDH quantification of ligand-induced degradation. Cells were pretreated with actinomycin D followed by stimulation with 1 µM NT, 10 µM SBI-553, 10 µM SBI-7347, or 10 µM SBI-9441 (N=6). Data are mean ± SEM. For (L), statistical analysis was performed by repeated-measures one-way ANOVA with Geisser-Greenhouse correction followed by Tukey’s multiple comparisons test. For (M), statistical analysis was performed by Kruskal-Wallis test followed by Dunn’s multiple comparisons test. *p < 0.05, **p < 0.01, ***p < 0.001, ****p < 0.0001. For curve parameters see **Supplementary Table 6**. For supporting data, see **Supplementary Figures 6 and 7**.

Building down from the portion of the scaffold oriented toward the associating GRK2 resulted in compounds with reduced GRK2 potency. Modelling predicted that C8 quinazoline substitution would disrupt GRK2 association through steric exclusion. SBI-1639441 (SBI-9441), an analogue of SBI-553 with a new 2-hydroxyethyl group at position 8 (**Fig 7C**), exhibited reduced GRK2 agonism (**Fig 7D**, rightward EC_50_ shift), reduced β-arrestin agonism (**Fig 7E**, rightward EC_50_ shift with minimal activity below 100 µM), and preserved Gq antagonistic efficacy (**Fig 7F**). We confirmed that, like SBI-553, SBI-9441 prevented Gq association, with complete blockade by 3 µM (**Fig 7G**). SAR studies indicate that the change in GRK2 and β-arrestin agonism is attributable to SBI-9441’s 8-(2-hydroxyethyl) group rather than its 6-, 7-dimethoxy groups (**Fig S7**). In line with this finding, docking SBI-9441 in the SBI-553-binding pocket of the NTSR1–SBI-553–GRK2 structure revealed a clash between the C8 2-hydroxyethyl group of SBI-9441 and the backbone carbonyl of GRK2 E5, which is absent with SBI-553 (**Fig 7H**).

In line with our finding that GRK2 E5 does not form a polar interaction with SBI-553, attempts to design compounds with improved GRK2 potency stabilized by an electrostatic interaction with this residue were unsuccessful (i.e., SBI-8886, SBI-9447 and SBI-9446). Rather than polar interactions, modelling predicted that lipophilic C6 quinazoline substitution would increase GRK2 and β-arrestin potency. SBI-0647347 (SBI-7347), an analogue in which SBI-553’s polar C6 amino alcohol is replaced with lipophilic propyl (**Fig 7C**), exhibited more potent GRK2 agonism (**Fig 7D**, leftward EC_50_ shift), more potent β-arrestin agonism (**Fig 7E**, leftward EC_50_ shift), and unchanged Gq antagonistic potency and efficacy (**Fig 7F,G**). SAR studies indicate that the improved GRK2 and β-arrestin agonism is attributable to SBI-7347’s C6 lipophilic propyl group rather than its lack of cyclopropyl fluorination (**Fig S7**). The multivariate regression model integrating NTSR1:GRK2 complex stability and ligand and pose characteristics explains compound activity in this series and correctly ranks SBI-553, SBI-9441, and SBI-7347 GRK2 and β-arrestin potency (**Fig 7I**).

To determine whether compounds with distinct GRK2 and β-arrestin activities differentially regulate downstream receptor fate, we assessed the effects of SBI-553, SBI-9441, and SBI-7347 on NTSR1 trafficking and degradation. Relative to benchmark SBI-553, SBI-9441, a compound with a reduced NTSR1:GRK2 complex stability metric and reduced GRK2 and β-arrestin potency failed to stimulate within two hours of treatment NTSR1 internalization as assessed by bystander BRET (**Fig 7J**) and NTSR1 trafficking into endosomes as assessed by whole cell NTSR1 localization (**Fig 7K**), and surface NTSR1 localization (**Fig 7L**). In contrast, SBI-7347, a compound with improved NTSR1:GRK2 complex stability metric and increased GRK2 and β-arrestin potency stimulated increased NTSR1 internalization by bystander BRET (**Fig 7J**) and the formation of a comparable number of NTSR1-containing endosomes (**Fig 7K,L**). After 24 hours of treatment, relative to SBI-553, more receptor remained with SBI-9441 and less remained with SBI-7347 (**Fig 7M**). A modest receptor loss was observed with SBI-9441 after 24 hours, despite undetectable internalization within 2 hours, perhaps reflecting slow cumulative turnover driven by weak residual GRK2/β-arrestin activity or a shift in constitutive receptor recycling toward degradation. Across the ligand series, differences in compound GRK2 potency translated to differences in β-arrestin potency, β-arrestin-mediated changes in receptor localization and β-arrestin-mediated changes in receptor fate.

These examples highlight the predictive and explanatory value of the GPCR:GRK structure for the design of intracellular β-arrestin biased agonists.

## DISCUSSION

By showing that an intracellular small molecule can directly bridge a GPCR and its kinase, this work overturns the canonical model that β-arrestin engagement at GRK2/3-regulated receptors requires prior G protein activation. Classically, agonist-stimulated G protein activation liberates Gβγ subunits that recruit cytosolic GRK2/3 to the membrane via their C-terminal pleckstrin homology domains^5,27^, a dependency recently cited to argue that true β-arrestin bias is unattainable at GRK2/3-dependent receptors without residual G protein activity^6,7^. Our genetic, biochemical, and reconstituted-system results show instead that Gβγ tethering is a kinetic accelerant rather than an obligate prerequisite, whereas endogenous G proteins simultaneously compete with GRK2 for the cytoplasmic receptor cavity (explaining why G protein ablation slows neurotensin-driven recruitment yet accelerates SBI-553-driven recruitment to match neurotensin). Because active GPCRs allosterically activate GRKs through direct docking of the kinase N-terminal α-helix (αN) into the transmembrane core^37-39^, a latent G protein-independent pathway to GRK2 catalysis exists even for endogenous neurotensin, extending direct GRK2 engagement described at the D2 dopamine receptor^9^ to a Gq-preferring peptide GPCR and showing that a small molecule can selectively capture this route.

Phosphorylation, GRK-knockout, and signaling analyses pinpoint where this bias originates and which β-arrestin outputs operate independently of G proteins. Unlike receptors such as β2AR and ACKR3, where different GRK isoforms write distinct phosphorylation barcodes that steer arrestin conformation^7,40,41^, neurotensin and SBI-553 phosphorylate the same seven C-terminal Ser/Thr residues with identical distal-weighted hierarchy—paralleling hierarchical GRK2/3 phosphorylation at the μ-opioid receptor^42^ and Class B C-tail clusters that anchor stable β-arrestin complexes^43,44^. Thus, SBI-553’s bias resides in how GRK2 is engaged rather than in a distinct phospho-barcode. The absence of intracellular loop 3 phosphopeptides, seen in purified GRK5-phosphorylated NTSR1–β-arrestin1 complexes^23^, reflects either no change with ligand treatment or limited tryptic/TiO2 recovery. Consistent with systematic GRK-knockout profiling^6,7,24^, GRK2/3 act redundantly as primary drivers while GRK5/6 contribute additively; unlike AT1R, where Gq blockade shifts recruitment exclusively to GRK5/6^45^, SBI-553 contacts a conserved N-terminal leucine (L4) shared across GRKs 2–6, recruiting GRK2/3 without Gβγ while stabilizing GRK5/6 complexes. Downstream, G protein-dependent ERK1/2 activation versus G protein-independent endocytosis mirrors observations across Class A GPCRs at zero functional G^26^. Because NTSR1 is a Class B receptor whose C-terminal Ser/Thr clusters sustain endosomal β-arrestin retention and favor lysosomal sorting in many cell types^43,46^, G protein-independent β-arrestin recruitment suffices to drive internalization and degradation.

These findings invert the structural logic of biased-ligand design. Because arrestins act as coincidence detectors requiring both an active receptor core and GRK-installed phosphates^8,44^, GRKs serve as biochemical gatekeepers of arrestin signaling, prompting Gurevich to propose templating biased-ligand design on GPCR–GRK rather than GPCR–arrestin complexes^7^. Our large-scale docking and prospective analog design empirically validate that proposal and explain its structural basis: although SBI-553-bound NTSR1–β-arrestin1 adopts a loop-engaged arrestin pose^17^, β-arrestin makes no direct contact with the ligand, whereas the GRK2 αN helix packs directly against SBI-553 at L4^16^. Expanding molecular glues beyond E3 ubiquitin ligase redirection^47^, SBI-553 stabilizes an active receptor–kinase assembly in a shallow, non-canonical αN geometry. Because SBI-553 analogs occupy the same intracellular cavity from which they reprogram Gα subtype selectivity via contacts with the Gα α5 helix^25,31^, overlapping yet distinct GRK αN and Gα α5 footprints turn this pocket into a transducer-selectivity switchboard: substituent vectors can be independently dialed toward a GRK glue (C6 propyl in SBI-7347) or steric GRK bumper (C8 clash with GRK2 E5 in SBI-9441) against an invariant Gq-antagonist core. Alongside recent GRK2-biased β2-adrenergic agonists for metabolic disease^48^, this establishes GPCR–GRK coupling as a directly druggable axis.

Bidirectional control of GPCR–GRK stability enables three therapeutic paradigms^3^. First, it provides a blueprint for fully β-arrestin-biased ligands devoid of G protein activity. At NTSR1, β-arrestin-biased allosteric modulation suppresses addiction-related behaviors^15^ and produces non-opioid analgesia across acute and chronic pain models^14^ without orthosteric hypotension or hypothermia; tuning GRK2/β-arrestin potency on a fixed Gq-antagonist backbone now allows optimization of that therapeutic window and tests whether efficacy requires arrestin signaling or receptor downregulation. Second, GPCR–GRK glues offer small-molecule, autologous GPCR degraders. Whereas heterobifunctional PROTACs face permeability and E3-accessibility barriers for multi-pass membrane proteins^49,50^ and antibody-based LYTACs require exogenous shuttling receptors^51^, low-molecular-weight, CNS-penetrant GRK glues co-opt the receptor’s own desensitization pathway. In NTSR1-overexpressing breast, pancreatic, colorectal, and lung cancers, where autocrine neurotensin drives EGFR/HER transactivation, growth, and metastasis^52-56^, simultaneously silencing G protein signaling and depleting total receptor pools could overcome the reversible blockade and compensatory upregulation that limit conventional antagonists. Third, the opposite pole, intracellular GRK bumpers that exclude GRKs while preserving or biasing G protein coupling, predicts pharmacological receptor stabilizers to prevent phosphorylation- and endocytosis-driven tolerance at the μ-opioid receptor^57^ or improve chronic metabolic efficacy at the GLP-1 receptor^58-60^.

This strategy has broad reach across the GPCR superfamily. Structural studies of Class A receptors^61,62^ and Class B1 receptors engaged by the intracellular agonist PCO371^63,64^ show that the cytoplasmic transducer cavity is conserved yet chemically distinct, predicted to be druggable in ~89% of GPCRs while differing from the closest homolog in 94%^19^. This dual architecture supports both receptor-selective GRK glues or stabilizers and, potentially, pan-subfamily intracellular antagonists that sterically block transducer docking across related receptors^61,62^, provided selectivity liabilities are managed. By showing that small molecules at the cytoplasmic receptor core can directly glue or exclude GRKs independently of G proteins, this work reframes the intracellular pocket as a programmable control point not only for signaling bias, but also for receptor phosphorylation and surface lifetime, opening new avenues for rational drug design.

### Limitations of the study

Expanding this framework across receptors is currently constrained by structural coverage: because GPCR–GRK complexes are transient enzyme–substrate assemblies, near-atomic cryo-EM structures exist for only two pairs in the Protein Data Bank— rhodopsin–GRK1^38^ and NTSR1–GRK2^16^—alongside integrative crosslinking models of β2AR–GRK5^65^, and no receptor has been solved with multiple GRK isoforms^7^. In our modeling, standalone physics-based docking explained modest variance (~15%, doubling with C6 lipophilicity and pose-energy terms), reflecting unmodeled membrane partitioning, receptor dynamics, and kinetics. Mechanistically, it remains to be determined whether SBI-553 also allosterically stabilizes the NTSR1–β-arrestin1 complex^17^ beyond GRK2 gating, how GRK2/3 and GRK5/6 differ quantitatively upon single-isoform rescue, and whether intracellular GRK bumpers can protect receptors from orthosteric agonist-induced degradation in cells. Finally, validation at endogenous receptor and GRK stoichiometries in native tissues is needed, particularly to test whether protease-resistant GRK glues bypass endothelin-converting enzyme-1-mediated peptide clearance that permits NTSR1 recycling in colonocytes^66^ and whether GRK glues can degrade Class A GPCRs with active C-terminal recycling motifs^30,67^.

## MATERIAL AND METHODS

### Chemicals

All chemicals were obtained from MilliporeSigma (St. Louis, MO) unless otherwise noted. SBI-0654553 HCl (SBI-553) was synthesized by the Conrad Prebys Center for Chemical Genomics at Sanford Burnham Prebys Medical Discovery Institute (La Jolla, CA, USA). Coelenterazine h and coelenterazine 400a were obtained from Cayman Chemical. NT was maintained as a 2 mM stock in 80% glycerol. SBI-553 and SR142948A were maintained as 50 mM stocks in DMSO. SBI-553, SR142948A (Sigma, SML0015), and SR48692 (Sigma, SML0278) were maintained as 50 mM stocks in dimethyl sulfoxide (DMSO). SBI-553 analogs were synthesized using previously published methods^25,33^. Derivates were maintained as 50, 25 or 12.5 mM stocks in DMSO, as solubility permitted. When applicable, concentrations were calculated from the formula weight of the compound salts and adjusted for fractional anhydrous base weight.

### Recombinant DNA plasmids

The 3xHA-NTSR1 plasmid consists of N-terminal 3xHA-tagged wild-type human NTSR1 cloned into the pcDNA3.1+ vector (Invitrogen) at KpnI (5’) and XbaI (3’). This construct was purchased from the University of Missouri (cDNA Bank cDNA.org, CAT# NTSR10TN00). β-arrestin2-Venus denotes C-terminal Venus-tagged *mus* β-arrestin2 in the N1-mVenus vector (Addgene plasmid #54640) unless human is indicated. The human constructs is N-terminal mVenus β-arrestin2, as described^25^. Studies used either human NTSR1-Rluc8^25^ or human NTSR1-Rluc^15^. The GRK2 (human)-eYFP, GRK5 (*bos*)-eYFP, GRK6 (human)-eYFP plasmids consists of GRKs cloned into an pEYFP-C1 backbone and that contained the fluorescent protein YFP at the C-terminal position^9^. GRK2 (*bos*) K220R and V661 truncation GRK2 (*bos*)-eYFP have been described^9^. The GHSR-Rluc2 and D2R (short)-Rluc8 plasmids consists of N-terminally 3xHA-tagged human receptors and have been described^9,68^. GRK2-eYFP mutants (L4V. L4A, E5A, E5V, E5I, L8A, and L8V) were generated by mutagenesis using the Q5 Site-Directed Mutagenesis Kit from NEB (New England Biolabs, Ipswich, MA) using manufacturer recommendations.

### Cell lines

HEK293T/17 (Cat# CRL-11268, RRID:CVCL_1926) cells were obtained from the American Type Culture Collection (ATCC, Manassas, VA). Gq/11/12/13/s/olf-deficient HEK293 cells (Δ*GNAS*, Δ*GNAL*, Δ*GNAQ*, Δ*GNA11*, Δ*GNA12* and Δ*GNA13*, HEK293 clone 38)^26^, Gq/11-deficient HEK293 cells (Δ*GNAQ* and Δ*GNA11*)^69^, Gi-deficient HEK293 cells (Δ*GNAI1*, Δ*GNAI2*, Δ*GNAI3*, Δ*GNAO*, Δ*GNAZ*, Δ*GNAT1* and Δ*GNAT2*)^70^, β-arrestin 1/2-deficient HEK293 cells (Δ*ARRB1* and Δ*ARRB2*; also known as arrestin 2 and arrestin 3, respectively, HEK293 clone 4)^71^, and GPCR kinase (GRK)-deficient HEK293 cells (Δ*ADRBK1*, Δ*ADRBK2*, Δ*GRK5*, and Δ*GRK6*)^24^ have been previously described. All cell lines were cultured in Dulbecco’s modified Eagle medium (DMEM) with 10% fetal bovine serum (FBS) and 1x antibiotic antimycotic solution (100 IU−1 penicillin, 100 µg/mL streptomycin and 250 ng/ml amphotericin B; MilliporeSigma). Cells grew exponentially in an incubator at 37°C under 5% CO_2_ and were subcultured at ratios of 1:2-1:10 every 2 to 4 days using 0.05% trypsin-EDTA. HEK293T/17 cells were authenticated by the Duke University DNA Analysis Facility using Short Tandem Repeat (STR) DNA profiling and confirmed mycoplasma-free by the Duke University Cell Culture Facility (CCF).

### Ligand-induced phosphorylation by mass spectrometry

HEK293T cells (1 × 10^6^ cells/well) were transiently transfected with 4 µg GFP-tagged NTSR1 (NTSR1-GFP) and 8 µL Lipofectamine 2000 per well in 4 mL of fresh DMEM containing 10% FCS. Twenty-four hours post-transfection, cells were stimulated with ligand (100 nM NT, 10 µM SBI-553) in 1 mL media for 40 min, washed once with ice-cold HBSS, and lysed on ice in 200 µL ice-cold lysis buffer into pre-chilled tubes. Lysates were incubated on ice for 20 min with vortexing every 5 min and centrifuged at 21,000 rcf at 4°C for 10 min, after which supernatants were transferred to pre-chilled tubes and diluted with 300 µL cold wash buffer. For receptor capture, 15 µL of GFP-TRAP Magnetic Agarose beads (ChromoTek, Cat# gtma-20) per sample were washed three times in wash buffer, resuspended in cold wash buffer to 40 µL per sample, and incubated with the clarified lysates prior to on-resin processing. On-resin samples were washed three times with 50 mM ammonium bicarbonate, pH 8 buffer prior to resuspension in 70uL of 50 mM ammonium bicarbonate and 0.2% Rapigest (Waters). Samples were then reduced with 10 mM dithiolthreitol for 30 min at 70C and alkylated with 25 mM iodoacetamide for 30 min at room temperature. 500ng of sequencing grade trypsin (Promega) was then added and digestion was allowed to occur overnight at 37C. Peptide solution were acidified with 1% TFA, centrifuged to remove insoluble surfactant, and then lyophilized to dryness overnight. Peptides were then subjected to TiO2 enrichment using GL Biosciences TiO2 tips according to manufacturer recommended protocols. Phosphopeptide enriched samples were then resuspended in 12 uL of 10 mM citrate, 1% TFA, 2% acetonitrile and 12.5 fmol/uL pre-digested yeast alocohol dehydrogenase prior to LC-MS analysis. Samples were subjected to chromatographic separation on a Waters NanoAquity UPLC equipped with a 1.7 µm HSS T3 C_18_ 75 µm I.D. X 250 mm reversed-phase column. The mobile phase consisted of (A) 0.1% formic acid in water and (B) 0.1% formic acid in acetonitrile. Following a 3 µL injection, peptides were trapped for 3 min on a 5 µm Symmetry C_18_ 180 µm I.D. X 20 mm column at 5 µl/min in 99.9% A. The analytical column was then switched in-line and a linear elution gradient of 5% B to 40% B was performed over 60 min at 400 nL/min. The analytical column was connected to a fused silica PicoTip emitter (New Objective, Cambridge, MA) with a 10 µm tip orifice and coupled to a Fusion Lumos mass spectrometer (Thermo) through an electrospray interface operating in a data-dependent mode of acquisition. The instrument was set to acquire a precursor MS scan from *m/z* 375-1500 at R=120,000 (target AGC 2e5, max IT 50 ms) with MS/MS spectra acquired in the ion trap (target AGC 5e3, max IT 100 ms). For all experiments, HCD energy settings were 30v and a 20 s dynamic exclusion was employed for previously fragmented precursor ions. Raw LC-MS/MS data files were processed in Proteome Discoverer (Thermo Scientific) and then submitted to independent Mascot searches (Matrix Science) against a SwissProt (*Homo sapien* taxonomy) containing both forward and reverse entries of each protein. All search results were thresholded at 1% peptide false discovery rate. Search tolerances were 5 ppm for precursor ions and 0.8 Da for product ions using trypsin specificity with up to two missed cleavages. Carbamidomethylation (+57.0214 Da on C) was set as a fixed modification, whereas oxidation (+15.9949 Da on M), deamidation (+0.98 Da on NQ) and phosphorylation (+79.9984 on STY) were considered dynamic mass modifications. Localization was accomplished using the AScore algorithem and set to 75% localization confidence. All searched spectra were then imported into Skyline (Univ of Washington, MacCoss Lab) for MS1 based targeted extraction of modified peptides. Following manual verification of peak integration boundaries, MS1 area under the curve data were exported for additional analysis. Normalized, imputed phosphopeptide intensities were log_2_-transformed, and each treatment was compared with vehicle using two-sided, unpaired Welch’s t-tests. Phosphopeptide analyses were intended to identify candidate treatment-associated changes for subsequent validation. Effect sizes and nominal two-sided Welch’s t-test p-values <0.05 were used for candidate prioritization, without requiring a multiplicity-adjusted significance threshold. The data are available in MassIVE (www.massive.ucsd.edu) under the identifier MSV000099785.

### β-arrestin recruitment assessed by BRET1

Recruitment of Venus-tagged β-arrestin2 to Renilla luciferase (Rluc)-tagged NTSR1, Rluc-tagged GHSR, and Rluc-tagged D2R was assessed in HEK293 and HEK293T cells using a bioluminescence resonance energy transfer 1 (BRET) assay, as described^15^. On day 1, HEK293T cells were plated in 6-well plates (750,000/well) in growth media. On day 2, cells were transiently transfected with either NTSR1-Rluc8 (100 ng/well), GHSR-Rluc2 (100 ng/well), or D2R-Rluc8 (400 ng/well) and Venus-tagged β-arrestin2 (1.5 µg/well), using a standard calcium phosphate transfection protocol. For experiments involving pertussis toxin (PTX) treatment, PTX was added on day 2 at 300 ng/mL and incubated overnight. On day 3, cells were plated onto poly-D-lysine-coated, clear bottom, white-walled 96-well plates (40,000 cells/well) in Opti-MEM containing 2% FBS and 1x antibiotic antimycotic solution. On day 4, cells were incubated in 70 or 80 µl/well Hanks’ Balanced Salt solution (HBSS) containing calcium and magnesium and 20 mM HEPES for 5-6 hr prior to treatment. Treatments were freshly prepared in HBSS from 50 mM DMSO (SBI-553, SR142948A, SBI analogs), 2 mM 80% glycercol (NTS) stocks, 10 mM DMSO (L585, quinpirole). A white vinyl sticker was placed on the bottom of the plate. 10 µl of 10x SBI-553, SR142948A or vehicle pretreatments were added 10 min prior to reading. 10 µl/well of a 10x concentration of coelenterazine h (final concentration ~4.7 µM; Cayman Chemical Co., Ann Arbor, MI, USA) was added 5 min prior to reading. 10 µl of 10x NTS, SBI-553, or vehicle treatments were added, and plates were read with a Berthold Mithras LB 940 plate reader (Bad Wildbad, Germany) set at 35°C 5, 10, 15, and 30 min post treatment. The NET BRET ratio was calculated by subtracting the stimulated Venus/Rluc ratios from vehicle Venus/Rluc ratios at every time point. The maximum NET BRET ratio over the time course was averaged within treatments and combined between experiments. Data are presented as Mean NET BRET ratio ± SEM.

### Ligand-induced NTSR1 phosphorylation assessed by Western blotting

Phosphorylation of GFP-tagged NTSR1 was assessed in ΔGRK2/3/5/6 and their parental HEK293 cells using a GFP-Trap pull-down assay followed by Western blotting, as described^15^. On day 1, ΔGRK2/3/5/6 and their parental HEK293 cells were plated in 10-centimeter dishes (8 million/dish) in growth media. On day 2, cells were transiently transfected with GFP-tagged NTSR1 (15 µg/dish) using a standard lipofectamine transfection protocol. On day 3, cells were serum starved overnight in 9.5 mL/dish OptiMEM (MEM + Glutamax + HEPES). On day 4, cells were stimulated with 100 nM NT, 10 µM SBI-553, or vehicle (HBSS + 5% cyclodextrin) for 40 minutes. Following treatment, cells were washed with 1 mL ice-cold HBSS, lysed with 200 µL of ice-cold lysis buffer (1% Anatrace detergent (Dodecyl maltoside (D310) and cholesteryl hemisuccinate (CH210) solution, Anatrace, Maumee, OH, USA) in TBS with protease (Ref# 11836170001) and phosphatase (Ref# 78420) inhibitors, and collected using a cell scraper and pipet into pre-chilled tubes. Cells were incubated for 20 min on ice with vortexing every 5 minutes, and extracts were centrifuged at 21,000 rcf at 4°C for 10 min. The bead-containing tubes were placed in a magnetic tube holder and supernatants were transferred to pre-chilled tubes and resuspended in wash buffer. 25 µL of GFP-TRAP Magnetic Agarose beads (ChromoTek, Munich, Germany, Cat# gtma-20) per sample were washed 3x in wash buffer and re-suspended in cold wash buffer. 40 µL of this bead resuspension was added per sample and rotated overnight at 4°C. Beads were washed and protein was eluted with 80 µL elution buffer (10 µL anatrace detergent stock + 100 µL BME + 890 µL 2X NuPAGE LDS Sample Buffer), heated at 95°C for 5 min. Cell protein samples (10 µL) were resolved on 10% SDS–polyacrylamide gels (NuPAGE, Bis-Tris; Thermo Fisher Scientific) and transferred to nitrocellulose membranes (0.45 μm pore size; Thermo Fisher Scientific). The membrane was rinsed with Tris-buffered saline (TBS; Li-Cor Biosciences) and then stained with Ponceau S solution (Sigma-Aldrich, 6226-79-5) to visualize protein loading. Membranes were rinsed three times with 50% TBS containing 0.1% Tween-20 (v/v; TBST) and incubated in Odyssey Blocking Buffer for one hour at room temperature. Blocked membranes were incubated overnight at 4 °C with mouse anti-Phospho-Threonine (Cell Signaling Technology, 9386, RRID: AB_331239) and rabbit anti-HA (Cell Signaling Technology, 3724, RRID: AB_1549585) in 50% blocking buffer and 50% TBST at a 1:3,000 dilution. Membranes were washed with TBST before and after incubation with infrared secondary antibodies Alexa Fluor donkey anti-mouse 800 (LICOR, 92632212, RRID: AB_621847) and Alexa Fluor goat anti-rabbit 680 (Invitrogen, A-21109, RRID: AB_2535758) at a 1:5,000 dilution for one hour at room temperature. Membranes were imaged on a LI-COR Biosciences Odyssey imaging system.

### GRK2 recruitment assessed by BRET1

Recruitment of eYFP-tagged GRK2 to Rluc-tagged NTSR1 was assessed in HEK293T cells using a BRET assay. On day 1, HEK293(T) cells were plated in 6-well plates (750,000/well) in growth media. On day 2, cells were transiently transfected with Rluc-tagged NTSR1 (100 ng/well) and eYFP-tagged GRK2 (500 ng/well), using a standard calcium phosphate transfection protocol. On day 3, cells were plated onto poly-D-lysine-coated, clear bottom, white-walled 96-well plates (40,000 cells/well) in Opti-MEM containing 2% FBS and 1x antibiotic antimycotic solution. On day 4, cells were incubated in 70 or 80 µl/well Hanks’ Balanced Salt solution (HBSS) containing calcium and magnesium and 20 mM HEPES for 5-6 hr prior to treatment. Treatments were freshly prepared in HBSS from 50 mM DMSO (SBI-553, SR142948A, SR48692, SBI analogs) or 2 mM 80% glycerol (NT) stocks. A white vinyl sticker was placed on the bottom of the plate. 10 µl of 10x NT, SBI-553, SR142948A, SR48692 or vehicle pretreatments were added 10 min prior to reading. 10 µl/well of a 10x concentration of coelenterazine h (final concentration ~4.7 µM; Cayman Chemical Co., Ann Arbor, MI, USA) was added 5 min prior to reading. 10 µl of 10x NT, SBI-553, or vehicle treatments were added, and plates were read with a Berthold Mithras LB 940 plate reader (Bad Wildbad, Germany) set at 35°C 5, 10, 15, and 30 min post treatment. The NET BRET ratio was calculated by subtracting the stimulated eYFP/Rluc ratios from vehicle eYFP/Rluc ratios at every time point. The maximum NET BRET ratio over the time course was averaged within treatments and combined between experiments. Data are presented as Mean NET BRET ratio ± SEM.

### Expression and purification of NTSR1 variants

Thermostable rat NTSR1 (NTSR1) in the pDS170 vector^72^ was expressed in E. coli Rosetta cells. This thermostable construct contained a His-MBP (maltose binding protein) and His-GFP (green fluorescent protein) on either side of the rat NTSR1 sequence, with a 3C cleavage site in between NTSR1 and each tag. The rat NTSR1 sequence contained thermostabilizing mutations, including C273S, C391S, and C393S. Colonies from a freshly transformed plate were used to inoculate a 50 ml starter culture of Luria broth (LB) supplemented with 100 µg/mL carbenicillin, which was shaken overnight at 37°C at 250 rpm. The starter culture was diluted 1:100 into 1L cultures of terrific broth (TB) containing 100 µg/mL carbenicillin and was shaken at 37ºC until OD600 reached ~0.5. The temperature was reduced to 16ºC, cultures were induced with 250 µM IPTG, and shaking continued at 16ºC for 40-45 hours. Cells were harvested by centrifugation at 4,000 x g for 10 minutes at 4°C and stored at −80°C until use. Cell pellets from 1 L of culture were thawed and resuspended in 50 ml of lysis buffer containing 20 mM HEPES (pH 8.0), 400mM NaCl, 0.25 mM phenylmethylsulfonyl fluoride (PMSF), leupeptin, and lima bean trypsin protease inhibitor. The suspension was homogenized with a Dounce homogenizer and lysed by passing through an LM20 Digital Microfluidizer Processor. The lysate was then adjusted to 100 ml and the final concentration of 10% (v/v) glycerol, 0.5% (w/v) n-dodecyl-β-d-maltoside (DDM), 0.5% (w/v) 3-[(3-Cholamidopropyl)dimethylammonio]-1-propanesulfonate (CHAPS), and 0.05% cholesteryl hemisuccinate (CHS) to solubilize the receptor, and stirred at 4°C for >2 hours. Insoluble material was removed by centrifugation at 30,000 x g for 30 minutes at 4ºC. The supernatant was incubated with 3 mL of a 50% slurry of Ni-NTA resin (Thermo Fisher Scientific) at 4ºC overnight. The resin was centrifuged at 201 x g for 3 minutes, the supernatant was removed and the resin was packed into a 5 mL column. The column was washed with 30 column volumes (CV) of 20 mM HEPES (pH 8.0), 400 mM NaCl, 10% glycerol, 0.5% DDM, 0.5% ChAPS, and 0.05% CHS, followed by a second 30 CV wash with 20 mM HEPES (pH 8), 80 mM NaCl, 10% glycerol, 0.01% (w/v) lauryl maltose neopentyl glycol (LMNG), 0.001% CHS, 1 µM neurotensin (NTS), and 80 mM imidazole. NTSR1 was then eluted with 20 mM HEPES (pH 8), 80 mM NaCl, 10% glycerol, 0.01% LMNG, 0.001% CHS, 1 µM NTS8-13, and 300 mM imidazole. The elution was centrifuged at 3220 x g for 10 minutes to remove insoluble material. The supernatant was diluted 2-fold with buffer A containing 20 mM HEPES (pH 8.0), 10% glycerol, 0.01% LMNG, 0.001% CHS, 1 µM NTS8-13 and loaded onto a 5mL Q column (Cytiva) equilibrated with buffer A using an AKTA pure (Cytiva). The column was washed with 2 CV of buffer A and eluted over 10 CV with a 0-35% linear gradient of Buffer B containing 20 mM HEPES (pH 8), 1M NaCl, 10% glycerol, 0.01% LMNG, 0.001% CHS, 1 µM NTS8-13. Fractions containing NTSR1, identified by SDS-PAGE with Coomassie staining, were pooled, and protein concentration was determined from the absorbance at 280 nm using the calculated molar extinction coefficient (145,450 M^−1^cm^−1^) and molecular weight (119.4 kDa) of the fusion protein. NTS8-13 was added to an equimolar concentration relative to the receptor, and ~3 µM 3C protease was added to cleave the His-MBP and His-GFP tags. The reaction was incubated overnight at 4ºC. Following overnight incubation, complete cleavage was confirmed by SDS-PAGE and the reaction mixture was passed over 2 mL of Ni-NTA resin equilibrated with buffer C containing 20 mM HEPES (pH 8), 100 mM NaCl, 5% glycerol, 0.01% LMNG, 0.001% CHS, 1 µM NTS8-13, and 20 mM imidazole at 4ºC to remove His-MBP and His-GFP tags. Unbound NTSR1 was recovered in the flow-through, and the resin was washed with 10 mL of buffer C. The flow-through and wash fractions were combined and concentrated using a 100 kDa cut-off spin concentrator (Millipore) to approximately 30 µM. The protein concentration was determined from the absorbance at 280 nm using the calculated molar extinction coefficient (58,580 M-1cm-1) and molecular weight (44.1 kDa) of the cleaved receptor. The sample was aliquoted and stored at −80ºC.

### Ligand-induced purified NTSR1 phosphorylation by GRK2 in vitro

For the comparison of SBI analogs, SBI-553, SBI-7347, and SBI-9441 were prepared as 100 µM stocks in 33% DMSO with 3.3% cyclodextrin. Phosphorylation reactions contained 1.5 µM NTSR1, 1 µM GRK2, 10 µM SBI analog (SBI-553, SBI-7347, or SBI-9441), and 200 µM ATP in buffer containing 20 mM HEPES (pH 8.0), 10 mM MgCl2, 0.01% LMNG, and 0.001% CHS. The final concentration of DMSO in each phosphorylation reaction was ~3.3%. For the phosphorylation reaction comparing NTS and SBI-553, the SBI-553 was dissolved only in DMSO as a 10mM stock, and the concentration of ligand was 100 µM NTS or SBI-553. All components except ATP were combined and incubated at room temperature for 10 minutes. The reaction was initiated by addition of ATP, and 10 µl aliquots were taken at each time point and quenched with 5 µl 4x SDS sample loading buffer (Bio-Rad).10 µl of each quenched sample was resolved on an SDS-PAGE gel and stained with InstantBlue® Coomassie Protein Stain (Abcam). Band intensities were quantified in using Image Lab software (BioRad) and percent phosphorylation was calculated as the intensity of the upward-shifted phosphoreceptor band divided by the summed intensities of the shifted and unshifted bands. Reactions were performed three times, and data are reported as mean ± standard error of the mean (SEM).

### Molecular dynamics simulations

Molecular dynamics simulations with NTSR1 and GRK2 were done with Desmond using the Schrödinger Suite (v.2026-2). Standard protein preparation of PDB:8JPB^16^ was completed and NTSR1, NT, GRK2 and staurosporin were retained. The dynamics setup included explicit water, a manually placed 1-palmitoyl-2-oleoyl-sn-glycero-3-phosphocholine (POPC) membrane, and 0.15 N NaCl. Three discrete 500 ns simulations were performed using the NPɣT ensemble, OPLS5 force field and TIP3P water model (300 K). Equilibration used a 100-ps NVT ensemble simulation with Brownian dynamics at 10 K, a 12-ps NVT ensemble simulation with a Langevin thermostat at 10 K, two constrained 12-ps NPT simulations using a Langevin thermostat and barostat at 1 atm at 10 K then 300 K, and a 24-ps NPɣT equilibration using a Langevin thermostat and barostat at 300 K and 1 atm. Membrane relaxation used a 1-ps Nose–Hoover chain thermostat and a 2-ps Martyna–Tobias–Klein barostat. Root mean square deviation (RMSD) was measured for the Cα carbons.

### Western blot analysis for pERK and total ERK in HEK293T

pERK/ERK expression were detected by Western blot. On day 1, HEK293T, Gq/11/12/13/s/olf-null HEK293 and their parental cells were plated at 750,000 cells per well onto 6-well plates. On day 2, cells were transfected with 3 ug/well of 3XHA-NTSR1(h) using a standard calcium phosphate transfection protocol. On day 3, media on cells was changed to serum free OptiMEM. On day 4, cells were treated with 100 nM NT or 10 µM SBI-553 at times 0, 5, 10, 20, 40 and 60 minutes, and then were collected using cold lysis buffer [containing protease and phosphatase inhibitors, 1% Anatrace detergent, and TBS] and cell scrapers to remove all cells. Cell protein samples were prepared in 4X NuPAGE LDS sample buffer (Invitrogen Cat#NP0007) containing 10% β-mercaptoethanol (Cat#444203)] and resolved on NuPAGE 10% Bis-Tris Gel (Thermo Fisher Cat#NP0303BOX) via Western Blot, then transferred to nitrocellulose membranes (0.45 μm pore size; Thermo Fisher Scientific). Membrane was rinsed with TBS (Li-Cor Biosciences, Lincoln, NE) and then stained with Ponceau S solution (Sigma-Aldrich, #6226-79-5) to visualize protein loading. Membranes were rinsed three times with 50% tris-buffered saline containing 0.1% Tween-20 (vol/vol; TBST) and incubated in Odyssey Blocking Buffer for 1 hr at room temperature. Blocked membranes were incubated overnight at 4°C with 1:1000 Mouse anti-p44/42 MAPK (Erk1/2) (Cell Signaling Technology, #9107S, RRID:AB_10695739) and 1:1,000 Rabbit anti-Phospho-p44/42 MAPK (pERK1/2) (Cell Signaling #4370S, RRID:AB_2315112) monoclonal antibodies in 50% blocking buffer and 50% TBS-T. Membranes were washed with TBST prior to and following incubation with infrared secondary antibodies Alexa Fluor® goat anti-rabbit 680 (Invitrogen, #A-21109, RRID:AB_2535758) and IRDye® Donkey anti-Mouse 800CW (Li-Cor Biosciences, #926-32212, RRID:AB_2814912) for 1 hr at room temperature. Membranes were imaged on a LI-COR Biosciences Odyssey imaging system.

### NTSR1 ligand-induced internalization as assessed by bystander BRET

NTSR1-Rluc8 internalization was assessed following stimulation with NT or SBI-553 in either parental, β-arrestin1/2 CRISPR/Cas9 double knockout Δβ-arrestin1/2, or GRK-null CRISPR/Cas9 ΔGRK2/3/5/6 HEK293 cells transiently expressing NTSR1-Rluc8 and Venus-CAAX. On Day 1, cells (750,000/well) were plated on 6-well plates in growth media. On Day 2, parental cells were transfected with 200 ng/well of NTSR1(h)-Rluc8, 1 µg/well of Venus-CAAX, and 1.8 µg/well of pcDNA3.1zeo (-), Δβ-arrestin1/2 cells were transfected with 200 ng/well of NTSR1(h)-Rluc8, 1 µg/well of Venus-CAAX, and either 1.8 µg/well of pcDNA3.1zeo (-) or 500ng of β-arrestin1, 500ng of β-arrestin2, and 0.8 µg/well of pcDNA3.1zeo, and ΔGRK2/3/5/6 cells were transfected with 200 ng/well of NTSR1(h)-Rluc8, 1 µg/well of Venus-CAAX, and either 1.8 µg/well of pcDNA3.1zeo (-) or 500ng of GRK2-FLG, and 1.3 µg/well of pcDNA3.1zeo using a standard calcium phosphate transfection protocol. On Day 3, cells (40,000/well) were plated onto poly-D-lysine-coated, clear bottom, white-walled 96-well plates in Opti-MEM containing 2% FBS and 1x antibiotic antimycotic solution. On day 4, cells were incubated in 80 μl/well Hanks’ Balanced Salt solution (HBSS) containing calcium and magnesium and 20 mM HEPES for 3-4 hr prior to treatment. NT treatments were prepared on HBSS from concentrated stocks. SBI-553 treatments were prepared in 5% cyclodextrin from concentrated stocks. 10 μl of 10x NT or SBI-553 treatments were added 35 min or 3.5 hrs prior to reading respectively. Plates were kept in a plate warmer set to 35 °C during incubations with ligands. 10 μl/well of a 10x concentration of coelenterazine h (final concentration ~4.7 μM; Cayman Chemical Co., Ann Arbor, MI, USA) was added 5 min prior to reading. A white vinyl sticker was placed on the bottom of the plate. Plates were read with a CLARIOstar Plus plate reader (BMG Labtec) at 35°C 45, 50, 55, 60, 65, and 70 min post treatment. The delta BRET ratio was calculated by subtracting the stimulated Venus/Rluc ratios from vehicle Venus/Rluc ratios at every time point. The data points were all collected in duplicate. The maximum delta BRET ratio over the time course was averaged within replicates. Data are presented as mean delta BRET ± SEM. N=3.

### Ligand-induced NTSR1 degradation by Western blotting

G protein coupled receptor degradation was measured as previously described^73^ with modification. On day 1, HEK293 cells were plates in 10 cm dishes (4 × 10^6^ cells per dish) in growth medium. On day 2, cells were transiently transfected with 3xHA-tagged NTSR1 (1 ug per dish) and empty vector pcDNA (9 ug per dish) using a standard calcium phosphate transfection protocol. On day 3, cells were plated onto 6 well dishes (750,000 cells per well) and allowed to grow for 24 hours. On day 4, cells were once with HBSS and serum starved for 3 hours at 37 °C. Cells were then incubated with Actinomyocin-D (1µg/mL) for 15 mins, followed by treatment with ligand (100nM NT, 10µM SBI-553, 10µM SBI-7347, and 10µM SBI-9441) for 24 hours. The next day, cells were washed once with 500 μl PBS and collected in 300 μl of 2× sample buffer. Samples were analyzed by 10% SDS-PAGE and immunoblotting with antibodies against the HA-tag for HA-NTSR1, and GAPDH for loading control. Receptor degradation was determined by densitometric analysis of immunoblots from multiple experiments. Degradation was calculated as the percentage receptor degraded in ligand-treated cells compared with vehicle.

### GRK homology modeling and MM/GBSA binding-energy calculations

***Homology modeling.*** NTSR1–SBI-553 complexes with GRK3–6 were modeled using the NTSR1–SBI-553–GRK2 cryo-EM structure (PDB ID: 8JPB) as the template. GRK3, GRK4, GRK5, and GRK6 sequences (UniProt IDs: P35626, P32298, P34947, and P43250, respectively) were threaded onto the template-covered GRK2 backbone corresponding to residues 2–511; the models therefore represented GRK fragments rather than full-length kinases. NTSR1 residues 51–378 and SBI-553 were retained at their template coordinates during model construction. Side chains were rebuilt using the PyMOL mutagenesis wizard, with alanine and glycine substitutions introduced by direct atom editing. The αN region, corresponding to GRK2 positions 2–30, was aligned to preserve the conserved leucine position. GRK2/3 were modeled without the initiator methionine, whereas GRK4–6 retained Met1, placing their Leu3 at the GRK2 Leu4 position. Misregistered controls used the opposite one-residue alignment: a shifted register for GRK3 and a gap-free register for GRK4–6. The remaining GRK sequence was mapped by global pairwise alignment using BLOSUM62. ***Restrained simulations and energy calculations***. Complexes were parameterized using ff14SB for proteins and GAFF2 with AM1-BCC charges for SBI-553 in AmberTools tleap. Simulations were performed in OpenMM 8.6 using GBn2 implicit solvent, mbondi3 radii, 0.15 M salt, and a 1.5-nm nonbonded cutoff. Following staged restrained minimization, each model underwent 5 ps equilibration and 20 ps production at 300 K using a Langevin middle integrator and a 2-fs timestep. Positional restraints were applied to Cα atoms and SBI-553 heavy atoms with force constants of 100 and 1,000 kJ mol^−1^ nm^−2^, respectively. Four independently seeded trajectories were generated per model, with 20 production frames collected at 1-ps intervals. Single-trajectory MM/GBSA binding energies were calculated by subtracting the energies of the receptor–SBI-553 component and GRK component from the complex energy and averaging across frames. Relative binding energies were obtained by subtracting the GRK2-reference mean from each model mean. Positive values indicate less favorable association. Approximate 95% confidence intervals were calculated across trajectory means using Student’s t distribution with three degrees of freedom and propagating model and GRK2-reference standard errors. Intervals were not adjusted for multiple comparisons.

### Molecular docking and statistical analysis

Docking models were derived from the NTSR1–GRK2 (PDB ID: 8JPB) structure and NTSR1–β-arrestin1 (PDB ID: 8ZYT) structure, chosen for the proximity of its GPCR-interaction loop to SBI-553. ***For AutoDock Vina***, the receptor, bound neurotensin(8–13), and respective intracellular partner were retained; other chains, waters, and nonprotein components were removed before docking. Missing side-chain atoms were completed using PDBFixer 1.12.0, without reconstructing missing residues or backbone segments. Observed coordinates were preserved except for pocket-based rigid-body alignment, a predefined GRK2 E5 rotamer, and local adjustments of newly built side chains to resolve clashes. We generated an optimized GRK2 complex model with a E5 rotamer directed away from the compound to prevent overweighting of an electrostatic interaction that does not occur for the parent compound. The receptor-only Vina control was generated by deleting GRK2 without otherwise changing the retained coordinates, charges, or atom types, thereby preserving the GRK2-bound receptor conformation. Rigid receptor PDBQT files were generated using Meeko 0.8.0 with Gasteiger charges. Structure-audited ligand PDBQT files were reused where available. Remaining ligands were prepared using RDKit 2025.03.5 ETKDGv3 embedding, MMFF94 or UFF optimization, and Meeko, with molecular identity, formal charge, and specified stereochemistry checked against source structures. Ligand inputs were fixed across models and seeds. AutoDock Vina 1.2.5 docking used a common 25 × 25 × 25 Å search box centered at (135.27, 137.36, 139.10) Å, exhaustiveness 64, and five random seeds (42, 1, 7, 123, and 2026).

***For Glide***, docking was performed with the Schrödinger Suite, Release 2026-2. Each ligand was prepared with LigPrep/Epik, with desalting enabled, generating tautomers and protonation states (pH 7.0 ± 2.0) and enumerating stereoisomers at undefined stereocenters. Epik state penalties were added to the docking scores. 585 compounds with dose-response data from our earlier SAR campaign^33^ [US 9,868,707 B2, US 10,118,902 B2, US 11,261,164 B2] were selected, along with a smaller, hand-picked set of 110 compounds chosen for potency and structural diversity. Three protein models containing NTSR1, neurotensin, and SBI-553 were built for docking: one with NTSR1, NT, and SBI-553 only; one with GRK2 and staurosporine added; and one with β-arrestin added. The NTSR1-only and NTSR1–GRK2 models were derived from PDB:8JPB, and the β-arrestin model from PDB:8ZYT, chosen for the proximity of its GPCR-interaction loop to SBI-553. Structures were prepared in the Structure Preparation module with the OPLS4 force field, and missing side chains were added with the Prime Side Chain Prediction module. SBI-553 was removed and its centroid defined the grid center, with 10 × 10 × 10 Å inner boxes and automatically generated cubic outer boxes of 26.46 Å per side for the 8JPB-derived structures and 25.13 Å per side for the 8ZYT-derived structure. Docking was run in SP mode with flexible ligand sampling; Glide retained the top 10 poses for minimization with OPLS4, and the three lowest docking scores were recorded.

***To create a composite score***, for each compound–model pair, the minimum finite Glide docking score and the mean rank-1 Vina score across all five seeds were used; incomplete results were not imputed. Glide Emodel was taken from the same pose selected by minimum docking score. Glide and Vina scores were independently ranked from lowest to highest, using average ranks for ties, and converted to favorable percentiles on a zero-to-one scale, with higher percentiles indicating more favorable docking. The composite score was the equally weighted mean of these percentiles; weights were not fitted to experimental activity. Ranking references comprised 94 compounds for the three-model and multivariable BRET analyses and 433 compounds for the BRET–imaging comparison. ROC analyses included all 94 BRET compounds, with positives defined by strict pEC50 thresholds of >4, >5, >5.5, >5.75, or >6. Threshold-comparison AUC estimates were bootstrap means with pointwise 95% percentile confidence intervals from 10,000 class-stratified resamples, shared across models within each threshold (seed 42). Potency associations were assessed using Pearson and Spearman correlations and intercept-containing ordinary least-squares regression in 71 BRET compounds with pEC50 >4 and 253 imaging compounds above the curated pEC50 4.69 floor with complete scores. Slope p-values were two-sided t-tests against zero, without multiple-testing correction. The multivariable BRET model included composite score, Glide Emodel, and a historical scaffold-specific fragment descriptor (“C6 cLogP”), calculated by summing RDKit MolLogP values for substituent fragments on a selected fused ring. Scaffold-specific manual assignments and stored three-decimal values were retained. This descriptor was not whole-molecule cLogP. Training fit was summarized by adjusted R^2^. Predictive performance was assessed by leave-one-compound-out cross-validation, excluding each compound in turn, refitting the model to the remaining compounds, and predicting the excluded compound’s pEC_50_. Docking-percentile references remained fixed across folds. Predictive q^2^ quantified the proportional reduction in squared prediction error relative to using the overall observed mean pEC_50_ as the reference prediction. Analyses used Python 3.11.13, SciPy 1.15.0, scikit-learn 1.7.1, and statsmodels 0.14.6.

### Gq activation by TRUPATH

TRUPATH methods have been previously described^25,74^. For visualization purposes, we plotted transformed (−Δ net BRET) data, such that G protein activation produces upward sloping curves. On day 1, HEK293T cells were plated in 6-well plates (750,000 per well) in DMEM containing 10% FBS and 1% 1× antibiotic antimycotic solution. On day 2, cells were transiently transfected with 200 ng/well 3xHA-NTSR1, 100 ng/well Gβ3, 100 ng/well GFP2-tagged Gγ9, 100ng/well Gαq, and 2.5 µg of empty pcDNA3. using a standard calcium phosphate transfection protocol. On day 3, cells were plated (25,000 cells per well) onto poly-d-lysine (PDK)-coated (100 ng ml^−1^), clear-bottom, white-walled 96-well plates in Opti-MEM containing 2% FBS and 1% 1× antibiotic antimycotic solution. On day 4, cells were incubated in 70 µl per well Hanks’ balanced salt solution (HBSS) containing calcium and magnesium and 20 mM HEPES for five to six hours before treatment. The 10x NT were freshly prepared in HBSS from 2 mM 80% glycerol stocks, and 10× SBI-compounds was freshly prepared in 30% 2-hydroxylpropyl-β-cyclodextrin (HP-β-CD, Tokyo Chemical Industry) from a 50mM DMSO stock. A white vinyl sticker was placed on the bottom of the plate. For room-temperature studies, plates were allowed to cool for 10 min until they reached approximately 25 °C. Ten µl of 10× SBI-553 or SBI-553 derivative pretreatments were added during the 10-min cooling period, a total of 20 min before reading. 10 µl of 10× NT were added 10 min before reading. Ten µl per well of a 10× concentration of coelenterazine 400a (final concentration around 7.5 µM, Cayman Chemical) was added 5 min before reading. After treatment with coelenterazine 400a, plates were protected from light. Plates were read with a Tecan SparkCyto Microplate reader at room temperature (25 °C) in ambient air every 5 min for 20 min. BRET2 ratios were computed as the ratio of GFP2 emission to Rluc8 emission. The Δ net BRET ratio was calculated by subtracting the stimulated GFP2/Rluc8 ratios from control GFP2/Rluc8 ratios for each read. The minimum Δ net BRET ratio over time was averaged within treatments and combined between experiments. Data are presented as negative mean Δ net BRET ratio ± s.e.m. from at least three independent experiments

### Mini-Gq recruitment assay

The recruitment of Venus-tagged mini-Gq to Rluc8-tagged NTSR1 was assessed by BRET, as described^25,75^. On day 1, HEK293T cells were plated in 6-well plates (750,000 per well) in growth medium. On day 2, cells were transiently transfected with 100 ng/well Rluc8-tagged NTSR1, 250 ng/well Venus-tagged mini-G and 2.65 ug/well of pcDNA3.1 using a standard calcium phosphate transfection protocol. On day 3, cells were plated onto PDK-coated (100 ng ml^−1^), clear-bottom, white-walled 96-well plates (40,000 cells per well) in Opti-MEM containing 2% FBS and 1× antibiotic antimycotic solution. On day 4, cells were incubated in 70 µl per well HBSS containing calcium and magnesium and 20 mM HEPES for five hours before treatment. Cells were pretreated with 10 µl of 10× concentrations of SBI compounds prepared in 5% cyclodextrin 20 min before reading. Cells were then treated with vehicle (HBSS) or 100 nM NT 10 min before reading. Finally, cells were treated with 10 µl per well of a 10× concentration of coelenterazine *h* (final concentration 4.7 µM) 5 min before reading. Plates were read on a CLARIOstar Plus microplate reader set at 25 °C at 5, 10, 15 and 30 min after treatment. Mini-G protein recruitment was calculated by subtracting the stimulated Venus/Rluc8 ratios from control Venus/Rluc8 ratios for each read (Δ net BRET).

### NTSR1 ligand-induced internalization as assessed by bystander BRET with SBI-9441 and SBI-7347

NTSR1-Rluc8 internalization was assessed following stimulation with SBI derivatives in HEK293 cells. On Day 1, cells (750,000/well) were plated on 6-well plates in growth media. On Day 2, HEK293 T cells were transfected with 200 ng/well of NTSR1(h)-RLuc8 and1 µg/well of Venus-CAAX and 1.8 µg/well of pcDNA3.1zeo (-)using a standard calcium phosphate transfection protocol. On Day 3, cells (40,000/well) were plated onto poly-D-lysine-coated, clear bottom, white-walled 96-well plates in Opti-MEM containing 2% FBS and 1x antibiotic antimycotic solution. On day 4, cells were incubated in 80 μl/well Hanks’ Balanced Salt solution (HBSS) containing calcium and magnesium and 20 mM HEPES for 3-4 hr prior to treatment. SBI-derivative treatments were prepared in 5% cyclodextrin from concentrated stocks. 10 μl/well of a 10x concentration of coelenterazine h (final concentration ~4.7 μM; Cayman Chemical Co., Ann Arbor, MI, USA) was added 5 min prior to reading. 10 μl of SBI-derivatives treatments were added and plates were immediately read for 2.5 hrs in with a CLARIOstar Plus plate reader (BMG Labtec) at 37°C, with reads being complete every 5 mins. The delta BRET ratio was calculated by subtracting the stimulated Venus/Rluc ratios from vehicle Venus/Rluc ratios at every time point. The data points were all collected in duplicate. The maximum delta BRET ratio over the time course was averaged within replicates. Data are presented as mean delta BRET ± SEM. N=3.

### NTSR1 internalization assessed by widefield fluorescence microscopy

Localization of NTSR1 was assessed using HEK293T cells transiently expressing GFP-tagged NTSR1. On day 1, HEK293T cells were plated at 10 million cells per dish well onto 10-cm dishes. On day 2, cells were transfected with 100 ng/dish 3XHA-NTSR1(h)-GFP using a standard calcium phosphate transfection protocol. On the same day, 18-mm circular cover glasses (Fisherbrand, Cat No. 12-541-005) were autoclaved for sterility and allowed to dry overnight. On day 3, after transfection for 18-20 hours, media on cells was changed to fresh DMEM. On day 3, dry cover glasses were washed with UltraPure distilled water and transferred to fresh 6-well plates to be PDK-coated. Cells were trypsinized, plated at 250,000 cells per well, and left to grow overnight in complete growth media. On day 4, cells were incubated in 1.9 ml per well HBSS containing calcium and magnesium and 20 mM HEPES for three hours. After serum starvation, cells were treated with either 10 nM NT, 10 μM SBI-553, 10 μM SBI-9441, 10 μM SBI-7347 or vehicle and incubated for 2 hours at 37°C. Cells were then fixed by adding 300 μL/well of 4% paraformaldehyde-phosphate buffered saline (PBS) to each well. All cell preparations were mounted onto a clean glass slide using Prolong Anti-Fade Mountant with stain DAPI (Invitrogen), allowed to dry, and stored at 4°C until analysis using a Keyence microscope. Analyzed image results were visually confirmed. In sample images, brightness and contrast were increased uniformly across all images and all conditions to optimize visualization of GFP signal.

### NTSR1 internalization assessed by confocal fluorescence microscopy

On day 1, HEK293 cells were seeded on glass coverslips in 35-mm plates (GenClone). The following day, mixture containing DNA and polyethylenimine (PEI; PolySciences; 1:3-4 DNA:PEI) in 100 μL opti-MEM media was added to cells for transfection. Cells were transfected with 0.5–0.7 μg 3xHA-NTSR1 and β-arrestin-Venus DNA and 2.5 μL PEI for 20 hrs. Cells were immunostained the next day after transfection. Prior to antibody staining, the cells were serum starved in DMEM for 3 hours at 37 °C, then blocked with 0.1% BSA in DMEM at 4°C for ~15 min. Primary anti-HA antibody (Sigma) and AlexaFluor 546 labeled secondary antibody (Thermo Fisher) were incubated in DMEM with 0.1% BSA for 60 min at 4 °C to form a complex. Cells were then labeled with pre-incubated primary/secondary antibody complex at 4 °C for 60 min. Next, agonists were added to stimulate internalization. NTSR1 was stimulated with agonists NT (1 μM), SBI-553 (10 μM), SBI-7347 (10 μM), SBI-9441 (10 μM), or vehicle (5% cyclodextrin) for 120 min in DMEM at 37 °C. At the end of the experimental time course, cells were fixed in 4% formaldehyde solution in PBS for 10 min at room temperature, followed by washes in PBS. Cells pre-incubated with primary antibody alone were permeabilized (1% TritonX-100; 25 min), incubated with AlexaFluor 546 secondary antibody (20 min at 37 °C), followed by PBS washes. All cell preparations were mounted onto a clean glass slide using Prolong Anti-Fade Mountant (Thermo Fisher). After allowing the samples to cure overnight, coverslips were sealed with valap (vaseline/lanolin/paraffin) and samples were processed for imaging on Nikon Eclipse Ti inverted epifluorescence microscope equipped with 100x oil immersion objective (1.4 numerical aperture (NA)) and Evolve EMCCD camera (Photometrics). Images were acquired along the z-plane at 0.6 μm distance and maximum intensity projection (MIP) was created using Fiji. The acquisition parameters were held constant between different samples. Images were analyzed for two internalization matrices (number of particles and cytosol-to-cell membrane intensity) using Fiji. For number of particles, a difference of Gaussian was created for images, set to threshold, and analyze particles function of Fiji was used to obtain a count for number of particles. Cytosol-to-cell intensity was calculated as the ratio between fluorescence intensity of cytosol and the cell membrane. 10-25 cells were analyzed per each biological replicate and ≥ 3 biological replicates were performed for every condition.

### AI-assisted computational analysis

Biomni (Phylo), an AI-assisted research platform, was used to support computational workflows for GRK homology modeling, structural comparisons, interaction-energy calculations and MM/GBSA binding free-energy estimation, AutoDock Vina docking, generation and statistical analysis of composite Glide–Vina docking scores, preparation of supplementary tables containing curve-fit parameters and statistics, method drafting and citation organization. All analyses were conducted under the direction and supervision of the authors, who retain responsibility for methodological decisions, verification and evaluation of the outputs, and interpretation of the results. Custom analysis scripts are available from the corresponding author upon request.

### Statistical analysis

Unless otherwise indicated, all data are represented as mean ± SEM and analyzed and plotted using the software GraphPad Prism version 9.2.0. Points were fitted to lines or three-parameter sigmoidal curves, with curve bottom, EC_50_ and top (maximum effect, *E*_max_) unconstrained. Information on curve fitting, statistical tests, and N are provided in figure legends or Supplementary Tables 1-6. Unless otherwise indicated, N represents the number of independent biological replicates. Individual experiments included 2 or 3 technical replicates for every condition. A p value of < 0.05 was accepted as statistically significant.

### Figure illustration

Method and concept figure illustrations were created using BioRender (Toronto, ON). Images of NTSR1, GRK and β-arrestin structures were created in ChimeraX (UCSF, v1.12).

## Abbreviations

NTSR1: neurotensin receptor 1
GPCR: G protein-coupled receptor
BAM: biased allosteric modulator
SAR: structure-activity relationship

## DATA AVAILABILITY

The data that support the findings of this study will be deposited in the Harvard Dataverse Repository and are available from the corresponding author upon request. The mass spectrometry data are additionally available in MassIVE (www.massive.ucsd.edu) under the identifier MSV000099785.

## SUPPLEMENTAL INFORMATION

Attached as a separate file.

## ACKNOWLEDGEMENTS

This work was supported, in part, by NIH/NIDA R01 DA061773 (L.M.S., S.H.O.), NINDS UG3 NS141745 (L.M.S., S.H.O.), NIDA R00 DA048970 (L.M.S.), NIDA F31 DA062411 (M.N.M.), NIDA UH3 DA050316 (L.M.S., S.H.O.), NIDA T32 DA007234 (K.L.P.), NIGMS R00 GM151441 (E.E.B.), NIGMS R35 GM126940 (S.S., N.P.), DOD W81XWH-22-1-0266-PR211151 (L.S.B., L.M.S.), R01 NS121093 (K.W.) and the University of Minnesota Foundation AP-0323-04 (L.M.S.). This work was also supported by the NIH/NIDA P30 DA048742-sponsored Viral Innovation Core at the University of Minnesota (E.M.). A.I. was funded by KAKENHI JP21H05113 and JP24K21281 from the Japan Society for the Promotion of Science (JSPS), JP22ama121038 and JP22zf0127007 from the Japan Agency for Medical Research and Development (AMED), and JPMJFR215T and JPMJMS2023 from the Japan Science and Technology Agency (JST). We thank Caroline Ray, Erik Soderblum, and the Duke University Proteomics and Metabolomics Core Facility for supporting the mass spectrometry studies. We are grateful to Prof. Dr. Carsten Hoffmann (Jena University) for sharing his guidance and generous sharing of his ΔGRK cell lines.

## DECLARATION OF INTERESTS

US Patents 9,868,707 and 20,150,329,497 relating to the chemistry of SBI-553 and its derivatives have been issued to the Sanford Burnham Prebys Medical Research Institute (SBP) and Duke University and US Patent 10,118,902 has been issued to SBP. Patent application 63/689,904 related to the use of SBI-553 and its derivatives has been filed by Duke University.

## AUTHORS CONTRIBUTIONS. Study design

L.M.S., S.H.O., E.M.F.d.V., M.J.S., M.N.M., V.L.R., C.L.K., R.A., K.L.P., and J.D.G. Funding acquisition: L.M.S., L.S.B., M.R.J., M.N.M., and S.H.O. Data collection: M.N.M., V.L.R., C.L.K., R.A., K.L.P., S.D., and L.M.S. GRK recruitment: M.N.M., K.L.P., V.L.R., C.L.K., N.A., L.M.S. β-Arrestin recruitment: M.N.M., K.L.P., V.L.R., C.L.K., N.A., L.M.S. Receptor internalization by BRET: V.L.R. and M.N.M. NTSR1 phosphorylation: Q.C. and K.T. Receptor internalization by microscopy: M.N.M., K.L.P., and N.P. Mini-G recruitment: R.A. and K.L.P. Western blot analysis: M.N.M. and V.L.R. Cloning: E.M.F.d.V., J.D.G. Homology modelling: S.H.O. and L.M.S. Molecular dynamics simulations: S.H.O. Data analysis: M.N.M., V.L.R., C.L.K., R.A., K.L.P., S.D., S.H.O., M.J.S., M.R.J. and L.M.S. Data interpretation: M.N.M., K.L.P., V.L.R., C.R., A.I., J.D.G., L.S.B., E.M.F.d.V., S.H.O., M.J.S., M.R.J. and L.M.S. Drafting paper: M.N.M., V.L.R., and L.M.S. Revised paper critically for intellectual content: M.N., V.L.R., C.L.K., R.A., K.L.P., J.D.G., E.M.F.d.V., S.H.O., and L.M.S.

