## Supplementary Information for "GPCR–GRK molecular glues for G protein-independent control of β-arrestin and receptor fate"


### Contents


**Figure S1.** NTSR1 tail deletion reduces β-arrestin2 recruitment despite matched surface expression and basal receptor-β-arrestin complex formation ... 2
**Figure S2.** Effects of GRK supplementation and deletion on ligand-stimulated and basal NTSR1-β-arrestin recruitment ... 3
**Figure S3.** G protein deletion has opposite effects on the speed of β-arrestin recruitment by NT and SBI-553 ... 4
**Figure S4.** GRK- and β-arrestin-dependence of SBI-553-induced NTSR1 internalization ... 5
**Figure S5.** Alanine and valine substitutions at GRK2 L4 reduce SBI-553 recruitment potency ... 6
**Figure S6.** Structures and identifiers of SBI-553 analogs ... 7
**Figure S7.** SAR studies identify the structural determinants of β-arrestin potency ... 8
**Table S1.** Curve parameters and statistical comparisons presented in Figure 1 – Supporting Figure 1. ... 9
**Table S2.** Curve parameters and statistical comparisons presented in Figure 2 – Supporting Figure 2 ... 11
**Table S3.** Curve parameters and statistical comparisons presented in Figure 3 – Supporting Figure 3. ... 15
**Table S4.** Curve parameters and statistical comparisons presented in Figure 4 – Supporting Figure 4. ... 17
**Table S5.** Curve parameters and statistical comparisons presented in Figure 5 – Supporting Figure 5. ... 19
**Table S6.** Curve parameters and statistical comparisons presented in Figure 6 – Supporting Figure 7. ... 21

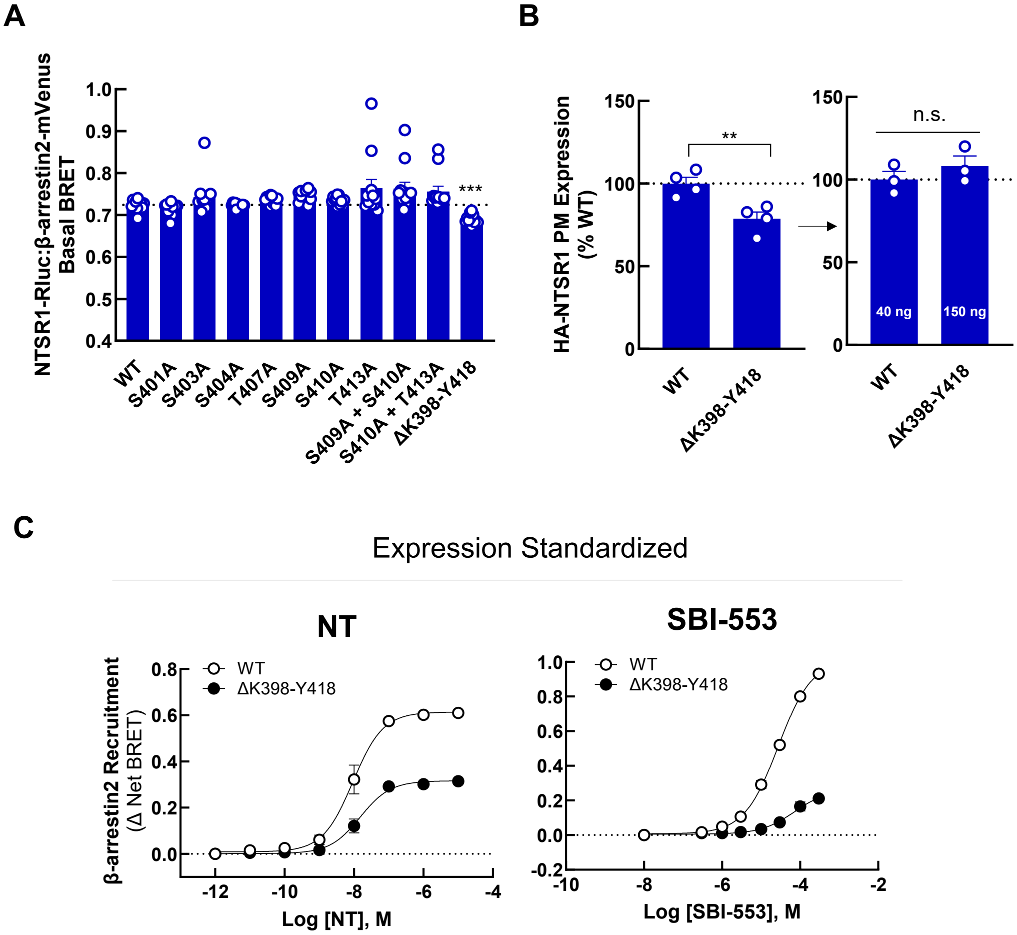


**Figure S1. NTSR1 tail deletion reduces β-arrestin2 recruitment despite matched surface expression and basal receptor-β-arrestin complex formation, related to Figure 1.** **(A)** Relative expression of NTSR1–Rluc1 mutants was determined by basal BRET was used as an index of complex formation. Basal BRET from the experiments presented in Figure 1E–G. Statistical analysis was performed by ordinary one-way ANOVA followed by Dunnett’s multiple comparisons test versus WT. $F(DFn, DFd)=4.9 (11, 51)$. ***$p<0.0001$. **(B)** Plasma membrane expression was determined by anti-HA ELISA. Plasma membrane expression was modestly reduced in the C-tail truncation mutant (left) by Welchs t-test $t(5.9)=3.8$, **$p<0.01$ but this could be corrected by adjusting the amount of DNA supplementation (right) Welchs t-test $t(3.8)=1.0$, $p=0.3610$. **(C)** β-arrestin2 recruitment to tail-truncated NTSR1 was assessed using adjusted plasmid amounts to compensate for its lower membrane expression. The effects of C-terminal tail truncation remains following membrane expression correction. Data are mean ± SEM; $N = 3$ independent experiments, each with technical replicates.

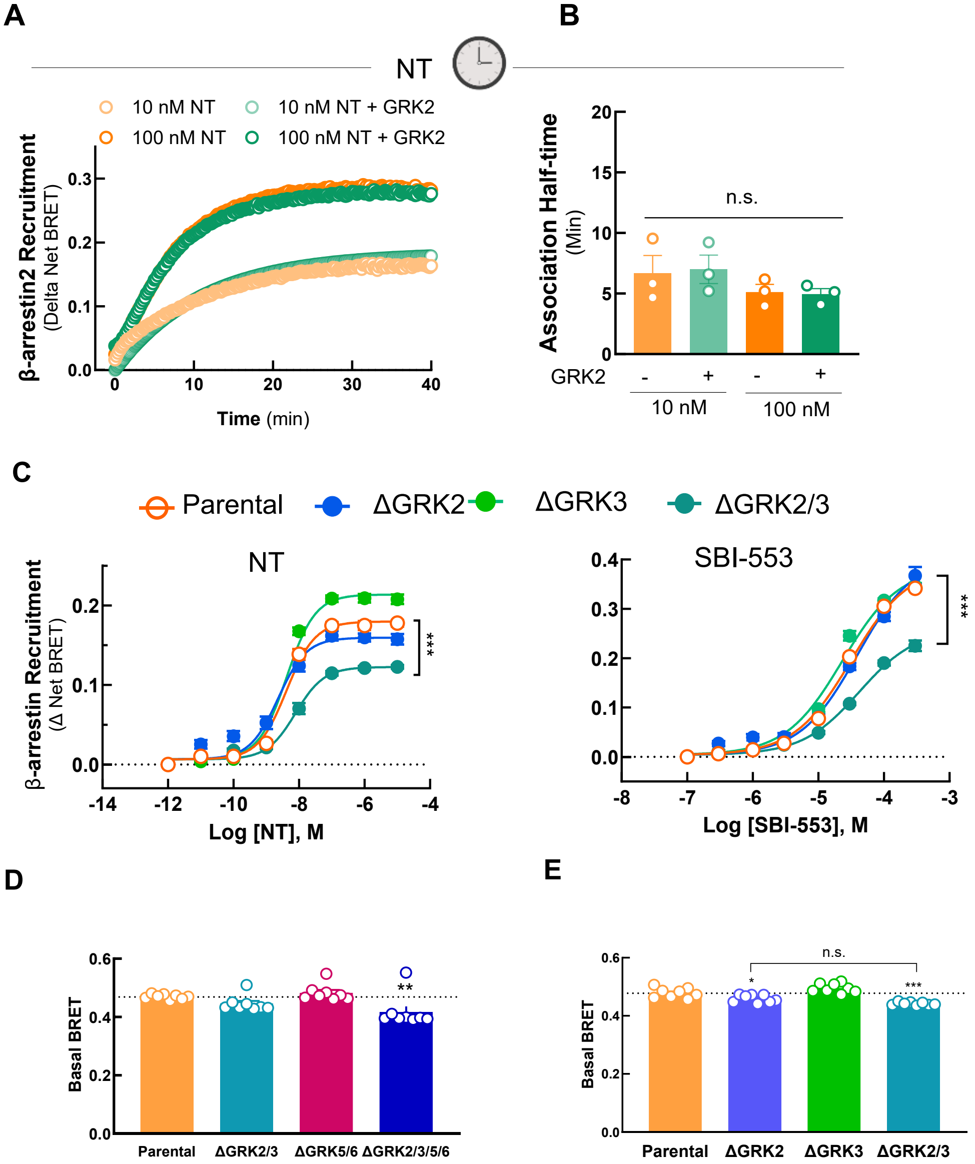


**Supplemental Figure 2. Effects of GRK supplementation and deletion on ligand-stimulated and basal NTSR1-β-arrestin recruitment, Figure 2.** **(A)** HEK293T cells expressing NTSR1-Rluc1 and β-arrestin2-Venus were co-transfected with either pcDNA (orange) or GRK2-FLG (green). Cells were stimulated with 10 nM or 100 nM NT, and Δ net BRET was calculated over 40 min as an index of β-arrestin2:NTSR1 complex formation (N=3). **(B)** Association half-times ($t_{1/2}$; right) were determined from kinetic curve fits (N=3). **(C-E)** *GRK deletion has minimal effects on basal NTSR1:β-arrestin association prior to ligand stimulation.* **(C)** NT- and SBI-553-induced β-arrestin2 recruitment assessed in ΔGRK2, ΔGRK3, and ΔGRK2/3 HEK293 cells and their parental control cells (N=3). Extra sum of squares F test for curve top: NT: $F(4, 375)=1826$, $***p<0.0001$; SBI-553: $F(4, 351))= 2702$. $**p<0.0001$. **(D)** Basal BRET values from experiments presented in **Figure 2I**. $F(3, 28)=5.8$, $**p<0.01$. One-way ANOVA followed by Tukey's multiple comparisons. **(E)** Basal BRET values from experiments presented in **Figure S2C** above. Basal BRET counts per plate were averaged over 3 reads. $F(3, 28)=22.8$, $***p<0.0001$. One-way ANOVA followed by Tukey's multiple comparisons. ΔGRK2 vs ΔGRK2/3 $p=0.0688$. n.s., not significant.

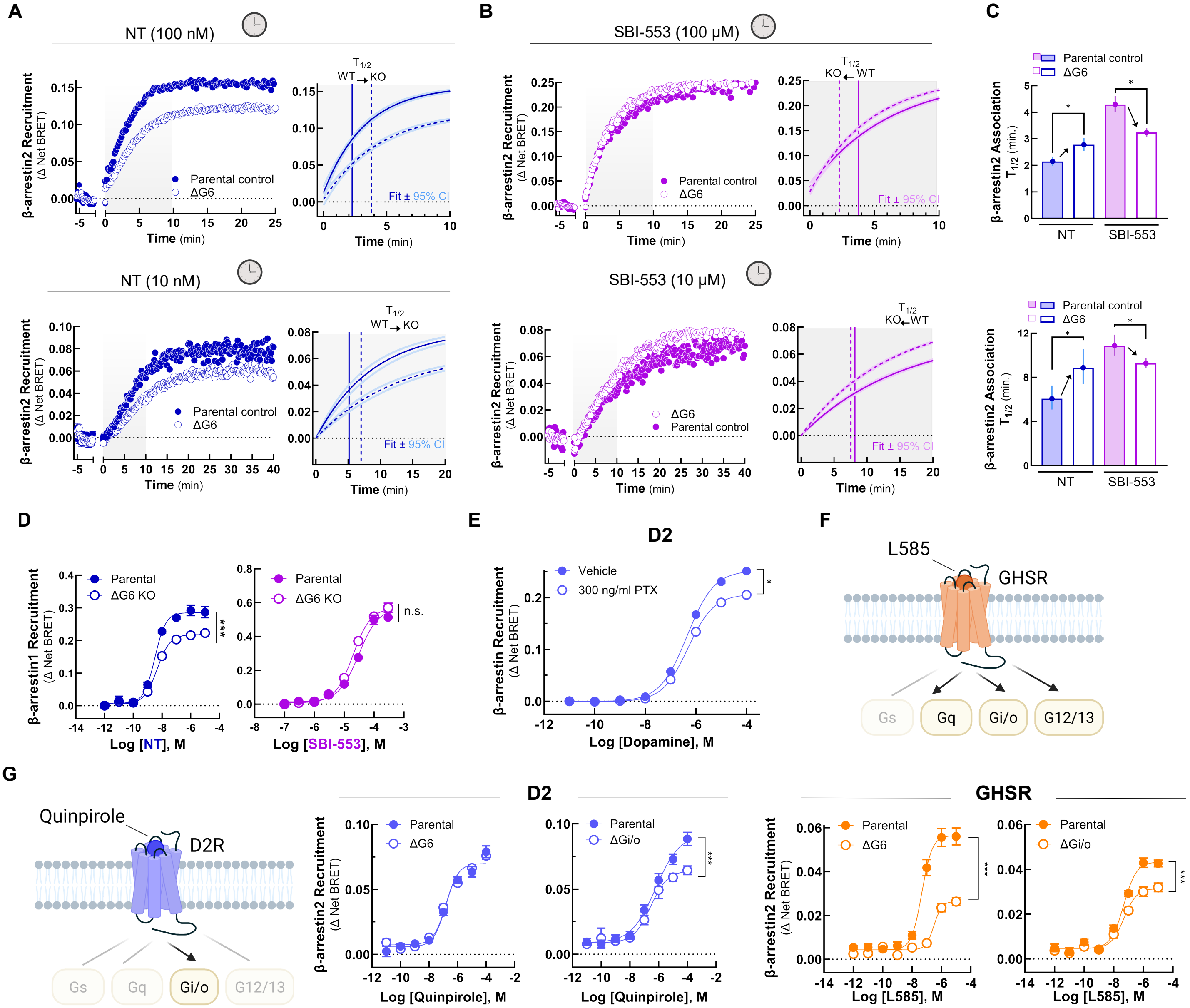


**Supplemental Figure 3. G protein deletion has opposite effects on the speed of β-arrestin recruitment stimulated by NT and SBI-553, related to Figure 3.** **(A–C)** Kinetic BRET1 analysis of β-arrestin2 recruitment to NTSR1 in parental HEK293 and Gq/11/s/olf/12/13 KO (ΔG6) cells (N = 3). **(A)** Responses to 100 nM NT (top) and 10 nM NT (bottom). **(B)** Responses to 100 µM SBI-553 (top) and 10 µM SBI-553 (bottom). In A and B, left plots show recruitment time courses; right plots show kinetic fits with 95% confidence bands and association half-times ($t_{1/2}$). **(C)** Association half-times derived from the kinetic fits, shown with 95% confidence intervals for the higher (top) and lower (bottom) ligand concentrations. Asterisks indicate non-overlapping confidence intervals. **(D)** NT- and SBI-553-stimulated β-arrestin1 recruitment to NTSR1 in parental and ΔG6 cells, measured by BRET1 (N = 3). Extra sum-of-squares F tests comparing curve tops: NT, $F(1, 40) = 58.1$, $p<0.0001$; SBI-553, $F(1, 40) = 2.9$, $P = 0.0968$. **(E)** Dopamine-stimulated β-arrestin2 recruitment to D2R following vehicle or pertussis toxin treatment (PTX; 300 ng/mL; N = 3). $F(2, 280) = 240$, *$p< 0.01$. **(F)** Schematic of L585-stimulated G protein activation by GHSR and corresponding β-arrestin2 recruitment concentration–response curves (below) in parental, ΔG6, and ΔGi/o cells (N = 3). ΔG6: $F(2, 233) = 115.2$, $p<0.0001$; ΔGi/o: $F(1, 140) = 71$, $p<0.0001$. **(G)** Schematic of quinpirole-stimulated G protein activation by D2R and corresponding β-arrestin2 recruitment concentration–response curves (right) in parental, ΔG6, and ΔGi/o cells (N = 4). ΔG6: $F(2, 140) = 0.22$, p n.s.; ΔGi/o: $F(2, 190) = 11$, $p<0.0001$. n.s., not significant.

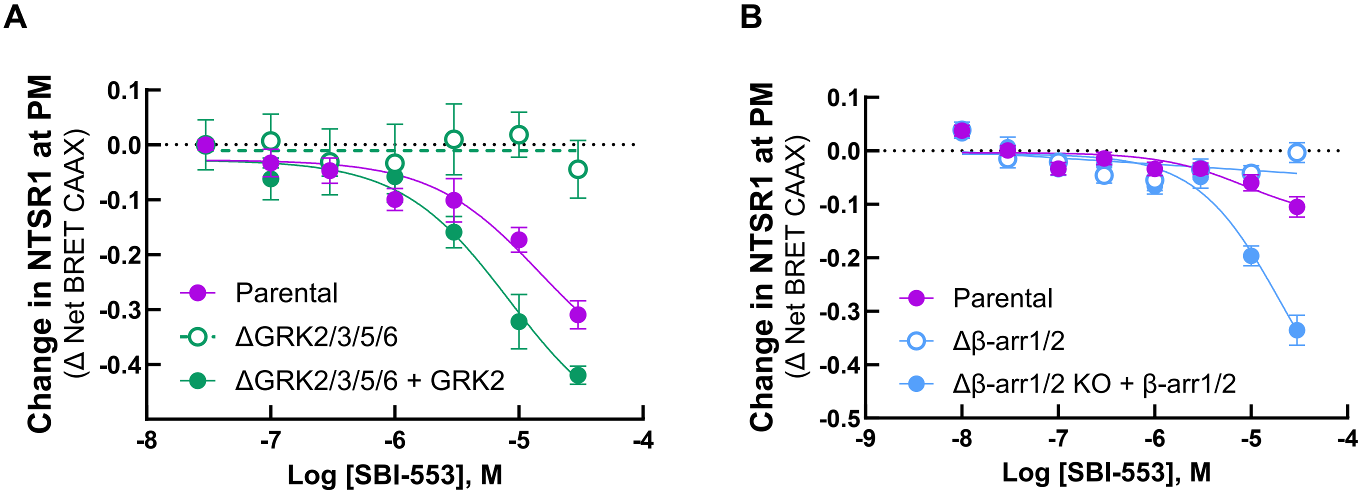



**Supplemental Figure 4. GRK- and β-arrestin-dependence of SBI-553-induced NTSR1 internalization**, related to **Figure 4**. SBI-553 concentration–response curves for NTSR1 internalization in parental, knockout, and reconstituted HEK293 cells, assessed using a plasma-membrane–targeted CAAX $BRET^1$ assay. **(A)** Responses in parental cells (filled purple circles), ΔGRK2/3/5/6 cells (open green circles), and ΔGRK2/3/5/6 cells expressing exogenous GRK2 (filled green circles). Curves correspond to the experiments summarized in Figure 4G (N = 4). ΔGRK2/3/5/6 vs ΔGRK2/3/5/6 + GRK2 extra sum of squares F test for curve top: $F(4, 161)= 24.67$. $p<0.01$ **(B)** Responses in parental cells (filled purple circles), Δβ-arrestin1/2 cells (open blue circles), and β-arrestin1/2-null cells expressing exogenous β-arrestin1/2 (filled blue circles). Curves correspond to the experiments summarized in Figure 4H (N = 8). Δβ-arrestin1/2 vs Δβ-arrestin1/2 + β-arrestin1/2 $F(4, 590)= 5.4$. $p<0.01$. Responses are expressed as changes in net BRET between NTSR1 and the plasma-membrane reporter; negative values indicate reduced receptor proximity to the plasma membrane, consistent with internalization. Solid lines show concentration–response fits, and dotted horizontal lines indicate zero change in net BRET.

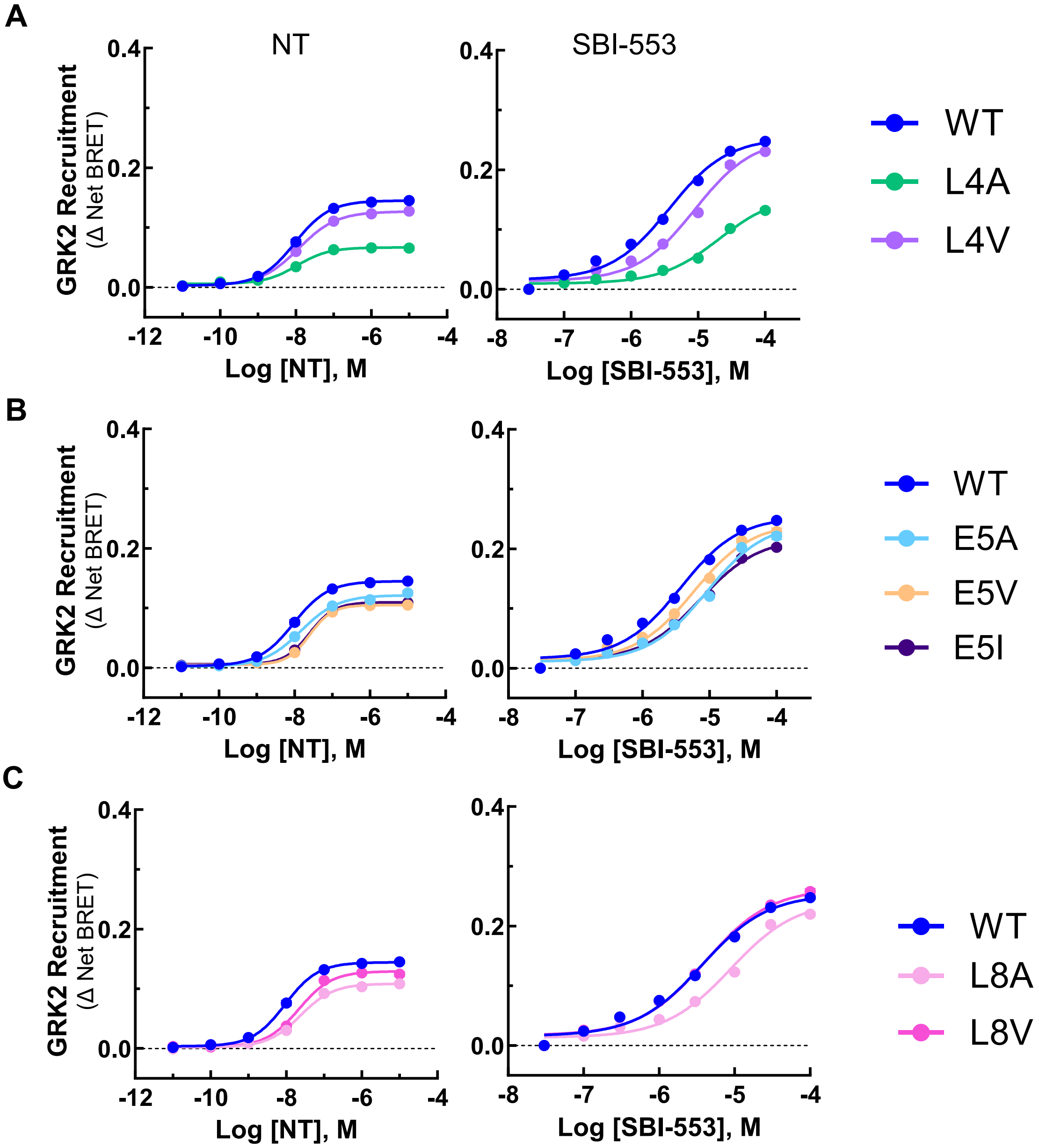


**Supplemental Figure 5. Alanine and valine substitutions at GRK2 L4 reduce SBI-553 recruitment potency, related to Figure 5.** Concentration–response curves for neurotensin (NT; left) and SBI-553 (right)–stimulated recruitment of wild-type (WT) or mutant GRK2 to NTSR1, measured by bioluminescence resonance energy transfer (BRET). Single amino acid substitutions were introduced at N-terminal residues Leu4, Glu5, or Leu8. **(A)** Comparison of WT GRK2 (blue) with L4A (green) and L4V (light purple). **(B)** Comparison of WT GRK2 (blue) with E5A (light blue), E5V (orange), and E5I (dark purple). **(C)** Comparison of WT GRK2 (blue) with L8A (light pink) and L8V (magenta). Responses are expressed as the change in net BRET (Δ net BRET) and plotted against the base-10 logarithm of ligand concentration in molar units. Symbols indicate measured responses, solid lines show concentration–response fits, and dashed horizontal lines indicate zero change in net BRET. Extra sum of squares F test for curve top and $EC_{50}$.

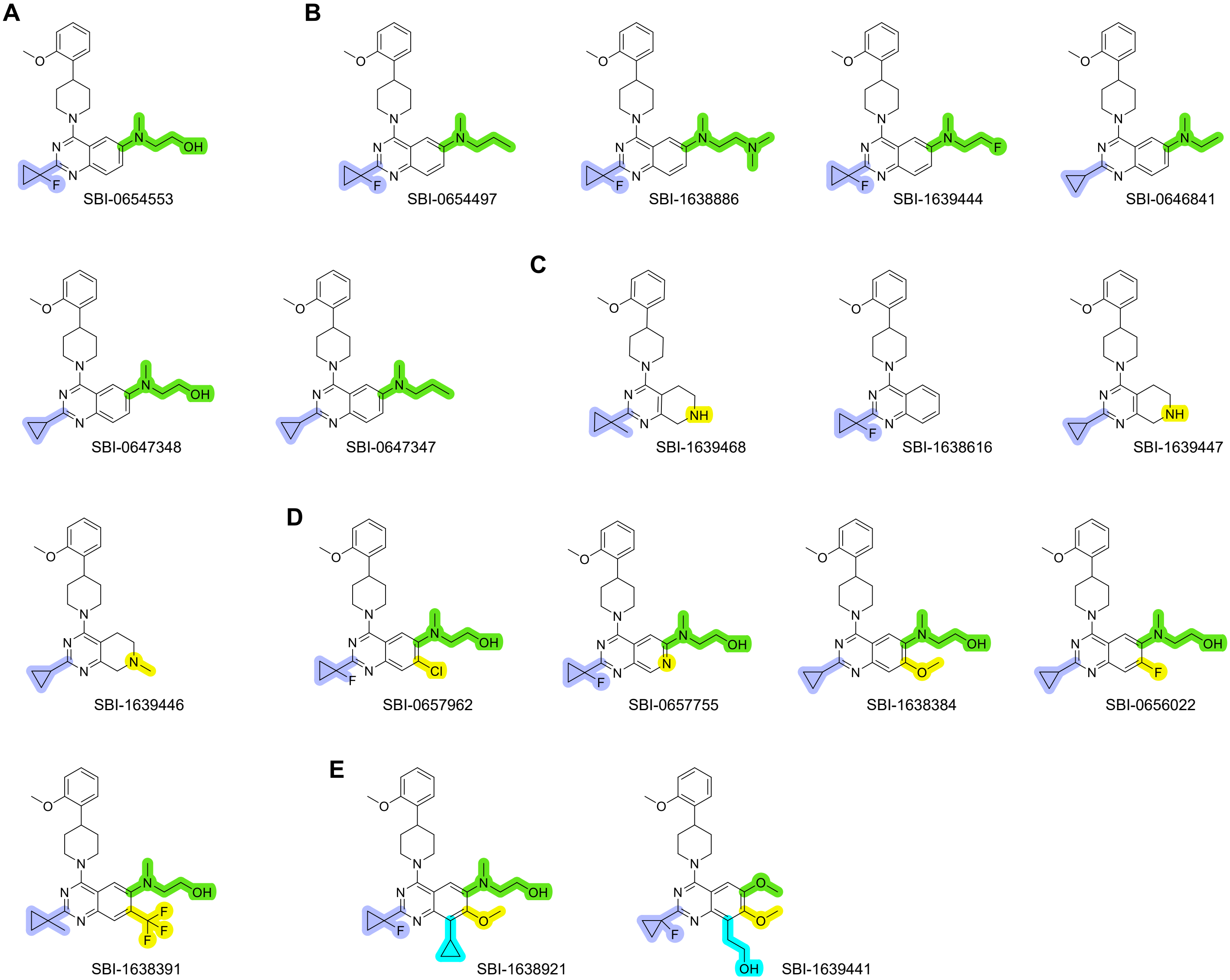



**Supplemental Figure 6. Chemical structures of SBI-0654553 and related analogues, related to Figure 7.** Shaded atoms indicate regions of structural variation across the series. **(A)** SBI-0654553, with the quinazoline 2-position cyclopropyl group and 6-position side chain highlighted in blue and green, respectively. (B) Changes to the quinazoline 6-position side chain (green shading), with or without fluorination of the 2-position cyclopropyl group (blue shading). **(C)** Analogues lacking the 6-position side chain, including partially saturated, nitrogen-containing fused-ring variants with or without ring N-methylation (yellow shading). **(D)** Changes at the quinazoline 7-position, including substitution and replacement of the ring carbon with nitrogen (yellow shading). **(E)** Introduction of substituents at the quinazoline 8-position (cyan shading) in analogues with additional variation at the 6- and 7-positions. Each structure is numbered on the figure with its full SBI identifier shown below. SBI-553 (SBI-0654553) is shown unnumbered as the parent compound. Compounds: 1, SBI-0654497; 2, SBI-1638886; 3, SBI-1639444; 4, SBI-0646841; 5, SBI-0647348; 6, SBI-7347 (SBI-0647347); 7, SBI-1639468; 8, SBI-1638616; 9, SBI-1639447; 10, SBI-1639446; 11, SBI-0657962; 12, SBI-0657755; 13, SBI-1638384; 14, SBI-0656022; 15, SBI-1638391; 16, SBI-1638921; 17, SBI-9441 (SBI-1639441).

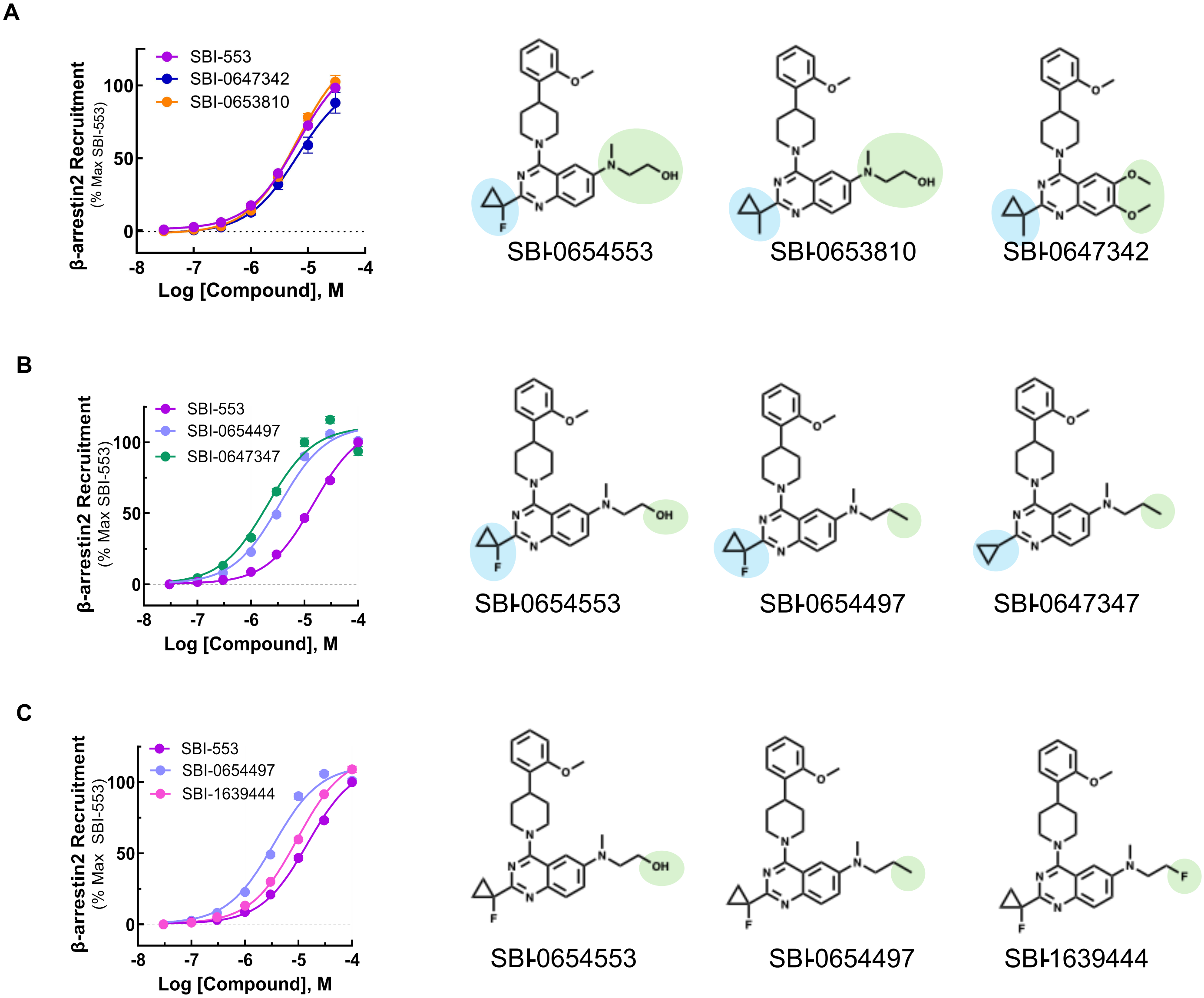



**Supplemental Figure 7. SAR studies identify the structural determinants of β-arrestin potency, related to Figure 7.** **(A-C)** SBI-553 analogs exhibit varied β-arrestin2 recruitment with GRK2 overexpression. Representative graphs to highlight differences in β-arrestin2 recruitment between (A) SBI-553, SBI-810, and SBI-0647342, (B) SBI-553, SBI-7347, and SBI-4497, and (C) SBI-553, SBI-4497, and SBI-9444. Structures for each compound are shown to the right of the graphs. Changes made to each analog as compared to SBI-553 were highlighted in blue for position 2 and green for position 6. **(A)** Previously reported concentration–response data for SBI-553, SBI-810, and SBI-7342[24] are replotted together to illustrate their similar β-arrestin profiles despite differences in C6 substitution. $F(2, 243)= 0.81$. $p=0.44$. Data are mean ± SEM (N=3 independent experiments). **(B)** β-arrestin2 recruitment was assessed by BRET1 in cells stimulated with SBI-553, SBI-4497 or SBI-7347; SBI-7347 recruited β-arrestin2 with approximately 5-fold greater potency than SBI-553, supporting selection of the SBI-7347 series. $F(2, 310)= 250$. $p<0.0001$. Data are mean ± SEM (N=3 independent experiments). **(C)** β-arrestin2 recruitment was assessed by BRET1 in cells stimulated with SBI-553, SBI-9444, or SBI-4497, supporting selection of the SBI-9441 series. $F(2, 280)= 250$. $p<0.0001$. Curve parameters including $EC_{50}$ were compared using the extra sum of squares F test. Data are mean ± SEM. N=3 independent experiments.

### Table S1. Curve parameters and statistical comparisons presented in Figure 1 – Supporting Figure 1.

| Fig | Panel | Description | N | Condition | Parameter | Mean (95% CI) | Units |
|---|---|---|---|---|---|---|---|
| **1** | **A** | Illustration | | | | | |
| **1** | **B** | Fold change of phosphorylation of C-terminal residues | | | | | |
| **1** | **C** | Snake plot of phosphorylated C-terminal residues on NTSR1 | | | | | |
| **1** | **D** | Illustration | | | | | |
| **1** | **E** | WT | 3 | NT | $EC_{50}$ | 2.0e-9 (1.7e-9 to 2.5e-9) | M |
| | | | | | Top | 0.53 (0.52 to 0.54) | Δ Net BRET |
| | | | | SBI-553 | $EC_{50}$ | 3.2e-5 (2.6e-5 to 4.0e-5) | M |
| | | | | | Top | 0.83 (0.79 to 0.87) | Δ Net BRET |
| | | S401A | 3 | NT | $EC_{50}$ | 6.6e-9 (5.0e-9 to 8.6e-9) | M |
| | | | | | Top | 0.54 (0.52 to 0.56) | Δ Net BRET |
| | | | | SBI-553 | $EC_{50}$ | 4.0e-5 (3.3e-5 to 4.9e-5) | M |
| | | | | | Top | 0.79 (0.75 to 0.84) | Δ Net BRET |
| | | S403A | 3 | NT | $EC_{50}$ | 3.4e-9 (2.6e-9 to 4.3e-9) | M |
| | | | | | Top | 0.49 (0.47 to 0.50) | Δ Net BRET |
| | | | | SBI-553 | $EC_{50}$ | 3.7e-5 (3.2e-5 to 4.3e-5) | M |
| | | | | | Top | 0.80 (0.77 to 0.83) | Δ Net BRET |
| | | S404A | 3 | NT | $EC_{50}$ | 6.8e-9 (5.2e-9 to 8.7e-9) | M |
| | | | | | Top | 0.44 (0.43 to 0.46) | Δ Net BRET |
| | | | | SBI-553 | $EC_{50}$ | 2.9e-5 (2.4e-5 to 3.4e-5) | M |
| | | | | | Top | 0.72 (0.70 to 0.75) | Δ Net BRET |
| | | T407A | 3 | NT | $EC_{50}$ | 8.0e-9 (6.3e-9 to 1.0e-8) | M |
| | | | | | Top | 0.41 (0.40 to 0.43) | Δ Net BRET |
| | | | | SBI-553 | $EC_{50}$ | 3.7e-5 (2.9e-5 to 4.7e-5) | M |
| | | | | | Top | 0.55 (0.51 to 0.59) | Δ Net BRET |
| | | S409A | 3 | NT | $EC_{50}$ | 2.4e-9 (1.9e-9 to 3.0e-9) | M |
| | | | | | Top | 0.40 (0.39 to 0.41) | Δ Net BRET |
| | | | | SBI-553 | $EC_{50}$ | 3.5e-5 (2.6e-5 to 4.7e-5) | M |
| | | | | | Top | 0.63 (0.59 to 0.68) | Δ Net BRET |
| | | S410A | 3 | NT | $EC_{50}$ | 3.3e-9 (2.6e-9 to 4.2e-9) | M |
| | | | | | Top | 0.35 (0.33 to 0.36) | Δ Net BRET |
| | | | | SBI-553 | $EC_{50}$ | 3.8e-5 (2.6e-5 to 5.8e-5) | M |
| | | | | | Top | 0.45 (0.41 to 0.50) | Δ Net BRET |
| | | T413A | 3 | NT | $EC_{50}$ | 2.8e-9 (2.0e-9 to 4.1e-9) | M |
| | | | | | Top | 0.31 (0.30 to 0.33) | Δ Net BRET |
| | | | | SBI-553 | $EC_{50}$ | 6.1e-5 (3.1e-5 to 1.3e-4) | M |
| | | | | | Top | 0.67 (0.55 to 0.84) | Δ Net BRET |
| | | S409A + S410A | 3 | NT | $EC_{50}$ | 6.0e-9 (3.7e-9 to 9.3e-9) | M |
| | | | | | Top | 0.31 (0.29 to 0.33) | Δ Net BRET |
| | | | | SBI-553 | $EC_{50}$ | 4.3e-5 (2.4e-5 to 7.9e-5) | M |
| | | | | | Top | 0.42 (0.36 to 0.49) | Δ Net BRET |
| | | S410A + T413A | 3 | NT | $EC_{50}$ | 4.4e-9 (3.1e-9 to 6.2e-9) | M |
| | | | | | Top | 0.31 (0.30 to 0.33) | Δ Net BRET |

| Fig | Panel | Description | N | Condition | Parameter | Mean (95% CI) | Units |
|---|---|---|---|---|---|---|---|
| | | | | SBI-553 | $EC_{50}$ | 1.7e-5 (9.5e-6 to 3.1e-5) | M |
| | | | | | Top | 0.36 (0.32 to 0.41) | Δ Net BRET |
| **1** | **F** | ΔK398-Y418 | 3 | NT | $EC_{50}$ | 2.2e-9 (1.4e-9 to 3.6e-9) | M |
| | | | | | Top | 0.26 (0.24 to 0.27) | Δ Net BRET |
| | | | | SBI-553 | $EC_{50}$ | 6.2e-5 (4.1e-5 to 9.4e-5) | M |
| | | | | | Top | 0.25 (0.22 to 0.29) | Δ Net BRET |
| **1** | **G** | Y418A | 3 | NT | $EC_{50}$ | 2.8e-9 (2.2e-9 to 3.5e-9) | M |
| | | | | | Top | 0.52 (0.50 to 0.53) | Δ Net BRET |
| | | | | SBI-553 | $EC_{50}$ | 2.8e-5 (2.3e-5 to 3.5e-5) | M |
| | | | | | Top | 0.82 (0.78 to 0.86) | Δ Net BRET |
| **1** | **H** | Illustration | | | | | |
| **1** | **I** | Effect of C-terminal residue alanine mutations by distance from C-terminus | | | | | |
| **1** | **J** | Correlation plot | | | | | |
| **1** | **K** | NT-stimulated β-arrestin recruitment to tail-truncated NTSR1 | 3 | WT | $EC_{50}$ | 3.9e-9 (3.5e-9 to 4.5e-9) | M |
| | | | | | Top | 0.57 (0.56 to 0.58) | Δ Net BRET |
| | | | | $NTSR1^{ΔTail}$ + $β\text{-arr2}^{WT}$ | $EC_{50}$ | 9.2e-9 (8.0e-9 to 1.1e-8) | M |
| | | | | | Top | 0.23 (0.22 to 0.23) | Δ Net BRET |
| | | SBI-553-stimulated β-arrestin recruitment to tail-truncated NTSR1 | 3 | WT | $EC_{50}$ | 1.2e-5 (1.2e-5 to 1.3e-5) | M |
| | | | | | Top | 0.76 (0.75 to 0.76) | Δ Net BRET |
| | | | | $NTSR1^{ΔTail}$ + $β\text{-arr2}^{WT}$ | $EC_{50}$ | 6.1e-5 (5.5e-5 to 6.9e-5) | M |
| | | | | | Top | 0.38 (0.36 to 0.40) | Δ Net BRET |
| **1** | **L** | NT-stimulated recruitment of fingerloop-truncated β-arrestin to wildtype NTSR1 | 3 | WT | $EC_{50}$ | 3.9e-9 (3.5e-9 to 4.5e-9) | M |
| | | | | | Top | 0.57 (0.56 to 0.58) | Δ Net BRET |
| | | | | $NTSR1^{WT}$ + $β\text{-arr2}^{ΔFL}$ | $EC_{50}$ | 1.1e-9 (8.0e-10 to 1.6e-9) | M |
| | | | | | Top | 0.17 (0.17 to 0.18) | Δ Net BRET |
| | | SBI-553-stimulated recruitment of fingerloop-truncated β-arrestin to wildtype NTSR1 | 3 | WT | $EC_{50}$ | 1.2e-5 (1.2e-5 to 1.3e-5) | M |
| | | | | | Top | 0.76 (0.75 to 0.76) | Δ Net BRET |
| | | | | $NTSR1^{WT}$ + $β\text{-arr2}^{ΔFL}$ | $EC_{50}$ | 2.0e-5 (1.5e-5 to 3.0e-5) | M |
| | | | | | Top | 0.15 (0.14 to 0.18) | Δ Net BRET |
| **1** | **M** | NT-stimulated recruitment of fingerloop-truncated β-arrestin to the tail-truncated NTSR1 | 3 | WT | $EC_{50}$ | 3.9e-9 (3.4e-9 to 4.4e-9) | M |
| | | | | | Top | 0.57 (0.56 to 0.58) | Δ Net BRET |
| | | | | $NTSR1^{ΔTail}$ + $β\text{-arr2}^{WT}$ | $EC_{50}$ | 9.2e-9 (8.0e-9 to 1.1e-8) | M |
| | | | | | Top | 0.23 (0.22 to 0.23) | Δ Net BRET |
| | | | | $NTSR1^{ΔTail}$ + $β\text{-arr2}^{ΔFL}$ | $EC_{50}$ | 3.1e-9 (2.0e-9 to 4.9e-9) | M |
| | | | | | Top | 0.11 (0.10 to 0.12) | Δ Net BRET |
| | | SBI-553-stimulated recruitment of fingerloop-truncated β-arrestin to the tail-truncated NTSR1 | 3 | WT | $EC_{50}$ | 1.2e-5 (1.2e-5 to 1.3e-5) | M |
| | | | | | Top | 0.76 (0.75 to 0.76) | Δ Net BRET |
| | | | | $NTSR1^{ΔTail}$ + $β\text{-arr2}^{WT}$ | $EC_{50}$ | 6.1e-5 (5.5e-5 to 6.9e-5) | M |
| | | | | | Top | 0.38 (0.36 to 0.40) | Δ Net BRET |
| | | | | $NTSR1^{ΔTail}$ + $β\text{-arr2}^{ΔFL}$ | $EC_{50}$ | 7.0e-5 (4.9e-5 to 1.5e-4) | M |
| | | | | | Top | 0.098 (0.084 to 0.14) | Δ Net BRET |

CI, confidence interval; WT, wildtype; NT, neurotensin; SBI-553, SBI-0654553; EC50, half-maximal effective concentration; FL, fingerloop

**Table S2. Curve parameters and statistical comparisons presented in Figure 2 – Supporting Figure 2.**

| Fig | Panel | Description | N | Condition | Parameter | Mean (95% CI) | Units |
|---|---|---|---|---|---|---|---|
| **2** | **A** | Illustration | | | | | |
| **2** | **B** | Western blot analysis of phosphorylated NTSR1 following stimulation by NT and SBI-553 in HEK293 parental and GRK2/3/5/6 KO cells | | | | | |
| **2** | **C** | Quantification of pNTSR1/NTSR1 western blot analysis | | | | | |
| **2** | **D** | Effect of GRK overexpression on NT-induced activation of β-arrestin | 3 | pcDNA | $EC_{50}$ | 2.5e-9 (1.9e-9 to 3.3e-9) | M |
| | | | | | Top | 0.41 (0.40 to 0.42) | Δ Net BRET |
| | | | | GRK2 | $EC_{50}$ | 1.5e-9 (1.2e-9 to 1.9e-9) | M |
| | | | | | Top | 0.41 (0.40 to 0.42) | Δ Net BRET |
| | | | | GRK3 | $EC_{50}$ | 1.6e-9 (1.1e-9 to 2.2e-9) | M |
| | | | | | Top | 0.38 (0.36 to 0.39) | Δ Net BRET |
| | | | | GRK4 | $EC_{50}$ | 2.2e-9 (1.7e-9 to 2.8e-9) | M |
| | | | | | Top | 0.40 (0.39 to 0.41) | Δ Net BRET |
| | | | | GRK5 | $EC_{50}$ | 1.8e-9 (1.2e-9 to 2.8e-9) | M |
| | | | | | Top | 0.29 (0.28 to 0.31) | Δ Net BRET |
| | | | | GRK6 | $EC_{50}$ | 1.6e-9 (7.5e-10 to 3.5e-9) | M |
| | | | | | Top | 0.27 (0.24 to 0.29) | Δ Net BRET |
| | | Effect of GRK overexpression on SBI-553-induced activation of β-arrestin | | pcDNA | $EC_{50}$ | 3.6e-5 (2.7e-5 to 4.8e-5) | M |
| | | | | | Top | 0.52 (0.48 to 0.56) | Δ Net BRET |
| | | | | GRK2 | $EC_{50}$ | 4.1e-6 (3.4e-6 to 4.9e-6) | M |
| | | | | | Top | 0.55 (0.53 to 0.56) | Δ Net BRET |
| | | | | GRK3 | $EC_{50}$ | 5.0e-6 (3.7e-6 to 6.8e-6) | M |
| | | | | | Top | 0.51 (0.49 to 0.54) | Δ Net BRET |
| | | | | GRK4 | $EC_{50}$ | 1.5e-5 (1.2e-5 to 2.0e-5) | M |
| | | | | | Top | 0.51 (0.49 to 0.54) | Δ Net BRET |
| | | | | GRK5 | $EC_{50}$ | 7.6e-6 (6.2e-6 to 9.2e-6) | M |
| | | | | | Top | 0.45 (0.43 to 0.47) | Δ Net BRET |
| | | | | GRK6 | $EC_{50}$ | 1.2e-5 (9.0e-6 to 1.7e-5) | M |
| | | | | | Top | 0.40 (0.37 to 0.42) | Δ Net BRET |
| | | Effect of GRK overexpression on SR142948A-induced activation of β-arrestin | | pcDNA | $EC_{50}$ | 1.4e-7 (4.6e-9 to 4.4e-6) | M |
| | | | | | Top | 0.013 (0.0098 to 0.015) | Δ Net BRET |
| | | | | GRK2 | $EC_{50}$ | ND | M |
| | | | | | Top | ND | Δ Net BRET |
| | | | | GRK3 | $EC_{50}$ | 2.6e-6 (2.0e-7 to 3.5e-5) | M |
| | | | | | Top | 0.016 (0.011 to 0.022) | Δ Net BRET |
| | | | | GRK4 | $EC_{50}$ | 3.3e-4 (1.0e-5 to 0.011) | M |
| | | | | | Top | 0.043 (-0.036 to 0.12) | Δ Net BRET |
| | | | | GRK5 | $EC_{50}$ | 4.8e-4 (7.3e-6 to 0.031) | M |
| | | | | | Top | 0.073 (-0.11 to 0.25) | Δ Net BRET |
| | | | | GRK6 | $EC_{50}$ | 6.7e-7 (3.2e-8 to 1.4e-5) | M |
| | | | | | Top | 0.013 (0.0090 to 0.018) | Δ Net BRET |
| **2** | **F** | Kinetics of SBI-553-induced β-arrestin2 recruitment with or without GRK2 overexpression | | 3 μM SBI-553 | Half-time | 13 (12 to 14) | Minutes |
| | | | | 3 μM SBI-553 | Plateau | 0.052 (0.050 to 0.055) | Δ Net BRET |
| | | | | 3 μM SBI-553 + GRK2 | Half-time | 5.3 (5.2 to 5.4) | Minutes |
| | | | | 3 μM SBI-553 + GRK2 | Plateau | 0.20 (0.20 to 0.20) | Δ Net BRET |
| | | | | 30 μM SBI-553 | Half-time | 6.4 (6.2 to 6.5) | Minutes |

| Fig | Panel | Description | N | Condition | Parameter | Mean (95% CI) | Units |
|---|---|---|---|---|---|---|---|
| | | Kinetics of SBI-553-induced β-arrestin2 recruitment with or without GRK2 overexpression | | 30 µM SBI-553 | Plateau | 0.27 (0.27 to 0.28) | Δ Net BRET |
| | | | | 30 µM SBI-553 + GRK2 | Half-time | 1.8 (1.7 to 1.8) | Minutes |
| | | | | 30 µM SBI-553 + GRK2 | Plateau | 0.33 (0.32 to 0.33) | Δ Net BRET |
| **2** | **G** | Effect of Compound 101 on ligand-induced activation of β-arrestin | | NT - Vehicle | $EC_{50}$ | 5.5e-9 (4.1e-9 to 7.2e-9) | M |
| | | | | | Top | 0.36 (0.35 to 0.37) | Δ Net BRET |
| | | | | NT - Compound 101 | $EC_{50}$ | 8.5e-9 (6.4e-9 to 1.1e-8) | M |
| | | | | | Top | 0.28 (0.27 to 0.29) | Δ Net BRET |
| | | | | SBI-553 - Vehicle | $EC_{50}$ | 5.5e-5 (4.1e-5 to 7.3e-5) | M |
| | | | | | Top | 0.44 (0.40 to 0.48) | Δ Net BRET |
| | | | | SBI-553 - Compound 101 | $EC_{50}$ | 1.5e-4 (1.0e-4 to 2.0e-4) | M |
| | | | | | Top | 0.34 (0.29 to 0.39) | Δ Net BRET |
| | | | | SR142948A - Vehicle | $EC_{50}$ | 1.0e-5 (1.0e-6 to 1.0e-4) | M |
| | | | | | Top | 0.018 (0.012 to 0.024) | Δ Net BRET |
| | | | | SR142948A - Compound 101 | $EC_{50}$ | 1.0e-4 (1.2e-5 to 8.5e-4) | M |
| | | | | | Top | 0.027 (0.0086 to 0.045) | Δ Net BRET |
| **2** | **H** | Effect of GRK2 K220R on ligand-induced activation of β-arrestin2 | | NT - Vehicle | $EC_{50}$ | 9.1e-9 (6.9e-9 to 1.2e-8) | M |
| | | | | | Top | 0.38 (0.36 to 0.39) | Δ Net BRET |
| | | | | NT - GRK2 K220R | $EC_{50}$ | 3.9e-9 (2.7e-9 to 5.6e-9) | M |
| | | | | | Top | 0.21 (0.20 to 0.22) | Δ Net BRET |
| | | | | SBI-553 - Vehicle | $EC_{50}$ | 3.9e-5 (2.6e-5 to 5.8e-5) | M |
| | | | | | Top | 0.39 (0.35 to 0.44) | Δ Net BRET |
| | | | | SBI-553 - GRK2 K220R | $EC_{50}$ | 6.5e-6 (2.0e-6 to 2.1e-5) | M |
| | | | | | Top | 0.11 (0.079 to 0.14) | Δ Net BRET |
| | | | | SR142948A - Vehicle | $EC_{50}$ | 5.7e-5 (4.1e-6 to 7.9e-4) | M |
| | | | | | Top | 0.023 (0.0097 to 0.036) | Δ Net BRET |
| | | | | SR142948A - GRK2 K220R | $EC_{50}$ | 5.4e-5 (2.3e-6 to 0.0013) | M |
| | | | | | Top | 0.052 (0.015 to 0.089) | Δ Net BRET |
| **2** | **I** | Effect of NT-induced activation of β-arrestin2 in GRK-null vs Parental HEK293 cells | | Parental HEK293 cells | $EC_{50}$ | 4.5e-9 (3.3e-9 to 6.0e-9) | M |
| | | | | | Top | 0.21 (0.20 to 0.21) | Δ Net BRET |
| | | | | GRK2/3-null HEK293 cells | $EC_{50}$ | 1.1e-8 (8.3e-9 to 1.5e-8) | M |
| | | | | | Top | 0.14 (0.14 to 0.15) | Δ Net BRET |
| | | | | GRK5/6-null HEK293 cells | $EC_{50}$ | 4.7e-9 (3.8e-9 to 5.8e-9) | M |
| | | | | | Top | 0.21 (0.20 to 0.21) | Δ Net BRET |
| | | | | GRK2/3/5/6-null HEK293 cells | $EC_{50}$ | 2.2e-8 (1.1e-8 to 4.4e-8) | M |
| | | | | | Top | 0.047 (0.043 to 0.054) | Δ Net BRET |
| | | Effect of SBI-553-induced activation of β-arrestin2 in GRK-null vs Parental HEK293 cells | | Parental HEK293 cells | $EC_{50}$ | 1.5e-5 (1.3e-5 to 1.6e-5) | M |
| | | | | | Top | 0.33 (0.31 to 0.34) | Δ Net BRET |
| | | | | GRK2/3-null HEK293 cells | $EC_{50}$ | 1.1e-5 (9.4e-6 to 1.3e-5) | M |
| | | | | | Top | 0.17 (0.16 to 0.18) | Δ Net BRET |
| | | | | GRK5/6-null HEK293 cells | $EC_{50}$ | 1.4e-5 (1.3e-5 to 1.5e-5) | M |
| | | | | | Top | 0.30 (0.29 to 0.31) | Δ Net BRET |

| Fig | Panel | Description | N | Condition | Parameter | Mean (95% CI) | Units |
|---|---|---|---|---|---|---|---|
| | | | | GRK2/3/5/6-null HEK293 cells | $EC_{50}$ | 3.0e-5 (2.2e-5 to 1.6e-4) | M |
| | | | | | Top | 0.074 (0.063 to 0.17) | Δ Net BRET |
| **2** | **J** | Illustration | | | | | |
| **2** | **K** | GRK2 BRET1 Optimization | 3 | NT | Half-time | 0.81 (0.54 to 1.2) | Minutes |
| | | | | | Plateau | 0.13 (0.12 to 0.14) | -Δ Net BRET |
| | | | | SBI-553 | Half-time | 0.92 (0.45 to 1.8) | Minutes |
| | | | | | Plateau | 0.15 (0.14 to 0.17) | -Δ Net BRET |
| **2** | **L** | Illustration | | | | | |
| **2** | **M** | NTSR1 ligand-induced activation of GRK2 | 3 | NT | $EC_{50}$ | 4.7e-9 (3.9e-9 to 5.7e-9) | M |
| | | | | | Top | 0.20 (0.20 to 0.21) | -Δ Net BRET |
| | | | | SBI-553 | $EC_{50}$ | 4.4e-5 (3.6e-5 to 5.5e-5) | M |
| | | | | | Top | 0.34 (0.32 to 0.36) | -Δ Net BRET |
| | | | | SR142948A | $EC_{50}$ | ND | M |
| | | | | | Top | ND | -Δ Net BRET |
| | | | | SR48692 | $EC_{50}$ | 0.0027 (1.3e-11 to 5.8e+5) | M |
| | | | | | Top | 0.13 (-2.0 to 2.3) | -Δ Net BRET |
| **2** | **N** | Effect of SR142948A on NT-induced activation of GRK2 | 3 | 0 µM SR142948A | $EC_{50}$ | 3.7e-9 (2.3e-9 to 6.1e-9) | M |
| | | | | | Top | 0.22 (0.20 to 0.23) | Δ Net BRET |
| | | | | 10 nM SR142948A | $EC_{50}$ | 2.5e-8 (1.5e-8 to 4.1e-8) | M |
| | | | | | Top | 0.20 (0.19 to 0.21) | Δ Net BRET |
| | | | | 100 nM SR142948A | $EC_{50}$ | 2.1e-7 (1.2e-7 to 3.7e-7) | M |
| | | | | | Top | 0.18 (0.16 to 0.20) | Δ Net BRET |
| | | | | 1 µM SR142948A | $EC_{50}$ | 3.2e-7 (1.5e-7 to 6.9e-7) | M |
| | | | | | Top | 0.17 (0.15 to 0.19) | Δ Net BRET |
| | | | | 10 µM SR142948A | $EC_{50}$ | 6.9e-5 (3.2e-10 to 15) | M |
| | | | | | Top | 0.54 (-5.1 to 6.2) | Δ Net BRET |
| | | | | 100 µM SR142948A | $EC_{50}$ | 3.6e-6 (2.3e-8 to 5.5e-4) | M |
| | | | | | Top | 0.036 (0.0056 to 0.066) | Δ Net BRET |
| **2** | **O** | Effect of SR142948A on SBI-553-induced activation of GRK2 | | 0 µM SR142948A | $EC_{50}$ | 2.0e-5 (1.6e-5 to 2.6e-5) | M |
| | | | | | Top | 0.27 (0.25 to 0.28) | Δ Net BRET |
| | | | | 10 nM SR142948A | $EC_{50}$ | 3.8e-5 (3.0e-5 to 4.7e-5) | M |
| | | | | | Top | 0.28 (0.26 to 0.30) | Δ Net BRET |
| | | | | 100 nM SR142948A | $EC_{50}$ | 3.5e-5 (2.7e-5 to 4.4e-5) | M |
| | | | | | Top | 0.25 (0.24 to 0.27) | Δ Net BRET |
| | | | | 1 µM SR142948A | $EC_{50}$ | 3.7e-5 (2.9e-5 to 4.7e-5) | M |
| | | | | | Top | 0.25 (0.24 to 0.27) | Δ Net BRET |
| | | | | 10 µM SR142948A | $EC_{50}$ | 4.9e-5 (3.9e-5 to 6.3e-5) | M |
| | | | | | Top | 0.27 (0.25 to 0.29) | Δ Net BRET |
| | | | | 100 µM SR142948A | $EC_{50}$ | 5.0e-5 (3.7e-5 to 6.8e-5) | M |
| | | | | | Top | 0.26 (0.24 to 0.28) | Δ Net BRET |
| **2** | **P** | Effect of SR48692 on SBI-553-induced activation of GRK2 | | 0 µM SR48692 | $EC_{50}$ | 1.9e-5 (1.5e-5 to 2.5e-5) | M |
| | | | | | Top | 0.32 (0.30 to 0.34) | Δ Net BRET |
| | | | | 100 nM SR48692 | $EC_{50}$ | 2.6e-5 (1.9e-5 to 3.6e-5) | M |
| | | | | | Top | 0.30 (0.28 to 0.32) | Δ Net BRET |
| | | | | 1 µM SR48692 | $EC_{50}$ | 2.7e-5 (2.0e-5 to 3.7e-5) | M |

| Fig | Panel | Description | N | Condition | Parameter | Mean (95% CI) | Units |
|---|---|---|---|---|---|---|---|
| | | | | | Top | 0.30 (0.28 to 0.32) | Δ Net BRET |
| | | | | 10 µM SR48692 | $EC_{50}$ | 3.1e-5 (2.4e-5 to 4.1e-5) | M |
| | | | | | Top | 0.31 (0.29 to 0.33) | Δ Net BRET |
| | | | | 30 µM SR48692 | $EC_{50}$ | 2.1e-5 (1.6e-5 to 2.7e-5) | M |
| | | | | | Top | 0.30 (0.28 to 0.31) | Δ Net BRET |
| | | | | 100 µM SR48692 | $EC_{50}$ | 1.8e-5 (1.4e-5 to 2.2e-5) | M |
| | | | | | Top | 0.30 (0.29 to 0.32) | Δ Net BRET |
| **2** | **Q** | Effect of SBI-553 on NT-induced activation of GRK2 | | 0 µM SBI-553 | $EC_{50}$ | 7.9e-9 (4.5e-9 to 1.4e-8) | M |
| | | | | | Top | 0.19 (0.18 to 0.21) | Δ Net BRET |
| | | | | 30 nM SBI-553 | $EC_{50}$ | 6.6e-9 (4.2e-9 to 1.0e-8) | M |
| | | | | | Top | 0.22 (0.21 to 0.24) | Δ Net BRET |
| | | | | 300 nM SBI-553 | $EC_{50}$ | 6.0e-9 (3.6e-9 to 1.0e-8) | M |
| | | | | | Top | 0.25 (0.23 to 0.26) | Δ Net BRET |
| | | | | 1 µM SBI-553 | $EC_{50}$ | 4.7e-9 (2.5e-9 to 9.0e-9) | M |
| | | | | | Top | 0.25 (0.24 to 0.27) | Δ Net BRET |
| | | | | 3 µM SBI-553 | $EC_{50}$ | 4.5e-9 (2.1e-9 to 9.9e-9) | M |
| | | | | | Top | 0.26 (0.24 to 0.27) | Δ Net BRET |
| | | | | 30 µM SBI-553 | $EC_{50}$ | 5.9e-9 (8.8e-10 to 3.9e-8) | M |
| | | | | | Top | 0.29 (0.27 to 0.31) | Δ Net BRET |

CI, confidence interval; NT, neurotensin; SBI-553, SBI-0654553; EC50, half-maximal effective concentration; ND, not defined

**Table S3. Curve parameters and statistical comparisons presented in Figure 3 – Supporting Figure 3.**

| Fig | Panel | Description | N | Condition | Parameter | Mean (95% CI) | Units |
|---|---|---|---|---|---|---|---|
| **3** | **A** | Effect of NT-induced activation of GRK2 in ΔGq/11-null vs Parental HEK293 cells | 3 | Parental HEK293 cells | $EC_{50}$ | 1.0e-8 (6.9e-9 to 1.4e-8) | M |
| | | | | | Top | 0.090 (0.086 to 0.095) | -Δ Net BRET |
| | | | | ΔGq/11-null HEK293 cells | $EC_{50}$ | 6.9e-9 (4.5e-9 to 1.1e-8) | M |
| | | | | | Top | 0.080 (0.075 to 0.084) | -Δ Net BRET |
| | | Effect of SBI-553-induced activation of GRK2 in ΔGq/11-null vs Parental HEK293 cells | 3 | Parental HEK293 cells | $EC_{50}$ | 1.3e-5 (8.9e-6 to 1.8e-5) | M |
| | | | | | Top | 0.21 (0.20 to 0.22) | Δ Net BRET |
| | | | | ΔGq/11-null HEK293 cells | $EC_{50}$ | 1.5e-5 (1.1e-5 to 2.0e-5) | M |
| | | | | | Top | 0.22 (0.20 to 0.23) | Δ Net BRET |
| | | Effect of NT-induced activation of GRK2 in ΔGi/o-null vs Parental HEK293 cells | 3 | Parental HEK293 cells | $EC_{50}$ | 3.8e-9 (2.7e-9 to 5.4e-9) | M |
| | | | | | Top | 0.080 (0.076 to 0.083) | Δ Net BRET |
| | | | | ΔGi/o-null HEK293 cells | $EC_{50}$ | 4.6e-9 (2.9e-9 to 7.0e-9) | M |
| | | | | | Top | 0.064 (0.061 to 0.068) | Δ Net BRET |
| | | Effect of SBI-553-induced activation of GRK2 in ΔGi/o-null vs Parental HEK293 cells | 3 | Parental HEK293 cells | $EC_{50}$ | 3.2e-5 (1.8e-5 to 1.9e-4) | M |
| | | | | | Top | 0.28 (0.23 to 0.42) | -Δ Net BRET |
| | | | | ΔGi/o-null HEK293 cells | $EC_{50}$ | 3.4e-5 (1.8e-5 to 3.8e-4) | M |
| | | | | | Top | 0.26 (0.22 to 0.46) | -Δ Net BRET |
| | | Effect of NT-induced activation of GRK2 in ΔG6-null vs Parental HEK293 cells | 3 | Parental HEK293 cells | $EC_{50}$ | 4.6e-9 (3.5e-9 to 6.0e-9) | M |
| | | | | | Top | 0.074 (0.072 to 0.077) | Δ Net BRET |
| | | | | ΔG6-null HEK293 cells | $EC_{50}$ | 5.6e-9 (3.8e-9 to 8.0e-9) | M |
| | | | | | Top | 0.056 (0.054 to 0.059) | Δ Net BRET |
| | | Effect of SBI-553-induced activation of GRK2 in ΔG6-null vs Parental HEK293 cells | 3 | Parental HEK293 cells | $EC_{50}$ | 1.2e-5 (8.1e-6 to 1.7e-5) | M |
| | | | | | Top | 0.22 (0.21 to 0.24) | Δ Net BRET |
| | | | | ΔG6-null HEK293 cells | $EC_{50}$ | 9.5e-6 (7.2e-6 to 1.3e-5) | M |
| | | | | | Top | 0.21 (0.20 to 0.22) | Δ Net BRET |
| **3** | **B** | Effect of NT-induced activation of β-arrestin2 in ΔGq/11-null vs Parental HEK293 cells | 3 | Parental HEK293 cells | $EC_{50}$ | 8.3e-9 (5.8e-9 to 1.2e-8) | M |
| | | | | | Top | 0.15 (0.14 to 0.16) | -Δ Net BRET |
| | | | | ΔGq/11-null HEK293 cells | $EC_{50}$ | 8.8e-9 (6.0e-9 to 1.3e-8) | M |
| | | | | | Top | 0.12 (0.11 to 0.13) | -Δ Net BRET |
| | | Effect of SBI-553-induced activation of β-arrestin2 in ΔGq/11-null vs Parental HEK293 cells | 3 | Parental HEK293 cells | $EC_{50}$ | 3.5e-5 (2.9e-5 to 4.1e-5) | M |
| | | | | | Top | 0.40 (0.39 to 0.42) | Δ Net BRET |
| | | | | ΔGq/11-null HEK293 cells | $EC_{50}$ | 2.5e-5 (2.2e-5 to 3.0e-5) | M |
| | | | | | Top | 0.39 (0.38 to 0.41) | Δ Net BRET |
| | | Effect of NT-induced activation of β-arrestin2 in ΔGi/o- | 3 | Parental HEK293 cells | $EC_{50}$ | 5.6e-9 (4.0e-9 to 7.9e-9) | M |
| | | | | | Top | 0.14 (0.13 to 0.15) | Δ Net BRET |

| Fig | Panel | Description | N | Condition | Parameter | Mean (95% CI) | Units |
|---|---|---|---|---|---|---|---|
| | | null vs Parental HEK293 cells | | ΔGi/o-null HEK293 cells | $EC_{50}$ | 6.9e-9 (4.8e-9 to 9.6e-9) | M |
| | | | | | Top | 0.11 (0.11 to 0.12) | Δ Net BRET |
| | | Effect of SBI-553-induced activation of β-arrestin2 in ΔGi/o-null vs Parental HEK293 cells | 3 | Parental HEK293 cells | $EC_{50}$ | 3.4e-5 (2.8e-5 to 4.3e-5) | M |
| | | | | | Top | 0.40 (0.37 to 0.44) | -Δ Net BRET |
| | | | | ΔGi/o-null HEK293 cells | $EC_{50}$ | 2.3e-5 (2.0e-5 to 2.6e-5) | M |
| | | | | | Top | 0.34 (0.32 to 0.35) | -Δ Net BRET |
| | | Effect of NT-induced activation of β-arrestin2 in ΔG6-null vs Parental HEK293 cells | 3 | Parental HEK293 cells | $EC_{50}$ | 4.3e-9 (3.6e-9 to 5.1e-9) | M |
| | | | | | Top | 0.13 (0.13 to 0.14) | Δ Net BRET |
| | | | | ΔG6-null HEK293 cells | $EC_{50}$ | 7.6e-9 (5.6e-9 to 9.6e-9) | M |
| | | | | | Top | 0.070 (0.067 to 0.074) | Δ Net BRET |
| | | Effect of SBI-553-induced activation of β-arrestin2 in ΔG6-null vs Parental HEK293 cells | 3 | Parental HEK293 cells | $EC_{50}$ | 1.2e-5 (8.8e-6 to 2.2e-5) | M |
| | | | | | Top | 0.33 (0.29 to 0.41) | Δ Net BRET |
| | | | | ΔG6-null HEK293 cells | $EC_{50}$ | 9.3e-6 (6.7e-6 to 1.5e-5) | M |
| | | | | | Top | 0.32 (0.28 to 0.38) | Δ Net BRET |
| **3** | **C** | Illustration | | | | | |
| **3** | **D** | Effect of PTX-on NT-induced activation of β-arrestin2 in ΔG6-null vs Parental HEK293 cells | 3 | Vehicle | $EC_{50}$ | 4.8e-9 (3.6e-9 to 6.3e-9) | M |
| | | | | | Top | 0.097 (0.094 to 0.10) | Δ Net BRET |
| | | | | PTX | $EC_{50}$ | 4.9e-9 (3.7e-9 to 6.4e-9) | M |
| | | | | | Top | 0.090 (0.087 to 0.093) | Δ Net BRET |
| | | Effect of PTX-on SBI-553-induced activation of β-arrestin2 in ΔG6-null vs Parental HEK293 cells | 3 | Vehicle | $EC_{50}$ | 2.0e-5 (1.8e-5 to 2.1e-5) | M |
| | | | | | Top | 0.32 (0.31 to 0.32) | Δ Net BRET |
| | | | | PTX | $EC_{50}$ | 1.8e-5 (1.7e-5 to 2.0e-5) | M |
| | | | | | Top | 0.30 (0.30 to 0.31) | Δ Net BRET |
| **3** | **E** | Illustration | | | | | |
| **3** | **F** | Effect of V661 truncated GRK2 on NT-induced activation of GRK2 | 3 | WT | $EC_{50}$ | 4.7e-9 (4.0e-9 to 5.5e-9) | M |
| | | | | | Top | 0.21 (0.20 to 0.21) | Δ Net BRET |
| | | | | V661 Truncated GRK2 | $EC_{50}$ | 5.5e-9 (4.4e-9 to 6.8e-9) | M |
| | | | | | Top | 0.20 (0.19 to 0.20) | Δ Net BRET |
| | | Effect of V661 truncated GRK2 on SBI-553-induced activation of GRK2 | | WT | $EC_{50}$ | 2.5e-5 (2.0e-5 to 3.1e-5) | M |
| | | | | | Top | 0.33 (0.31 to 0.35) | Δ Net BRET |
| | | | | V661 Truncated GRK2 | $EC_{50}$ | 3.3e-5 (2.6e-5 to 4.1e-5) | M |
| | | | | | Top | 0.35 (0.33 to 0.37) | Δ Net BRET |
| **3** | **G** | Illustration | | | | | |
| **3** | **H** | Gel electrophoresis image | | | | | |
| **3** | **I** | Effect of Gβγ on NT-induced phosphorylation of NTSR1 | | NT | Half-time | ND | Minutes |
| | | | | | Plateau | ND | Δ Net BRET |
| | | Effect of Gβγ on SBI-553-induced phosphorylation of NTSR1 | | SBI-553 | Half-time | 4.6 (3.1 to 6.9) | Minutes |
| | | | | | Plateau | 0.65 (0.59 to 0.71) | Δ Net BRET |

CI, confidence interval; NT, neurotensin; SBI-553, SBI-0654553; EC50, half-maximal effective concentration; PTX, pertussis toxin; ND, not defined

### Table S4. Curve parameters and statistical comparisons presented in Figure 4 – Supporting Figure 4.

| Fig | Panel | Description | N | Condition | Parameter | Mean (95% CI) | Units |
|---|---|---|---|---|---|---|---|
| **4** | **A** | Western blot analysis of ERK activation by NT and SBI-553 in HEK293T cells | | | | | |
| **4** | **B** | Western blot analysis of ERK activation by NT in HEK293 parental and ΔG6 KO cells | | | | | |
| **4** | **C** | Illustration of internalization assay | | | | | |
| **4** | **D** | Effect of NT on NTSR1 internalization in ΔGRK2/3/5/6-null cells | 3 | Parental | $EC_{50}$ | 1.1e-8 (5.8e-9 to 2.3e-8) | M |
| | | | | | Bottom | -0.45 (-0.49 to -0.41) | Δ Net BRET |
| | | | | ΔGRK2/3/5/6 KO cells | $EC_{50}$ | 4.8e-9 (6.5e-11 to ND) | M |
| | | | | | Bottom | -0.095 (ND to -0.060) | Δ Net BRET |
| | | | | ΔGRK2/3/5/6 KO cells + GRK2 | $EC_{50}$ | 6.4e-9 (3.9e-9 to 1.0e-8) | M |
| | | | | | Bottom | -0.63 (-0.67 to -0.59) | Δ Net BRET |
| **4** | **E** | Effect of NT on NTSR1 internalization in β-arrestin1/2-null cells | 3 | Parental | $EC_{50}$ | 9.7e-9 (5.6e-9 to 1.7e-8) | M |
| | | | | | Bottom | -0.40 (-0.43 to -0.37) | Δ Net BRET |
| | | | | β-arr1/2 KO cells | $EC_{50}$ | 1.6e-5 (ND) | M |
| | | | | | Bottom | -0.13 (ND to -0.0036) | Δ Net BRET |
| | | | | β-arr1/2 KO cells + β-arr1/2 | $EC_{50}$ | 2.3e-9 (1.6e-9 to 3.4e-9) | M |
| | | | | | Bottom | -0.65 (-0.68 to -0.62) | Δ Net BRET |
| **4** | **F** | Effect of NT on NTSR1 internalization in ΔG6-null cells | 3 | Parental | $EC_{50}$ | 9.8e-9 (6.7e-9 to 1.5e-8) | M |
| | | | | | Bottom | -0.34 (-0.37 to -0.32) | Δ Net BRET |
| | | | | ΔGsix KO cells | $EC_{50}$ | 1.6e-8 (1.2e-8 to 2.4e-8) | M |
| | | | | | Bottom | -0.41 (-0.43 to -0.38) | Δ Net BRET |
| **4** | **G** | Effect of SBI-553 on NTSR1 internalization in ΔGRK2/3/5/6-null cells | 3 | Parental | Bottom | -0.31 (-0.40 to -0.22) | Δ Net BRET |
| | | | | GRK2/3/5/6 KO cells | Bottom | 0.0033 (-0.089 to 0.083) | Δ Net BRET |
| | | | | GRK2/3/5/6 KO cells + GRK2 | Bottom | -0.42 (-0.50 to -0.34) | Δ Net BRET |
| **4** | **H** | Effect of SBI-553 on NTSR1 internalization in β-arrestin1/2-null cells | 3 | Parental | Bottom | -0.12 (-0.32 to -0.021) | Δ Net BRET |
| | | | | β-arr1/2 KO cells | Bottom | -2.0e-4 (-0.11 to 0.087) | Δ Net BRET |
| | | | | β-arr1/2 KO cells + β-arr1/2 | Bottom | -0.37 (-0.50 to -0.14) | Δ Net BRET |
| **4** | **I** | Effect of SBI-553 on NTSR1 internalization in ΔG6-null cells | 3 | Parental | Bottom | -0.086 (-0.16 to 0.0051) | Δ Net BRET |
| | | | | ΔGsix KO cells | Bottom | -0.098 (-0.14 to -0.055) | Δ Net BRET |
| **4** | **J** | Effect of SBI-553 on NT-induced internalization of NTSR1 in HEK293T cells | | 0 µM SBI-553 | $EC_{50}$ | 1.2e-8 (7.2e-9 to 2.0e-8) | M |
| | | | | | Bottom | -0.39 (-0.42 to -0.36) | Δ Net BRET |
| | | | | 300 nM SBI-553 | $EC_{50}$ | 3.3e-9 (1.5e-9 to 7.4e-9) | M |
| | | | | | Bottom | -0.38 (-0.41 to -0.34) | Δ Net BRET |
| | | | | 1 µM SBI-553 | $EC_{50}$ | 3.1e-9 (1.8e-9 to 5.6e-9) | M |
| | | | | | Bottom | -0.42 (-0.45 to -0.39) | Δ Net BRET |
| | | | | 3 µM SBI-553 | $EC_{50}$ | 2.0e-9 (8.6e-10 to 4.6e-9) | M |
| | | | | | Bottom | -0.43 (-0.48 to -0.39) | Δ Net BRET |
| | | | | 10 µM SBI-553 | $EC_{50}$ | 2.5e-9 (1.6e-9 to 4.0e-9) | M |
| | | | | | Bottom | -0.45 (-0.47 to -0.43) | Δ Net BRET |
| | | | | 30 µM SBI-553 | $EC_{50}$ | 1.1e-9 (4.0e-10 to 3.4e-9) | M |
| | | | | | Bottom | -0.42 (-0.44 to -0.39) | Δ Net BRET |
| **4** | K | Illustration | | | | | |
| **4** | **L** | Western blot analysis of NTSR1 degradation by NT and SBI-553 in HEK293T and ΔG6 cells | | | | | |
| **4** | **M** | Illustration of the downstream consequences of G protein independent β-arrestin recruitment to the NTSR1 | | | | | |

| Fig | Panel | Description | N | Condition | Parameter | Mean (95% CI) | Units |
|---|---|---|---|---|---|---|---|

CI, confidence interval; NT, neurotensin; SBI-553, SBI-0654553; $EC_{50}$, half-maximal effective concentration; ND, not defined

### Table S5. Curve parameters and statistical comparisons presented in Figure 5 – Supporting Figure 5.

| Fig | Panel | Description | N | Condition | Parameter | Mean (95% CI) | Units |
|---|---|---|---|---|---|---|---|
| **5** | **A** | Illustration | | | | | |
| **5** | **B** | Illustration | | | | | |
| **5** | **C** | Illustration | | | | | |
| **5** | **D** | Illustration | | | | | |
| **5** | **E** | Effect of NT-induced activation of GRK2 Glu5 point mutants | | WT | $EC_{50}$ | 9.4e-9 (8.1e-9 to 1.1e-8) | M |
| | | | | E5I | $EC_{50}$ | 2.6e-8 (2.2e-8 to 3.1e-8) | M |
| | | | | E5V | $EC_{50}$ | 2.7e-8 (2.2e-8 to 3.2e-8) | M |
| | | | | E5A | $EC_{50}$ | 1.4e-8 (1.2e-8 to 1.8e-8) | M |
| | | Effect of SBI-553-induced activation of GRK2 Glu5 point mutants | | WT | $EC_{50}$ | 4.5e-6 (4.1e-6 to 5.0e-6) | M |
| | | | | E5I | $EC_{50}$ | 8.4e-6 (7.4e-6 to 9.7e-6) | M |
| | | | | E5V | $EC_{50}$ | 6.6e-6 (5.7e-6 to 7.7e-6) | M |
| | | | | E5A | $EC_{50}$ | 1.0e-5 (8.5e-6 to 1.2e-5) | M |
| **5** | **F** | Illustration | | | | | |
| **5** | **G** | Illustration | | | | | |
| **5** | **H** | Effect of NT-induced activation of GRK2 Leu4 point mutants | | WT | $EC_{50}$ | 9.4e-9 (8.1e-9 to 1.1e-8) | M |
| | | | | L4V | $EC_{50}$ | 1.2e-8 (1.1e-8 to 1.3e-8) | M |
| | | | | L4A | $EC_{50}$ | 1.1e-8 (8.0e-9 to 1.4e-8) | M |
| | | Effect of SBI-553-induced activation of GRK2 Leu4 point mutants | | WT | $EC_{50}$ | 4.5e-6 (4.1e-6 to 5.0e-6) | M |
| | | | | L4V | $EC_{50}$ | 1.0e-5 (8.8e-6 to 1.2e-5) | M |
| | | | | L4A | $EC_{50}$ | 2.3e-5 (1.9e-5 to 2.8e-5) | M |
| **5** | **I** | Illustration | | | | | |
| **5** | **J** | Illustration | | | | | |
| **5** | **K** | Illustration | | | | | |
| **5** | **L** | NT-induced activation of GRK5 | | Vehicle | $EC_{50}$ | 1.0e-7 (8.0e-9 to ND) | M |
| | | | | | Bottom | -0.015 (ND to -0.011) | Δ Net BRET |
| | | | | NT | $EC_{50}$ | 5.2e-9 (3.2e-9 to 8.3e-9) | M |
| | | | | | Bottom | -0.086 (-0.091 to -0.080) | Δ Net BRET |
| | | SBI-553-induced activation of GRK5 | | Vehicle | $EC_{50}$ | 2.5e-5 (ND) | M |
| | | | | | Bottom | -0.0080 (ND to -9.8e-4) | Δ Net BRET |
| | | | | SBI-553 | $EC_{50}$ | 1.3e-6 (6.1e-7 to 2.8e-6) | M |
| | | | | | Bottom | -0.058 (-0.067 to -0.050) | Δ Net BRET |
| | | Effect of 30 µM SBI-553 on NT-induced activation of GRK5 | | Vehicle | $EC_{50}$ | 4.2e-9 (2.4e-9 to 7.2e-9) | M |
| | | | | | Bottom | -0.087 (-0.092 to -0.081) | Δ Net BRET |
| | | | | SBI-553 | $EC_{50}$ | 7.8e-7 (3.6e-9 to ND) | M |
| | | | | | Bottom | -0.064 (ND to -0.057) | Δ Net BRET |
| **5** | **M** | NT-induced activation of GRK6 | | Vehicle | $EC_{50}$ | 0.28 (ND) | M |
| | | | | | Bottom | ND | Δ Net BRET |
| | | | | NT | $EC_{50}$ | 7.4e-9 (4.8e-9 to 1.1e-8) | M |
| | | | | | Bottom | -0.076 (-0.080 to -0.071) | Δ Net BRET |
| | | SBI-553-induced activation of GRK6 | | Vehicle | $EC_{50}$ | ND | M |
| | | | | | Bottom | -0.0023 (ND) | Δ Net BRET |

| Fig | Panel | Description | N | Condition | Parameter | Mean (95% CI) | Units |
|---|---|---|---|---|---|---|---|
| | | | | SBI-553 | $EC_{50}$ | 1.4e-7 (5.7e-8 to 3.3e-7) | M |
| | | | | | Bottom | -0.039 (-0.044 to -0.035) | Δ Net BRET |
| | | Effect of 30 µM SBI-553 on NT-induced activation of GRK6 | | Vehicle | $EC_{50}$ | 4.4e-9 (2.4e-9 to 8.0e-9) | M |
| | | | | | Bottom | -0.056 (-0.060 to -0.052) | Δ Net BRET |
| | | | | SBI-553 | $EC_{50}$ | 1.5e-16 (ND) | M |
| | | | | | Bottom | -0.022 (-0.026 to -0.019) | Δ Net BRET |

CI, confidence interval; NT, neurotensin; SBI-553, SBI-0654553; $EC_{50}$, half-maximal effective concentration; ND, not defined

### Table S6. Curve parameters and statistical comparisons presented in Figure 7 – Supporting Figure 7.

| Fig | Panel | Description | N | Condition | Parameter | Mean (95% CI) | Units |
|---|---|---|---|---|---|---|---|
| **7** | **A** | Effect of SBI-analogs on GRK2 recruitment to NTSR1 | 3 | SBI-553 | $EC_{50}$ | 8.4e-6 (7.3e-6 to 9.5e-6) | M |
| | | | | | Top | 1.1e+2 (1.0e+2 to 1.1e+2) | Δ Net BRET |
| | | | | SBI-0657962 | $EC_{50}$ | 1.9e-5 (9.4e-6 to 3.9e-5) | M |
| | | | | | Top | 45 (30 to 60) | Δ Net BRET |
| | | | | SBI-1638384 | $EC_{50}$ | 8.0e-5 (5.9e-5 to 1.1e-4) | M |
| | | | | | Top | 1.2e+2 (1.0e+2 to 1.4e+2) | Δ Net BRET |
| | | | | SBI-0647347 | $EC_{50}$ | 1.5e-6 (1.4e-6 to 1.7e-6) | M |
| | | | | | Top | 87 (85 to 89) | Δ Net BRET |
| | | | | SBI-1639447 | $EC_{50}$ | 4.4e-5 (4.0e-9 to 0.48)† | M |
| | | | | | Top | 4.4 (-4.9 to 14) | Δ Net BRET |
| | | | | SBI-1638616 | $EC_{50}$ | 8.5e-4 (ND) | M |
| | | | | | Top | 1.1e+2 (-9.0e+2 to 1.1e+3) | Δ Net BRET |
| | | | | SBI-1639444 | $EC_{50}$ | 5.0e-6 (4.4e-6 to 5.7e-6) | M |
| | | | | | Top | 97 (94 to 1.0e+2) | Δ Net BRET |
| | | | | SBI-0646841 | $EC_{50}$ | 6.7e-6 (5.8e-6 to 7.6e-6) | M |
| | | | | | Top | 1.0e+2 (97 to 1.0e+2) | Δ Net BRET |
| | | | | SBI-1638921 | $EC_{50}$ | 2.1e-5 (1.0e-5 to 4.2e-5) | M |
| | | | | | Top | 25 (19 to 30) | Δ Net BRET |
| | | | | SBI-0657755 | $EC_{50}$ | 2.0e-5 (1.4e-5 to 3.0e-5) | M |
| | | | | | Top | 81 (65 to 97) | Δ Net BRET |
| | | | | SBI-1638391 | $EC_{50}$ | ND | M |
| | | | | | Top | ND | Δ Net BRET |
| | | | | SBI-0656022 | $EC_{50}$ | 6.7e-6 (5.9e-6 to 7.6e-6) | M |
| | | | | | Top | 1.0e+2 (96 to 1.0e+2) | Δ Net BRET |
| | | | | SBI-1639446 | $EC_{50}$ | ND | M |
| | | | | | Top | ND | Δ Net BRET |
| | | | | SBI-1639468 | $EC_{50}$ | ND | M |
| | | | | | Top | ND | Δ Net BRET |
| | | | | SBI-0647348 | $EC_{50}$ | 5.6e-6 (4.9e-6 to 6.4e-6) | M |
| | | | | | Top | 1.2e+2 (1.1e+2 to 1.2e+2) | Δ Net BRET |
| | | | | SBI-0654497 | $EC_{50}$ | 3.2e-6 (2.8e-6 to 3.6e-6) | M |
| | | | | | Top | 85 (83 to 87) | Δ Net BRET |
| | | | | SBI-1638886 | $EC_{50}$ | 8.5e-5 (1.6e-5 to 4.5e-4) | M |
| | | | | | Top | 24 (4.5 to 44) | Δ Net BRET |
| | | | | SBI-1639441 | $EC_{50}$ | 2.3e-5 (1.7e-5 to 3.1e-5) | M |
| | | | | | Top | 54 (48 to 60) | Δ Net BRET |
| | | Effect of SBI-analogs on β-arrestin2 recruitment to NTSR1 | 3 | SBI-553 | $EC_{50}$ | 1.5e-5 (1.3e-5 to 1.6e-5) | M |
| | | | | | Top | 1.1e+2 (1.1e+2 to 1.2e+2) | Δ Net BRET |
| | | | | SBI-0657962 | $EC_{50}$ | 3.7e-5 (3.2e-5 to 4.3e-5) | M |
| | | | | | Top | 1.2e+2 (1.1e+2 to 1.3e+2) | Δ Net BRET |
| | | | | SBI-1638384 | $EC_{50}$ | 5.6e-5 (4.3e-5 to 7.2e-5) | M |
| | | | | | Top | 97 (86 to 1.1e+2) | Δ Net BRET |
| | | | | SBI-0647347 | $EC_{50}$ | 2.0e-6 (1.9e-6 to 2.2e-6) | M |
| | | | | | Top | 1.1e+2 (1.1e+2 to 1.1e+2) | Δ Net BRET |
| | | | | SBI-1639447 | $EC_{50}$ | 0.0018 (ND) | M |
| | | | | | Top | 60 (-4.9e+3 to 5.0e+3) | Δ Net BRET |

| Fig | Panel | Description | N | Condition | Parameter | Mean (95% CI) | Units |
|---|---|---|---|---|---|---|---|
| | | | | SBI-1638616 | $EC_{50}$ | 0.0014 (ND) | M |
| | | | | | Top | 95 (-2.7e+3 to 2.9e+3) | Δ Net BRET |
| | | | | SBI-1639444 | $EC_{50}$ | 9.4e-6 (8.4e-6 to 1.1e-5) | M |
| | | | | | Top | 1.2e+2 (1.2e+2 to 1.2e+2) | Δ Net BRET |
| | | | | SBI-0646841 | $EC_{50}$ | 2.4e-5 (1.8e-5 to 3.2e-5) | M |
| | | | | | Top | 1.5e+2 (1.3e+2 to 1.7e+2) | Δ Net BRET |
| | | | | SBI-1638921 | $EC_{50}$ | ND | M |
| | | | | | Top | ND | Δ Net BRET |
| | | | | SBI-0657755 | $EC_{50}$ | 2.7e-5 (2.0e-5 to 3.6e-5) | M |
| | | | | | Top | 1.2e+2 (1.0e+2 to 1.4e+2) | Δ Net BRET |
| | | | | SBI-1638391 | $EC_{50}$ | 2.1e-4 (4.9e-6 to 0.0089) | M |
| | | | | | Top | 29 (-46 to 1.0e+2) | Δ Net BRET |
| | | | | SBI-0656022 | $EC_{50}$ | 1.1e-5 (9.6e-6 to 1.2e-5) | M |
| | | | | | Top | 1.2e+2 (1.1e+2 to 1.2e+2) | Δ Net BRET |
| | | | | SBI-1639446 | $EC_{50}$ | 5.9e-4 (ND) | M |
| | | | | | Top | 36 (-6.5e+2 to 7.2e+2) | Δ Net BRET |
| | | | | SBI-1639468 | $EC_{50}$ | ND | M |
| | | | | | Top | ND | Δ Net BRET |
| | | | | SBI-0647348 | $EC_{50}$ | 1.9e-5 (1.4e-5 to 2.4e-5) | M |
| | | | | | Top | 1.2e+2 (1.1e+2 to 1.4e+2) | Δ Net BRET |
| | | | | SBI-0654497 | $EC_{50}$ | 3.4e-6 (3.1e-6 to 3.8e-6) | M |
| | | | | | Top | 1.1e+2 (1.1e+2 to 1.1e+2) | Δ Net BRET |
| | | | | SBI-1638886 | $EC_{50}$ | 1.5e-4 (ND) | M |
| | | | | | Top | 9.2 (-42 to 60) | Δ Net BRET |
| | | | | SBI-1639441 | $EC_{50}$ | ND | M |
| | | | | | Top | ND | Δ Net BRET |
| | | Effect of SBI-analogs on NT-induced Gq antagonism | 3 | SBI-553 | $EC_{50}$ | 1.1e-6 (7.5e-7 to 1.6e-6) | M |
| | | | | | Bottom | 4.3 (-4.2 to 12) | Δ Net BRET |
| | | | | SBI-0657962 | $EC_{50}$ | 5.9e-6 (3.4e-6 to 1.1e-5) | M |
| | | | | | Bottom | 21 (3.2 to 34) | Δ Net BRET |
| | | | | SBI-1638384 | $EC_{50}$ | 7.0e-6 (2.0e-6 to 3.1e-5) | M |
| | | | | | Bottom | 48 (8.0 to 64) | Δ Net BRET |
| | | | | SBI-0647347 | $EC_{50}$ | 1.2e-6 (9.4e-7 to 1.7e-6) | M |
| | | | | | Bottom | -4.4 (-11 to 1.8) | Δ Net BRET |
| | | | | SBI-1639447 | $EC_{50}$ | 9.6e-14 (ND) | M |
| | | | | | Bottom | 1.0e+2 (1.0e+2 to 1.0e+2) | Δ Net BRET |
| | | | | SBI-1638616 | $EC_{50}$ | 2.2e-5 (ND) | M |
| | | | | | Bottom | 69 (ND) | Δ Net BRET |
| | | | | SBI-1639444 | $EC_{50}$ | 7.2e-7 (5.5e-7 to 9.3e-7) | M |
| | | | | | Bottom | 20 (16 to 24) | Δ Net BRET |
| | | | | SBI-0646841 | $EC_{50}$ | 1.7e-6 (6.9e-7 to 4.4e-6) | M |
| | | | | | Bottom | 20 (-0.68 to 35) | Δ Net BRET |
| | | | | SBI-1638921 | $EC_{50}$ | 1.3e-5 (8.5e-6 to 2.1e-5) | M |
| | | | | | Bottom | 29 (12 to 40) | Δ Net BRET |
| | | | | SBI-0657755 | $EC_{50}$ | 9.3e-6 (6.4e-6 to 1.5e-5) | M |
| | | | | | Bottom | -78 (-1.3e+2 to -47) | Δ Net BRET |
| | | | | SBI-1638391 | $EC_{50}$ | 1.1e-5 (ND) | M |
| | | | | | Bottom | 80 (ND) | Δ Net BRET |

| Fig | Panel | Description | N | Condition | Parameter | Mean (95% CI) | Units |
|---|---|---|---|---|---|---|---|
| | | | | SBI-0656022 | $EC_{50}$ | 1.6e-6 (1.3e-6 to 2.0e-6) | M |
| | | | | | Bottom | 13 (8.5 to 17) | Δ Net BRET |
| | | | | SBI-1639446 | $EC_{50}$ | 6.7e-7 (ND) | M |
| | | | | | Bottom | 98 (ND) | Δ Net BRET |
| | | | | SBI-1639468 | $EC_{50}$ | ND | M |
| | | | | | Bottom | ND | Δ Net BRET |
| | | | | SBI-0647348 | $EC_{50}$ | 3.7e-6 (2.2e-6 to 6.5e-6) | M |
| | | | | | Bottom | -25 (-56 to -5.0) | Δ Net BRET |
| | | | | SBI-0654497 | $EC_{50}$ | 6.3e-7 (3.7e-7 to 1.1e-6) | M |
| | | | | | Bottom | 21 (13 to 28) | Δ Net BRET |
| | | | | SBI-1638886 | $EC_{50}$ | ND | M |
| | | | | | Bottom | ND | Δ Net BRET |
| | | | | SBI-1639441 | $EC_{50}$ | 3.8e-6 (3.1e-6 to 4.5e-6) | M |
| | | | | | Bottom | 6.0 (1.3 to 11) | Δ Net BRET |
| **7** | **B** | Correlation plot of relationship between GRK2 recruitment and β-arrestin2 recruitment to NTSR1 | | | | | |
| **7** | **C** | SBI-analog structure images | | | | | |
| **7** | **D** | Effect of select SBI-analogs on GRK2 recruitment to NTSR1 | 3 | SBI-553 | $EC_{50}$ | 8.4e-6 (7.3e-6 to 9.5e-6) | M |
| | | | | | Top | 1.1e+2 (1.0e+2 to 1.1e+2) | Δ Net BRET |
| | | | | SBI-9441 | $EC_{50}$ | 2.3e-5 (1.7e-5 to 3.1e-5) | M |
| | | | | | Top | 54 (48 to 60) | Δ Net BRET |
| | | | | SBI-7347 | $EC_{50}$ | 1.5e-6 (1.4e-6 to 1.7e-6) | M |
| | | | | | Top | 87 (85 to 89) | Δ Net BRET |
| **7** | **E** | Effect of select SBI-analogs on β-arrestin2 recruitment to NTSR1 | 3 | SBI-553 | $EC_{50}$ | 1.5e-5 (1.3e-5 to 1.6e-5) | M |
| | | | | | Top | 1.1e+2 (1.1e+2 to 1.2e+2) | Δ Net BRET |
| | | | | SBI-9441 | $EC_{50}$ | ND | M |
| | | | | | Top | ND | Δ Net BRET |
| | | | | SBI-7347 | $EC_{50}$ | 2.0e-6 (1.9e-6 to 2.2e-6) | M |
| | | | | | Top | 1.1e+2 (1.1e+2 to 1.1e+2) | Δ Net BRET |
| | | Effect of select SBI-analogs on NT-induced Gq antagonism | 3 | SBI-553 | $EC_{50}$ | 1.1e-6 (7.5e-7 to 1.6e-6) | M |
| | | | | | Bottom | 4.3 (-4.2 to 12) | Δ Net BRET |
| | | | | SBI-9441 | $EC_{50}$ | 3.8e-6 (3.1e-6 to 4.5e-6) | M |
| | | | | | Bottom | 6.0 (1.3 to 11) | Δ Net BRET |
| | | | | SBI-7347 | $EC_{50}$ | 1.2e-6 (9.4e-7 to 1.7e-6) | M |
| | | | | | Bottom | -4.4 (-11 to 1.8) | Δ Net BRET |
| | | Effect of select SBI-analogs on NT-induced mini Gq recruitment to NTSR1 | 3 | SBI-553 | $EC_{50}$ | 1.9e-8 (1.3e-8 to 2.6e-8) | M |
| | | | | | Bottom | 0.010 (0.0063 to 0.014) | Δ Net BRET |
| | | | | SBI-9441 | $EC_{50}$ | 2.6e-7 (1.4e-7 to 4.9e-7) | M |
| | | | | | Bottom | 0.0051 (-0.0093 to 0.017) | Δ Net BRET |
| | | | | SBI-7347 | $EC_{50}$ | 4.7e-8 (3.2e-8 to 7.0e-8) | M |
| | | | | | Bottom | 2.8e-4 (-0.0055 to 0.0058) | Δ Net BRET |
| **7** | **H** | Illustration | | | | | |
| **7** | **I** | Multivariate NTSR1:GRK2 model-predicted vs. observed β-arrestin2 pEC50 | | | | | |
| **7** | **J** | Effect of SBI-analogs on NTSR1 internalization | 6 | SBI-553 | Half-life | 26 (22 to 31) | Minutes |
| | | | | | Bottom | -0.16 (-0.17 to -0.15) | Δ Net BRET |
| | | | | SBI-9441 | Half-life | ND | Minutes |
| | | | | | Bottom | ND | Δ Net BRET |

| Fig | Panel | Description | N | Condition | Parameter | Mean (95% CI) | Units |
|---|---|---|---|---|---|---|---|
| | | | | SBI-7347 | Half-life | 45 (36 to 58) | Minutes |
| | | | | | Bottom | -0.48 (-0.53 to -0.44) | Δ Net BRET |
| **7** | **K** | Effect of SBI-analog on NTSR1 localization by widefield fluorescent microscopy | | | | | |
| **7** | **L** | Effect of SBI-analogs on NTSR1 localization by confocal fluorescent microscopy | | | | | |
| **7** | **M** | Effect of SBI-analogs on NTSR1 degradation | | | | | |

CI, confidence interval; NT, neurotensin; SBI-553, SBI-0654553; EC50, half-maximal effective concentration; PTX, pertussis toxin; ND, not defined
